# DHX36 binds abasic sites and prevents cGAS-mediated immune detection

**DOI:** 10.64898/2026.12.07.771726

**Authors:** Pinakin Pandya, Yunqi Zhang, Elijah Newcomb, Yafang Deng, Frank P. Vendetti, Su-Hyeong Kim, Kylee R. Mone, Zachary L. Onyszchuk, Tuna Toptan, Kate M. MacDonald, Shane M. Harding, Joshua J. Deppas, Jan H. Beumer, Raquel Buj, Katherine M. Aird, Mingjian Du, Ava Hammons, Sudipta Pathak, Komali Vykuntam, Gregory A. Gibson, Michael J. Calderon, Claudette M. St Croix, Simon C. Watkins, Patricia L. Opresko, Logan R. Myler, Ming Zhou, Thomas P. Conrads, Yuan Chang, Patrick S. Moore, Zhijian James Chen, Bret D. Freudenthal, Christopher J. Bakkenist

**Affiliations:** Department of Radiation Oncology, University of Pittsburgh School of Medicine; Pittsburgh, Pennsylvania, PA, USA; School of Medicine, Tsinghua University; Beijing, China; Department of Biochemistry and Molecular Biology, University of Kansas Medical Center; Kansas City, KS, USA; Department of Molecular Biology, Center for Inflammation Research, University of Texas Southwestern Medical Center; Dallas, TX, USA; Department of Pharmacology and Chemical Biology, University of Pittsburgh School of Medicine; Pittsburgh, PA, USA; Department of Pathology, University of Pittsburgh School of Medicine; Pittsburgh, PA, USA; Department of Immunology, University of Toronto; Toronto, Ontario, CA; Department of Medical Biophysics, University of Toronto; Toronto, Ontario, CA; Department of Radiation Oncology, University of Toronto; Toronto, Ontario, CA; Princess Margaret Cancer Centre, University Health Network; Toronto, Ontario, CA; Department of Pharmaceutical Sciences, School of Pharmacy, University of Pittsburgh; Pittsburgh, PA, USA; Hillman Cancer Center, University of Pittsburgh School of Medicine; Pittsburgh, PA, USA; Molecular and Cellular Oncogenesis Program, The Wistar Institute; Philadelphia, PA, USA; Department of Cell Biology, Center for Biologic Imaging, University of Pittsburgh School of Medicine; Pittsburgh, PA, USA; Women’s Health Integrated Research Center, Women’s Service Line, Inova Health System; Annandale, VA, USA; HHMI, University of Texas Southwestern Medical Center; Dallas, TX, USA; Department of Cancer Biology, University of Kansas Medical Center; Kansas City, KS, USA

**Keywords:** DHX36, abasic sites, cGAS, STING, IFN-β

## Abstract

Cytosolic DNA activates cGAS-dependent innate immune responses, including interferon-β (IFN-β) production, essential for controlling infection and tumor growth. The noncanonical base 2′-deoxyuridine (dU) is prevalent in the cancer genome due to incorporation during antimetabolic chemotherapy and cytidine deaminase activity, yet its impact on immune activation remains unexplored. We show that dU-containing DNA fails to activate cGAS. Instead, dU is excised by SMUG1, generating abasic sites that are recognized by the DHX36 helicase, which unwinds the DNA and antagonizes cGAS activation. Disruption of DHX36 restores immune activation by dU-containing DNA. These findings identify DHX36 as a suppressor of DNA sensing and a potential target to enhance immunotherapy, particularly in the context of dU-inducing chemotherapeutics.

**Graphical Abstract:** 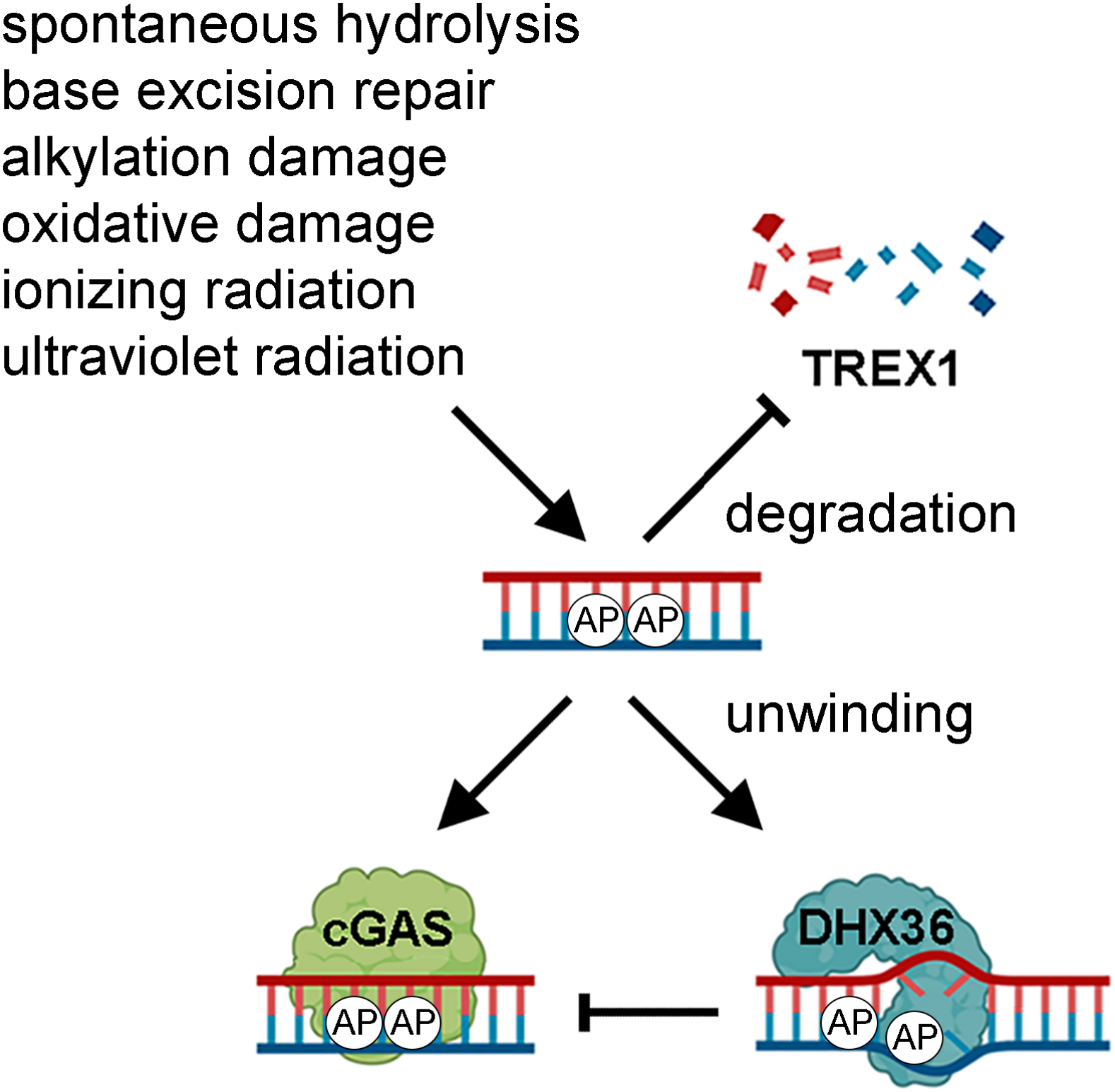

## INTRODUCTION

cGAS is an enzyme that detects cytosolic DNA and generates the second messenger 2’3’-cGAMP, which activates the immune adaptor STING to induce the production of type-I interferons (IFN-I) and inflammatory cytokines ^1–4^. The activation of cGAS requires a minimum of 20 base pairs (bp) of double-stranded DNA (dsDNA), with signaling strength increasing up to ∼4,000 bp ^5,6^. cGAS shows no sequence specificity, recognizing the double-stranded sugar phosphate backbone rather than specific bases ^7,8^.

In contrast to the four canonical DNA nucleotides, little is known about whether the presence of 2’-deoxyuridine (dU) and abasic (AP) sites impact the activation of immune nucleic acid sensors ^9–11^. Mis-incorporation of dU by DNA polymerases is prevalent, as most cancer patients receive antimetabolic chemotherapies that increase the dUTP/TTP ratio, and spontaneous cytosine deamination further elevate dU levels ^12^. Additionally, many cancers have upregulated cytidine deaminase activity, further driving widespread dU lesions, with cytidine deamination causing the most frequent mutational signature in human cancers ^9–11^. dU is typically recognized and excised from genomic DNA by the uracil-DNA glycosylases UNG1, UNG2, and SMUG1, generating an AP site at the dU position ^13–15^. AP sites are the most frequent lesions in the cell, predominantly caused by the excision of a chemically diverse spectrum of 30–50 distinct base lesions by a total of 11 DNA glycosylases and spontaneous hydrolysis ^16,17^.

Here, we show that AP sites in DNA prevent cGAS recognition and activation. DHX36, an essential DEAD/RHA helicase known to unfold G-quadruplexes (G4) in nucleic acids ^18–20^, binds DNA containing AP sites. DHX36 unwinds AP site containing DNA and antagonizes cGAS activation *in vitro*. DHX36 knockdown reconstitutes cGAS recognition of AP site containing DNA and results in innate immune activation.

## RESULTS

### Deoxyuridine reduces innate immune responses

To determine whether dU impacts IFN-β signaling, we synthesized (>99% purity) 200 bp DNA fragments containing sequences of fragile sites in cells expressing ATR kinase-inactive or cells treated with ATR kinase inhibitor (ATRi) ^21^, and previously shown to induce STING-dependent IFN-β expression in cells ^22^. 200 is a 200 bp, AT-rich (90% AT) sequence from human chromosome 9 and 200 non-AT is a 200 bp, low AT-containing (60% AT) sequence from mouse chromosome 4 (Fig. 1A; fig. S3A). For 200, additional modifications were made to generate 200dU20:20, in which 20 T to dU substitutions were made in both strands, and 200dU20, in which 20 T to dU substitutions were made in one strand only. For 200 non-AT, additional modifications were made to generate 200dU20 non-AT, in which 20 T to dU substitutions were made in one strand only. In cells, fragments containing dU in both strands versus one strand only may be processed differently by base excision repair (BER) enzymes. UNG1, UNG2, and SMUG1 would excise dU generating AP sites in all fragments. However, APE1 (AP endonuclease 1) would cleave these AP sites to generate single-strand nicks in fragments with AP sites in one strand only, but double-strand breaks (DSBs) in fragments with dU in both strands as nicks on opposite strands would be in close proximity (Fig. 1B).

**Figure 1.**
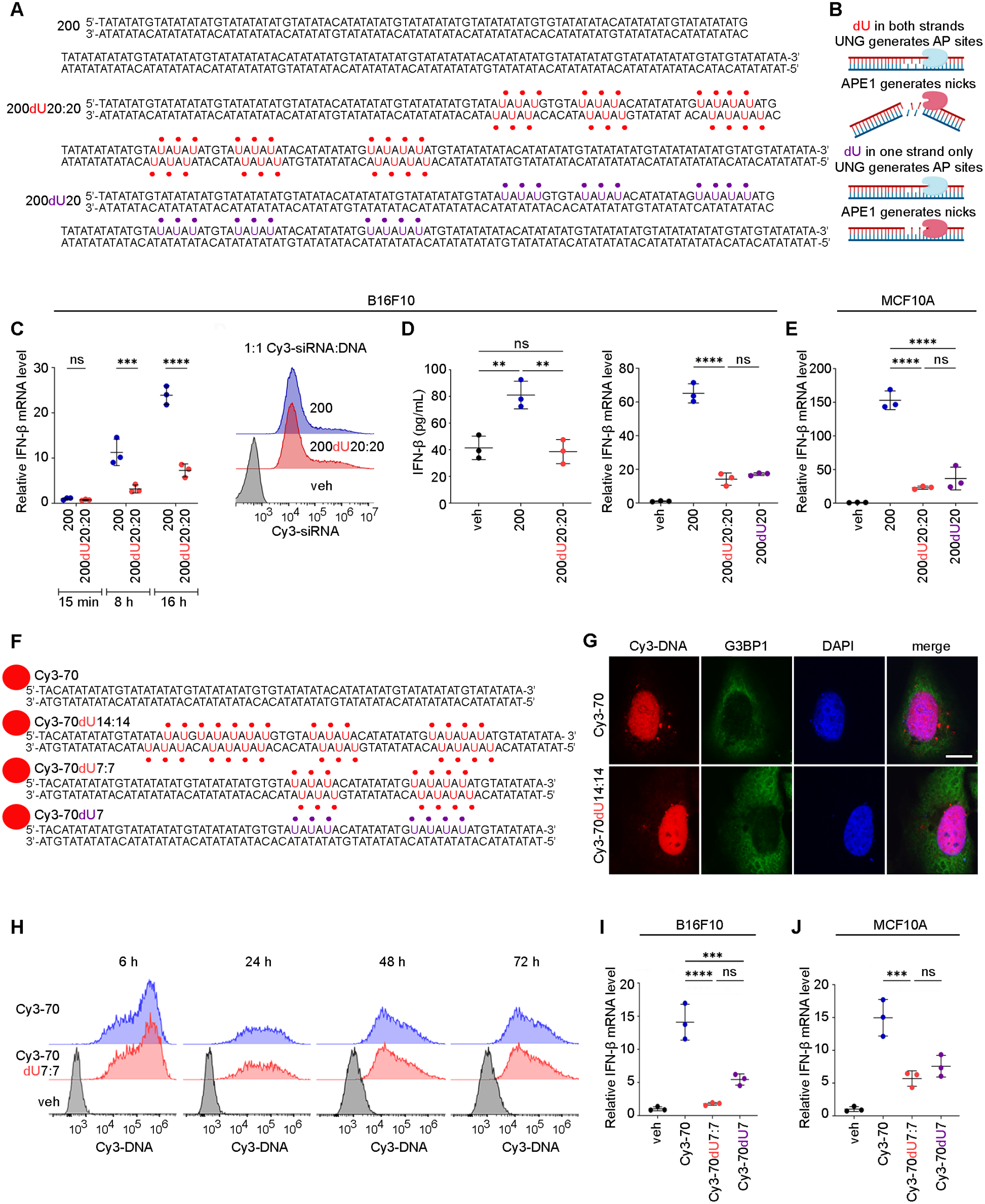
Deoxyuridine reduces innate immune responses. **(A**) Sequences of 200 bp DNA fragments; 200 (unmodified), 200dU20:20 (dU incorporated in both strands), and 200dU20 (dU incorporated in one strand only). **(B)** Cartoon depicting outcomes of sequential UNG and APE1 activity on DNA containing dU in both strands and one strand only. **(C)** B16F10 were transfected with DNA fragments (0.2 µg/mL) for the indicated times. IFN-β mRNA at 8 and 16 hours (h) was normalized to each condition’s 15 min timepoint (left). Representative histograms of Cy3 fluorescence are shown for B16F10 co-transfected with DNA fragments and Cy3-labeled siRNA for 16 h. **(D)** B16F10 was transfected with DNA fragments (1 µg/mL) for 40 h for secreted IFN-β or 16 h for IFN-β mRNA analysis. Secreted IFN-β in the media was measured by ELISA and IFN-β mRNA level was quantitated, and both were normalized to vehicle (veh, transfection reagent only). **(E)** MCF10A was transfected with DNA fragments (1 µg/mL) for 16 h. Quantitation of IFN-β mRNA level at 16 h was normalized to veh. **(F)** Sequences of 70 bp Cy3-labeled DNA fragments. **(G)** Representative immunofluorescence images showing Cy3 signal and G3BP1 in MCF10A transfected with Cy3-70 or Cy3-70dU14:14 for 16 h. **(H)** Representative histograms of Cy3 fluorescence are shown in MCF10A transfected with Cy3-labeled DNA fragments. **(I, J)** B16F10 **(I)** and MCF10A **(J)** were transfected with DNA fragments (1 µg/mL) for 16 h. Quantitation of IFN-β mRNA level was normalized to veh. Data are presented as mean ± SD. Statistical significance was determined by two-way ANOVA (C) one-way ANOVA (all other panels), both with Sidak’s multiple comparisons test. \*\**p* < 0.01, \*\*\**p* < 0.001, \*\*\*\**p* < 0.0001, ns, not significant. Data are biological triplicates. C, D, and J are representative of 2 experimental repeats.

dU-containing DNA fragments and thymidine-intact controls were co-transfected with Cy3-labeled siRNA into murine B16F10 and human MCF10A cells, and transfection efficiency and IFN-β signaling were quantitated. Despite similar transfection efficiencies, 200dU20:20, which contains dU in both strands, showed reduced induction of IFN-β and ISG mRNA, reduced surface expression of MHC-1, and reduced IFN-β secretion compared to the 200 thymidine-intact control in B16F10 cells (Fig. 1C, D left; fig. S1A, B). A 1 kbp PCR product (63% AT) from the Merkel cell polyomavirus T antigen gene ^23^ amplified using dUTP in place of TTP to insert dU in both strands, also showed reduced IFN-β and ISG56 mRNA induction and reduced interferon signaling compared to the thymidine-intact control when transfected into BJ-hTERT control cells (fig. S2). Transfection efficiencies of the dU-containing and thymidine-intact DNA were quantitated by PCR and found to be similar.

The relative induction of IFN-β and ISG mRNA, and surface expression of MHC-I or HLA-A/B/C, was also reduced for 200dU20 containing dU in one strand only, compared to the thymidine-intact control in B16F10 and MCF10A cells (Fig. 1D right, E; fig. S1C, D). Furthermore, dU in one strand only of the 200dU20 non-AT reduced induction of IFN-β and ISG mRNA and surface expression of MHC-I surface, compared to the thymidine-intact control, but these responses to 200 non-AT were consistently weaker than those to 200 in B16F10 and MCF10A cells (fig. S3B, C).

To directly visualize the localization and quantitate transfection efficiency of dU-containing and thymidine-intact DNA, we synthesized Cy3-labeled 70 bp DNA fragments with T to dU substitutions (Fig. 1F, fig S4A). Cy3-70 and Cy3-70dU14:14 localized to the nucleus and to puncta in the cytoplasm (Fig. 1G). These puncta did not colocalize with G3BP1, a marker of stress granules, and neither the distribution nor the morphology of the puncta was affected by the presence of dU ^24^. Despite similar transfection efficiencies, DNA containing dU in both strands or in one strand only showed reduced induction of IFN-β and ISG mRNA, reduced surface expression of MHC-I or HLA-A/B/C surface expression, compared to thymidine-intact control Cy3-70 in B16F10 and MCF10A cells (Fig. 1H-J; fig S4A-G, S5A, B).

As expected, thymidine-intact DNAinduced phosphorylation of STING serine-365 (mouse) or serine-366 (human), and cGAS- and STING-dependent induction of IFN-β and ISG mRNA, and surface expression of MHC-I or HLA-A/B/C, in B16F10 and MCF10A cells (fig. S1E S5C; S6, S7, S8A,B) ^22^. The presence of dU in both strands of 200dU20:20 and Cy3-70dU14:14 almost entirely eliminated phosphorylation of STING (fig. S1E, S5C). The reduction in IFN-β and ISG mRNA and surface expression of MHC-I caused by dU was entirely STING-dependent, as 200 and 200dU20:20 induced the same signaling in B16F10 and MCF10A STING knockout cells (fig. S6A-F, S7B). Similarly, the presence of dU in one strand only of 200dU20 and Cy3-70dU7 almost entirely eliminated phosphorylation of STING (fig. S1E, S5C). The reduction in IFN-β and ISG mRNA and surface expression of MHC-I caused by dU was entirely cGAS- and STING-dependent (fig S7C, D, S8A,B). The cGAS- and STING-independent IFN-β mRNA induction by 200 and 200dU20 was RIG-I-, MAVS-, and POLR3A-independent (fig. S8C-E). However, the IFN-β induced by 200, but not 200dU20 in MCF10A cGAS knockout cells was MAVS-dependent, consistent with RNA polymerase III-dependent transcription of the fragment (fig. S8F) ^25,26^. RNA polymerase III cannot transcribe across dU, and the impact of dU on MAVS-dependent IFN-β signaling in cGAS knockout cells will be a subject of future investigation ^27^.

Next, we synthesized biotin-labeled and unlabeled 120 bp DNA fragments with dU substitutions ranging from 20 dU in both strands to just 1 dU in one strand only (Fig. 2A). Biotin-labeled and unlabeled dU-containing DNA fragments and thymidine-intact controls were transfected with or without Cy3-labeled siRNA into MCF10A cells, and the transfection efficiency was quantitated directly using streptavidin-Alexa Fluor 594 or indirectly using the Cy3 label (Fig. 2B; fig. S9B, C). DNA fragment (120dU3(1)) has a 97 bp thymidine-intact sequence that would be expected to cause IFN-β mRNA induction if it were cleaved in cells. However, despite similar transfection efficiencies, 120dU3(1) showed significantly reduced phosphorylation of STING and IFN-β mRNA induction, compared to the thymidine-intact control 120 (Fig. 2B; fig. S9A,B), and the reduction in IFN-β and ISG mRNA, and surface expression of MHC-I, caused by dU was entirely STING-dependent (Fig. 2C). The density of dU in the 120 bp fragment did not affect the response: 120dU3(1) and 120dU3(2), with 3 evenly spaced dU, showed similarly reduced IFN-β mRNA induction (Fig. 2D). Together, these data point to a novel mechanism that prevents cGAS and STING activation by DNA fragments containing as few as 3 dU in one strand only of a 120 bp DNA fragment.

**Figure 2.**
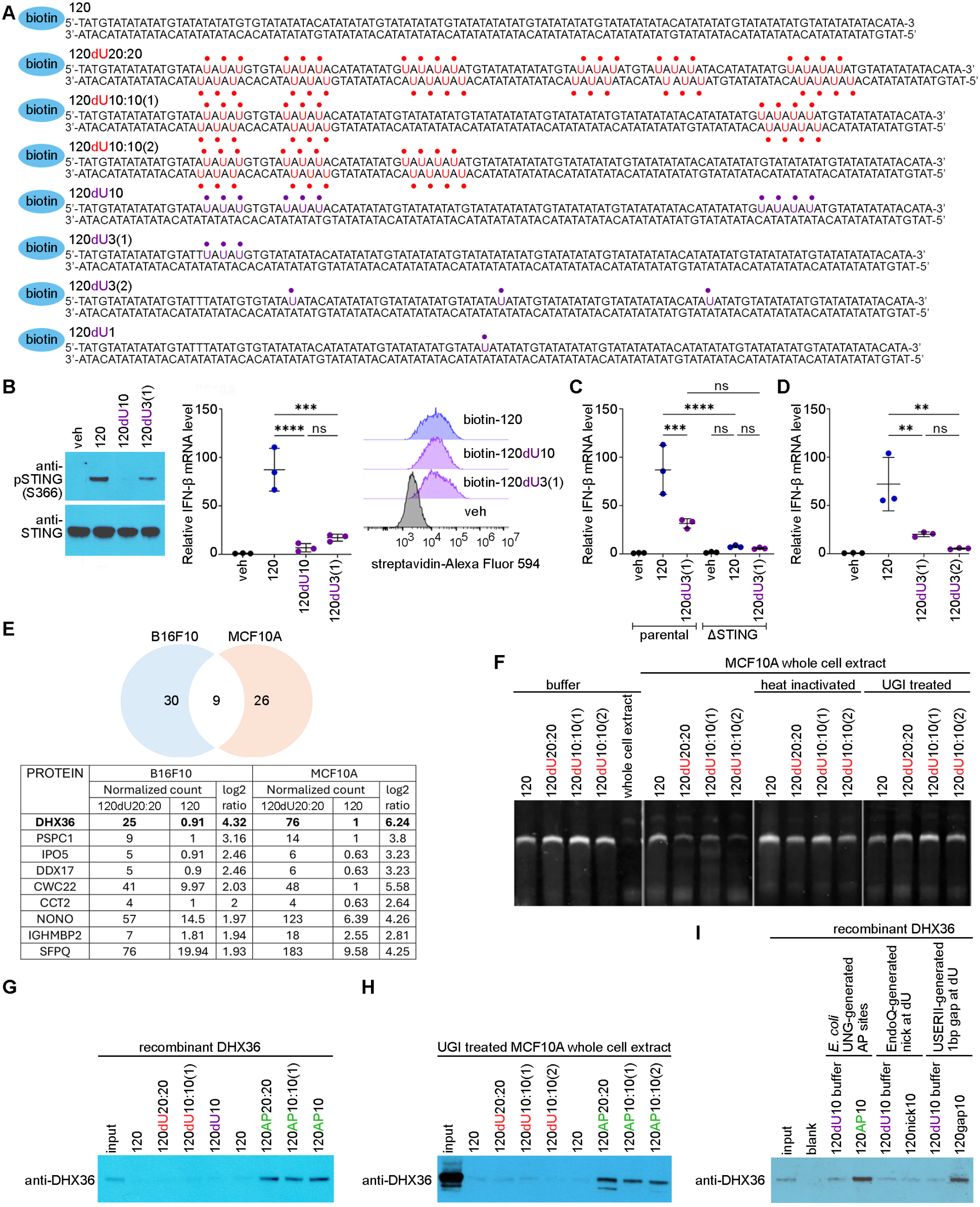
DHX36 binds DNA fragments containing AP sites *in vitro*. **(A)** Sequences of 120 bp biotin-labeled DNA fragments. **(B)** MCF10A were transfected with DNA fragments (1 µg/mL) for 6 hours (h) for immunoblotting or 16 h for IFN-β mRNA analysis. IFN-β mRNA level was quantitated and normalized to vehicle (veh, transfection reagent only). Representative histograms show streptavidin-Alexa Fluor 594 fluorescence in MCF10A transfected with biotin-labeled DNA fragments for 16 h. **(C)** MCF10A (parental) and MCF10A STING knockout (ΔSTING) were transfected with DNA fragments (1 µg/mL) for 16 h. IFN-β mRNA level was quantitated and normalized to parental veh. **(D)** MCF10A were transfected with DNA fragments (1 µg/mL) for 16 h. IFN-β mRNA level was quantitated and normalized to veh. **(E)** The number of proteins significantly enriched in the biotin-120dU20:20 DNA fragment versus biotin-120 DNA fragment affinity purifications from whole cell extracts of either B16F10 or MCF10A is shown. The table shows normalized counts and log2 ratios for proteins significantly enriched. **(F)** DNA fragments were incubated with buffer, MCF10A whole cell extract, heat-inactivated MCF10A whole cell extract (10 min at 95 °C), or uracil-DNA glycosylase inhibitor (UGI)-treated MCF10A whole cell extract at 4 °C for 1 h. DNA was denatured in urea buffer at 95 °C, resolved by UREA-PAGE, and stained with ethidium bromide. **(G)** Biotin-labeled DNA fragments were treated with or without *E. coli* UNG to generate abasic (AP) sites and incubated with 10 ng recombinant DHX36, and DNA-protein complexes were affinity purified. **(H)** Biotin-labeled DNA fragments were incubated with UGI-treated MCF10A whole cell extract, and DNA-protein complexes were affinity purified. **(I)** Biotin-labeled DNA fragment was treated with *E. coli* UNG, EndoQ, or USER II to generate AP sites, nicks, and 1 bp gaps at dU sites, respectively. DNA fragments were incubated with 10 ng recombinant DHX36, and DNA-protein complexes were affinity purified. For G and I, DHX36 from *E. coli* was used. For G, H, and I, DNA-protein complexes were affinity purified using streptavidin beads and immunoblotted, and input loaded was 2% and affinity purification loaded was 25% of recombinant protein or whole cell lysate. Data are presented as mean ± SD. Statistical significance for the indicated comparisons was determined by one-way ANOVA with Sidak’s multiple comparisons test. \*\**p* < 0.01, \*\*\**p* < 0.001, \*\*\*\**p* < 0.0001, ns, not significant. Data are biological triplicates. B is representative of 2 experimental repeats.

### DHX36 binds DNA fragments containing AP sites *in vitro*

To identify proteins that bind DNA fragments containing dU, we affinity purified and identified proteins that bound biotin-120 and biotin-120dU20:20 from B16F10 and MCF10A whole cell extracts ^28,29^. The mass spectrometry proteomics data have been deposited to the ProteomeXchange Consortium via the PRIDE partner repository ^30^, Project accession PXD070654.

The number of peptides from 9 proteins affinity purified by biotin-120dU20:20 with dU in both strands was significantly higher than that purified by thymidine-intact biotin-120 from both B16F10 and MCF10A extracts (Fig. 2E). Among these proteins, DHX36 was the most significantly enriched in both B16F10 and MCF10A extracts. DHX36 is an essential RNA and DNA helicase that provides the principal G4-resolving activity in mammalian cells ^19,31–34^.

We validated DHX36 binding to dU-containing DNA fragments in MCF10A extract (fig. S10A). However, we were unable to validate DHX36 binding to dU-containing DNA fragments using recombinant DHX36 protein purified to homogeneity. To investigate the discrepancy, dU-containing DNA fragments were incubated in buffer, MCF10A extract, heat-inactivated MCF10A extract, or uracil-DNA glycosylase inhibitor (UGI)-treated MCF10A extract. DNA fragments were then resolved by denaturing polyacrylamide gel electrophoresis (PAGE) in the presence of urea. Under these conditions, urea causes DNA cleavage at AP sites by promoting β-elimination. dU-containing DNA fragments incubated in MCF10A extract, but not in heat-inactivated or UGI-treated MCF10A extract, were cleaved by urea (Fig. 2F, fig. S10B). This suggested that endogenous UNG had excised dU from dU-containing DNA fragments in the whole cell extract during the affinity purification. This was unexpected, as the buffer contained 1% Tween-20, 0.5% NP-40, 1 mM EDTA, and the purification was performed at 4°C. We hypothesized that DHX36 had instead been affinity purified by AP-site-containing DNA fragments.

We incubated biotin-120 fragments containing dU with *E. coli* UNG to excise the dU and generate AP sites. Recombinant DHX36 was affinity purified by biotin-120AP10:10(1) and biotin-120AP20:20, containing AP sites in both strands, and biotin-120AP10, containing AP sites in one strand only, but not by thymidine-intact fragments, and not by dU-containing fragments (Fig. 2G). Similarly, DHX36 was affinity purified from MCF10A whole cell extract treated with UGI by biotin-120AP10:10(1) and biotin-120AP10:10(2), containing AP sites in both strands, but not by thymidine-intact fragments, and not fragments containing dU (Fig. 2H).

Endonuclease Q (EndoQ) catalyzes cleavage of a phosphodiester bond 5’ to a dU, generating a nick with a 3’-OH and a 5’-phosphate (120nick10). USER II enzyme generates a single nucleotide gap with a 3’-OH and a 5’-phosphate at the location of a dU residue (120gap10). We incubated biotin-120dU10, containing dU in one strand only, with either *E. coli* UNG, EndoQ, or USER II. Recombinant DHX36 was affinity purified by biotin-120AP10 and biotin-120gap10, containing 1 bp gaps generated using USER II, but not by biotin-120nick10, and not by biotin-120dU10 (Fig. 2I).

Studies of DHX36 helicase activity suggest that 20 bp may be the practical limit for DHX36-mediated duplex unwinding ^35–37^. The role of ATP hydrolysis in G4 unfolding remains unresolved at the molecular level. Some reports show passive, ATP-independent partial unfolding followed by active, ATP-driven unwinding, while others show highly repetitive, one-nucleotide-at-a-time unfolding that occurs in the absence of ATP hydrolysis ^36,38–41^.

We attempted to separate passive binding/unwinding from active, ATP-driven unwinding on DNA fragments containing AP sites. We purified wild-type and ATPase-dead (E335A) DHX36 from human Expi293F cells (Fig. 3A)^42^. E335A DHX36 had no ATPase activity, as expected (Figure S11B). DHX36 ATPase activity was increased by DNA containing AP sites compared to DNA containing dU, consistent with selective recognition of AP sites by DHX36 (Fig. 3D).

**Figure 3.**
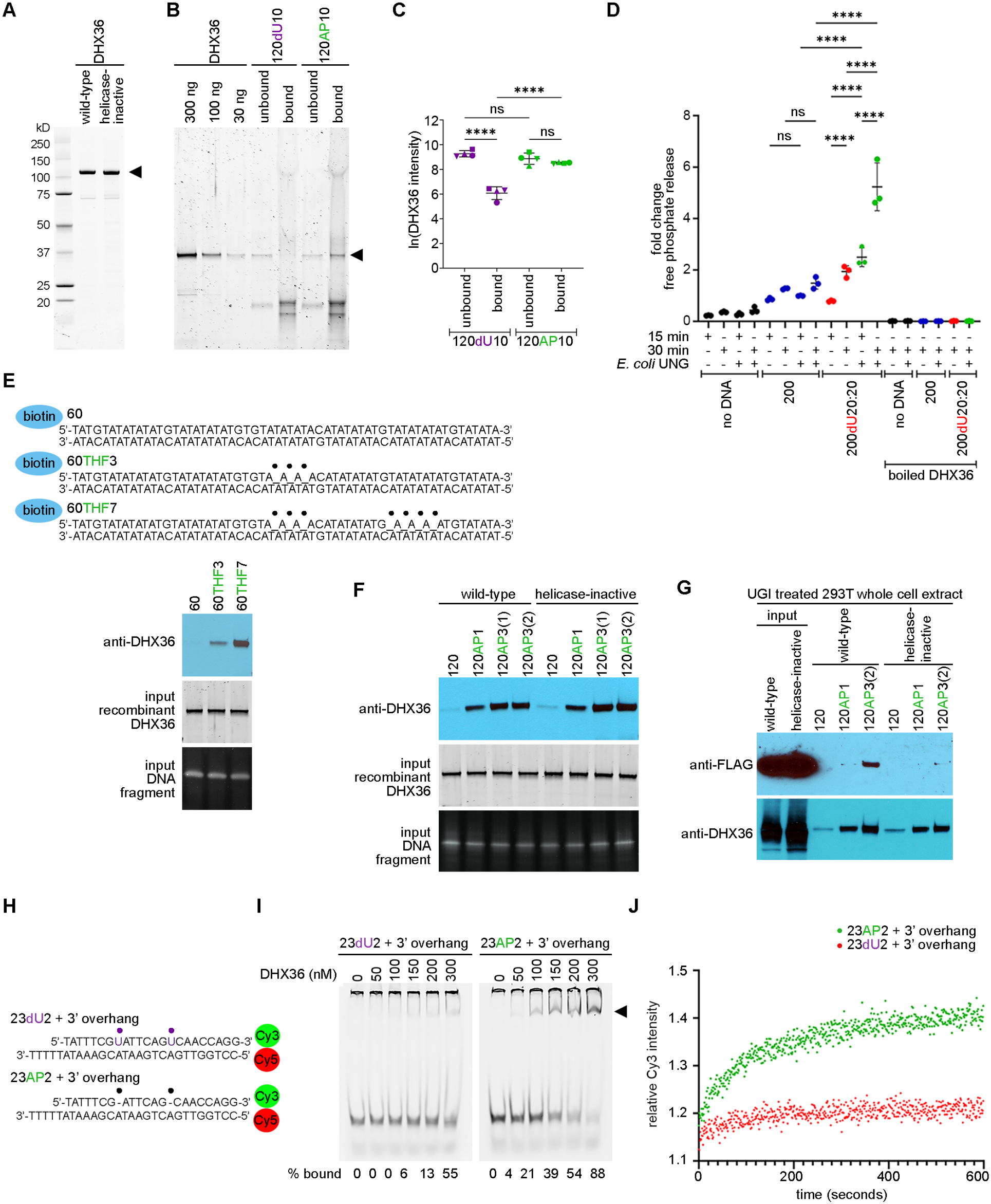
DHX36 binds and unwinds DNA fragments containing AP sites *in vitro*. **(A)** Recombinant wild-type DHX36 and helicase-inactive DHX36 (300 ng each) were resolved through 4-12% SDS-PAGE and visualized using SYPRO Ruby (arrow). **(B)** Biotin-labeled 120dU10 or 120AP10 were incubated with wild-type DHX36 at a 5:1 DNA-to-protein molar ratio. DNA-protein complexes were affinity purified using streptavidin beads, unbound and bound fractions were resolved through 3-8% SDS-PAGE and visualized using SYPRO Ruby. **(C)** Quantitation of DHX36 intensity in the unbound and bound fractions of four experimental repeats using ImageJ. **(D)** DNA fragments were incubated with DHX36 (300 nM) for the indicated times at 37 °C. Free phosphate release was quantitated and normalized to the mean of the 200 DNA fragment at 15 min condition. **(E)** Sequences of biotin-labeled 60 bp DNA fragments containing tetrahydrofuran (THF). Biotin-labeled DNA fragments were incubated with DHX36 (10 ng), and DNA-protein complexes were affinity purified. (**F)** Biotin-labeled DNA fragments were incubated with wild-type or helicase-inactive DHX36 (10 ng each), and DNA-protein complexes were affinity purified. For E and F, input DHX36 protein and DNA fragment were visualized using SYPRO Ruby and SYBR Gold, respectively. **(G)** 293T cells were transfected with plasmids encoding FLAG-tagged wild-type or helicase-inactive DHX36. After 48 hours, whole cell extracts were incubated with biotin-labeled DNA fragments, and DNA-protein complexes were affinity purified. **(H**) Sequences of Cy-labeled 23dU2 and 23AP2 DNA fragments with 5 bp 3’overhang. **(I)** DNA fragments (10 nM) were incubated with DHX36 at room temperature for 30 min. Bound DNA-protein complexes (arrow) and unbound DNA were resolved through 10% native gel and Cy5 was visualized. Band intensities were quantitated using ImageJ. **(J)** DHX36 DNA unwinding activity was assessed by measuring the increase of Cy3 fluorescence resulting from loss of FRET. Expi293F-purified DHX36 was used for A-C, E, F; *E. coli*-purified DHX36 for D, I, J. For C and D, data are presented as mean ± SD. Statistical significance was determined by one-way ANOVA with Sidak’s multiple comparisons test. \*\*\*\**p* < 0.0001, ns, not significant. Data are biological triplicates. D is representative of 2 experimental repeats; I and J are representative of 3 experimental repeats.

To determine the selectivity of wild-type DHX36 for AP sites, we affinity purified DHX36 using biotin-120dU10 and biotin-120AP10, resolved equivalent amounts of bound and unbound fractions, and visualized protein using SYPRO Ruby (Fig. 3B, C). Across four experimental repeats, 42% (±12%) of DHX36 bound biotin-120AP10, while 4% (±2%) of DHX36 bound biotin-120dU10. Tetrahydrofuran (THF) is used as a stable AP site mimic in synthetic DNA. We synthesized 60 bp biotin-labeled DNA fragments in which either 3 or 7 T to THF substitutions were made in one strand only (Fig. 3E). DHX36 was affinity purified by biotin-60THF3 and biotin-60THF7, but not the biotin-labeled thymidine-intact fragment (Fig. 3E).

Purified wild-type and helicase-inactive DHX36 were affinity purified by biotin-120AP1, biotin-120AP3(1), and biotin-120AP3(2), but not by the thymidine-intact fragment (Fig. 3F). However, when we affinity-purified FLAG-tagged DHX36 from 293T whole cell extracts using the same biotinylated DNA, wild-type DHX36, but not the helicase-dead mutant, was recovered with 120AP3(2). In contrast endogenous DHX36 was recovered with biotin-120AP1 and biotin-120AP3(2) from whole cell extracts expressing either FLAG-wild-type or FLAG-helicase-inactive DHX36. Thus, while purified wild-type and helicase-dead DHX36 bind this 120AP3(2) with similar affinities, wild-type DHX36 shows increased binding in whole cell extract. We hypothesize this reflects an additional protein binding to wild-type DHX36, or to the wild-type DHX36–DNA complex. Taken together, these studies reveal that DHX36 binds DNA fragments containing just one AP site, but not thymidine-intact DNA fragments.

To determine whether DHX36 unwinds DNA containing AP sites, we synthesized 23 bp Cy3/Cy5-conjugated DNA fragments in which 2 T to dU substitutions were made in one strand only and included a 5 bp 3’ overhang (Fig. 3H) ^35^. We incubated the Cy3/Cy5-conjugated 23dU2 fragment with *E. coli* UNG to excise the dU and generate Cy3/Cy5-conjugated 23AP2. Recombinant DHX36 had greater affinity for 23AP2 than for 23dU2 in an electrophoretic mobility shift assay (EMSA), revealing a remarkable selectivity of DHX36 for AP sites in a 23 bp DNA fragment compared to a dU-containing DNA fragment (Fig. 3I). Consistent with the observed selectivity of this binding, AlphaFold3-derived models predict that DHX36 binds DNA specifically at the AP sites, causing local helix destabilization, and suggest a possible structural basis for lesion recognition, which will require experimental validation (fig. S12).

Next, we asked if the selective binding of AP sites in DNA by DHX36 is associated with ATP-dependent helicase activity. The juxtaposed Cy3 and Cy5 labels on opposite strands in 23dU2 allow the kinetics of DNA unwinding to be quantitated by measuring the change in Förster Resonance Energy Transfer (FRET). DHX36 unwound 23AP2+3’overhang, but not 23dU2+3’overhang, identifying DHX36 as an AP site-directed DNA helicase (Fig. 3J; fig. S11C). 23AP2+3’overhang was not unwound by E335A DHX36, showing that ATPase-dependent helicase activity is required to unwind this substrate. Together, these data show that DHX36 recognizes AP sites in DNA with high selectivity and opens the helix within 15 bp of the lesion *in vitro*.

### DHX36 colocalizes with DNA fragments containing AP sites in cells

To determine whether DHX36 binds AP sites in DNA in cells, we transfected MCF10A cells with Cy3-labeled 70dU14:14, 70AP14:14, and 70, and performed immunocytochemistry on fixed cells using either anti-DHX36 with a Cy5-conjugated secondary antibody, or Cy5-conjugated anti-IFI16. We were unable to identify colocalization of DHX36 with Cy3-labeled DNA by conventional immunofluorescence, due to the high expression of DHX36 in the nucleus and cytoplasm, and because detergent extraction of cells also extracted the Cy3-labeled DNA fragment (fig. S13E). FRET revealed that Cy3-labeled thymidine-intact 70, but not 70dU14:14, associated with IFI16 (Fig. 4A; fig. S13A). FRET also revealed that Cy3-labeled 70dU14:14, with dU sites in both strands, and 70AP14:14, with AP sites in both strands, but not thymidine-intact 70, associated with DHX36 (Fig. 4B, C; fig. S13B-D). The FRET efficiency was greater with 70AP14:14 than with 70dU14:14, consistent with the premise that dU is excised from fragments by uracil glycosylase activity in cells and that DHX36 binds fragments containing AP sites.

**Figure 4.**
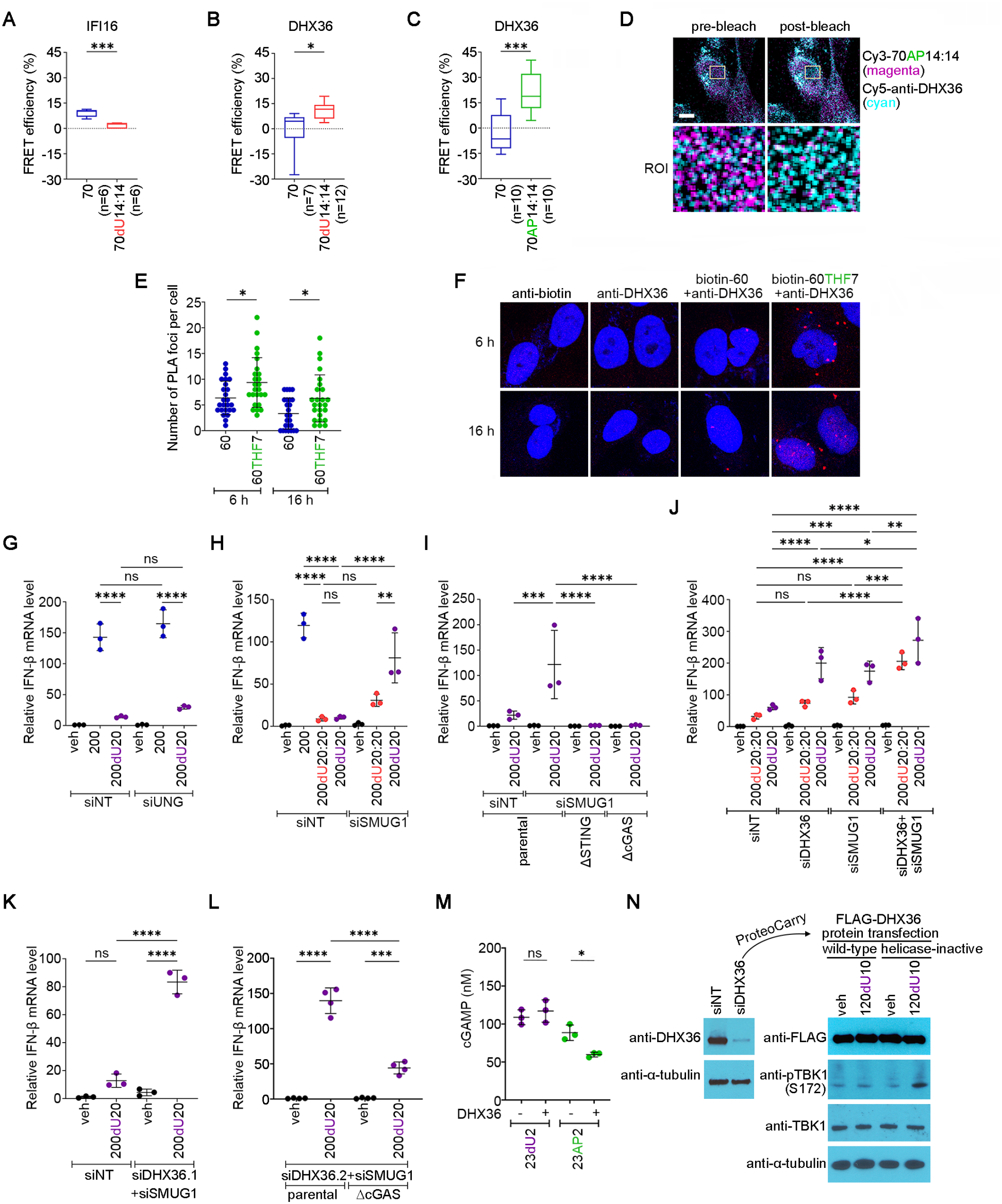
DHX36 limits IFN-β induction at synthetic DNA containing AP sites in cells. **(A-C)** FRET analysis of Cy-labeled DNA fragments with Cy-conjugated antibodies detecting endogenous IFI16 or DHX36 in MCF10A. FRET efficiency is shown as box-and-whisker plots (median, 25th–75th percentiles; whiskers, min–max). **(D)** Representative pre- and post-bleach images of the selected ROI from the experiment in **(C). (E)** Quantitation of proximity ligation assay (PLA) foci in MCF10A between anti-biotin (biotin-60 or biotin-60THF7 DNA fragments) and anti-DHX36 antibodies for 6 or 16 hours (h). Data points represent individual images. **(F)** Representative PLA images (60× magnification) are shown. **(G-L)** UNG and/or SMUG1 and/or DHX36 were disrupted using siRNAs in the indicated MCF10A lines before transfection with DNA fragments (1 µg/mL). IFN-β mRNA was quantitated at 16 h. IFN-β mRNA levels were normalized to siNT or parental vehicle (veh, transfection reagent only). **(M)** 60 nM of DNA fragments 23dU2 and 23AP2, with or without 100 nM DHX36 (purified from *E. coli*), were incubated with 5 mM ATP, 300 µM GTP, and 30 nM recombinant human cGAS protein. The resulting cGAMP was quantitated using THP1-Lucia ISG reporter cells. **(N)** DHX36 was disrupted using siRNA in MCF10A for 48 h, followed by transfection with wild-type or helicase-inactive DHX36 protein (50 µg/mL each) using ProteoCarry reagent. After 1 h, cells were transfected with DNA fragments (1 µg/mL) for 6 h and whole cell lysates were immunoblotted. Recombinant DHX36 purified from Expi293F cell was used. Data are presented as mean ± SD. Statistical significance was determined by two-tailed, unpaired Welch’s t test (A-C, E), by one-way ANOVA with Sidak’s multiple comparisons test (G-L), and one-way ANOVA with uncorrected Fisher’s LSD test (M). \**p* < 0.05, \*\**p* < 0.01, \*\*\**p* < 0.001, \*\*\*\**p* < 0.0001, ns = not significant. Data are biological triplicates, except for L, which is a biological quadruplicate. E, G, K and M are representative of 2 experimental repeats.

We also transfected MCF10A cells with biotin-labeled 60 and 60THF7 and performed the proximity ligation assay (PLA) on fixed cells using anti-biotin and anti-DHX36 antibodies. The number of PLA foci generated by biotin-60THF7 and DHX36 was significantly higher than by biotin-60 and DHX36 (Fig. 4E, F).

### SMUG1 and DHX36 limit innate immune signaling by dU-containing DNA fragments

dU is recognized and excised from genomic DNA by the uracil-DNA glycosylases UNG1, UNG2, and SMUG1, generating an AP site at the dU position. UNG2, the nuclear isoform of UNG, is a replisome component whose PIP-box docks it onto PCNA to recruit it to uracil in single-stranded DNA at the replication fork, where it removes uracil from the nascent strand behind the moving fork ^13–15^. SMUG1, by contrast, is not a component of the replisome and is evenly distributed throughout the nucleoplasm rather than concentrated at replication foci. While dU is rapidly removed at the replisome by UNG, once outside the replisome, dU is removed with slower kinetics by SMUG1 ^43–45^.

To determine whether UNG and/or SMUG1 limit innate immune responses to dU-containing DNA fragments, we used siRNAs to disrupt each glycosylase in MCF10A cells before transfection with DNA fragments. UNG1, the mitochondrial isoform of UNG, substitutes a mitochondrial localization sequence for the UNG2 PIP-box/NLS at its N-terminus. We targeted both UNG1 and UNG2 because, while these isoforms have been considered mitochondrial and nuclear enzymes, respectively, recent work identified a distinct UNG1 isoform variant that is targeted to the nucleus and repairs genomic dU ^13^.

IFN-β mRNA induction was significantly increased by 200dU20 containing dU in one strand only, and 120dU10:10 containing dU in both strands, when SMUG1, but not UNG, was disrupted before transfection (Fig. 4G, H; fig. S14A-F). IFN-β mRNA induction by 200dU20 in cells in which SMUG1 had been knocked down was cGAS- and STING-dependent, suggesting that the presence of dU does not impact DNA sensing by cGAS directly, but rather that a subsequent repair intermediate containing AP sites is unable to activate cGAS (Fig. 4I; fig. S14G).

IFN-β mRNA induction was significantly increased by 200dU20 containing dU in one strand only, when DHX36 was disrupted before transfection (Fig. 4J) ^46^. Importantly, DHX36 disruption in MCF10A cells did not cause cell death, cell cycle arrest, or induce G3BP1-positive stress granules at the timepoints where IFN-β was quantitated, unlike in some cancer cells (fig. S15A-E) ^34^. Furthermore, IFN-β mRNA induction was significantly increased by 200dU20 containing dU in one strand only, or 200dU20:20, containing dU sites in both strands, when SMUG1 and DHX36 were disrupted before transfection, and the IFN-β mRNA induction was cGAS-dependent (Fig. 4J-L; fig. S16E). This suggests that SMUG1 and DHX36 function together to limit sensing of DNA containing dU and AP sites by cGAS.

To formally determine whether dU and/or AP sites disrupt cGAS recognition of the double-stranded sugar-phosphate backbone, we used an *in vitro* cGAS activity assay ^47,48^. 23dU2+3’overhang and 23AP2+3’overhang activated cGAS, revealing that the presence of 2 dU or AP sites in one strand of a 23 bp DNA fragment does not impact the activation of cGAS (Fig. 4M; fig. S17). However, the addition of 100 nM recombinant DHX36 antagonized cGAS activation by 23AP2+3’overhang, but not by 23dU2+3’overhang. This was not the result of ATP depletion by DHX36, as 60THF7, which binds DHX36 and has a 28 bp thymidine-intact sequence at one end that is sufficient to activate cGAS, generated a similar amount of cGAMP as 60, which binds significantly less DHX36 (fig. S17). DHX36 antagonizes cGAS activation by a 23-bp duplex with two AP sites, but not by a 60-bp duplex containing 7 AP sites in 32 bp adjacent to a 28 bp thymidine-intact duplex that is sufficient to activate cGAS. Together, these data advance a model in which neither dU nor AP sites inhibit cGAS activation directly, but DHX36 binds AP sites and antagonizes cGAS activation.

To directly test whether DHX36’s effect on cGAS and STING signaling requires its helicase activity, we pursued siRNA knockdown of endogenous DHX36 with siRNA-resistant wild-type or helicase-dead complementation. Unfortunately, IFN-β mRNA responses to the complementing expression plasmids exceeded responses to the 200 bp DNA fragments used throughout this study to model endogenous cytosolic DNA damage (fig. S16F, G), and we could not introduce deoxyuridine into the plasmids without disrupting protein expression.

We therefore disrupted endogenous DHX36 using siRNA and complemented with recombinant wild-type or helicase-inactive DHX36 (Fig. 3A). ProteoCarry is a peptide-based transfection reagent that delivers functional protein to the cytoplasm without the endosomal/lysosomal trapping seen with earlier reagents. We disrupted endogenous DHX36 using siRNA for 48 h and then transfected 50 µg of wild-type or helicase-inactive DHX36 into MCF10A cells with or without 120dU10. At 6 h after transfection, we detected phospho-TBK1 in whole cell extracts generated from cells transfected with helicase-inactive DHX36 and 120dU10, but not from cells transfected with wild-type DHX36 and 120dU10 (Fig. 4N).

### DHX36 limits IFN-β mRNA induction when AP sites are induced in genomic DNA in cells

To generate self-DNA containing dU and AP sites in cells, we treated UNG knockout cells with ATRi. Degradation of ribonucleotide reductase which increases the ratio of dUTP:TTP, induction of replication origin firing, and inhibition of cell cycle checkpoints are effects of ATRi, and these cause incorporation of dU by replicative polymerases ^49–55^. This dU is not excised at the replication fork in UNG knockout cells ^43^. We therefore hypothesized that ATRi treatment in the absence of UNG would greatly increase dU across the genome and generate self-DNA containing dU and AP sites in cells (Fig. 5A).

**Figure 5.**
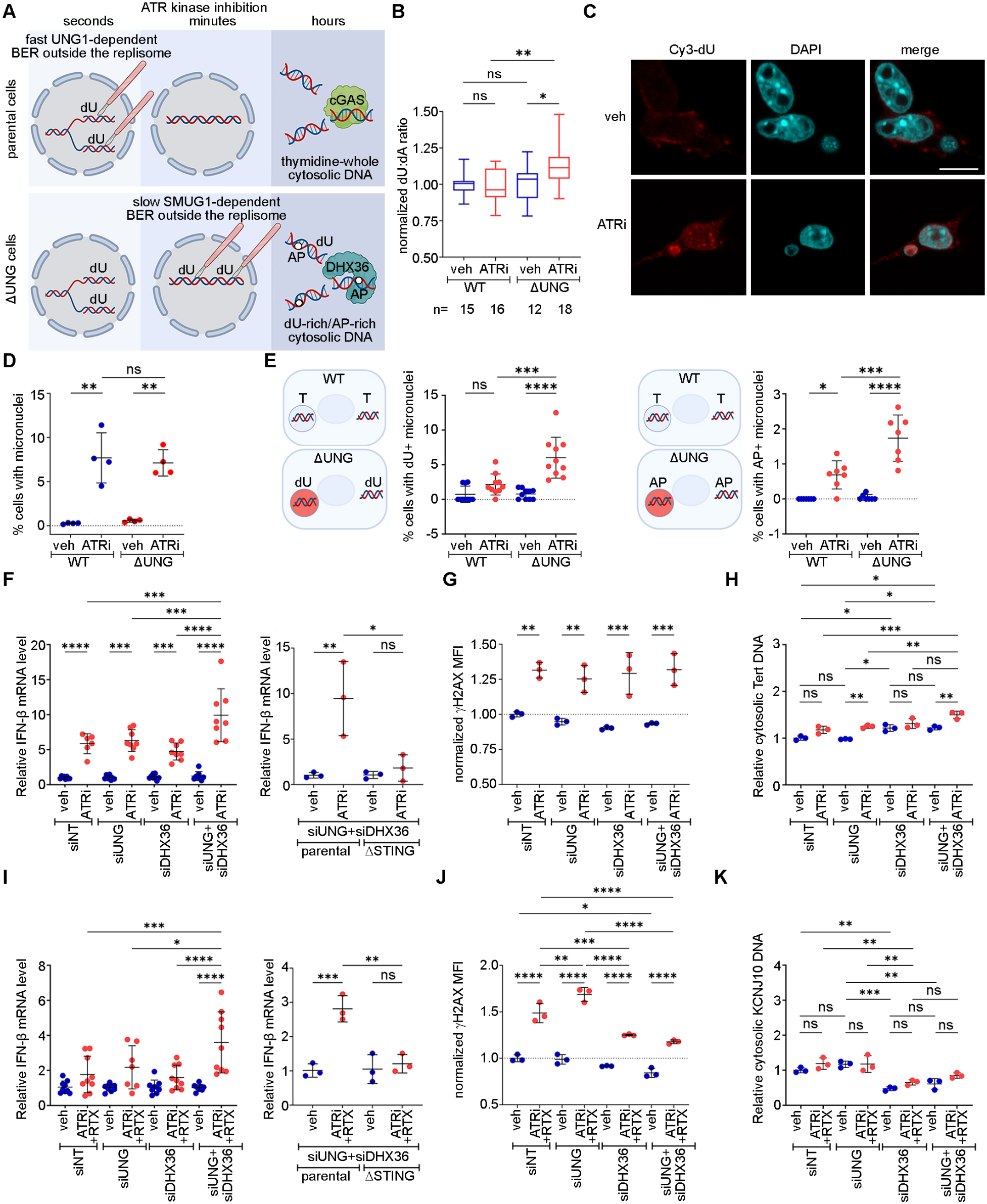
DHX36 limits IFN-β mRNA induction at self-DNA containing AP sites. **(A)** Cartoon depicting rapid excision of dU at the replication fork by UNG generates thymidine-intact DNA in parental cells, while slow excision of dU by SMUG1 outside the replisome generates dU- and abasic (AP) site - rich self-DNA in UNG knockout (ΔUNG) cells treated with ATR kinase inhibitor. **(B)** Box plots show the normalized ratio of dU:dA in cellular DNA purified from wild-type (WT) and B16F10 ΔUNG cells treated with 5 µM ATR inhibitor AZD6738 (ATRi) for 48 hours (h). dU:dA ratio was normalized to WT vehicle (veh, DMSO-treated) and are shown as box plots (median, 25th-75th percentiles) and whisker plots (min-max). **(C-E)** WT and B16F10 ΔUNG were treated with DMSO or 5 μM ATRi for 24 h. **(C)** A representative image showing Cy3 positive dU+ micronuclei are shown. **(D)** Percentage of cells with micronuclei is shown. **(E)** *In vitro* base excision repair (BER) was performed with *E. coli* UNG to label endogenous dU lesions (left), or without *E. coli* UNG to label endogenous AP sites (right) in micronuclei with Cy3-dUTP (TTP analog). Percentage of cells with Cy3 positive dU + (left) or AP + (right) micronuclei are shown. **(F-H**) UNG and/or DHX36 were disrupted using siRNAs in B16F10 for 48 h, followed by treatment with 5 μM ATRi for an additional 48 h. IFN-β mRNA level (F, left), γH2AX mean fluorescence intensity (MFI) (G), and cytosolic Tert DNA level (H) were quantitated. For F (right), the same treatment was performed in B16F10 (parental) and B16F10 ΔSTING with both UNG and DHX36 disrupted, and IFN-β mRNA level was quantitated. **(I-K)** UNG and/or DHX36 were disrupted using siRNAs in MCF10A for 48 h, followed by treatment with 1 µM ATRi and 10 nM raltitrexed (RTX) for an additional 48 h. IFN-β mRNA level (I, left), γH2AX MFI (J), and cytosolic KCNJ10 DNA level (K) were quantitated. For I (right), the same treatment was performed in MCF10A (parental) and MCF10A ΔSTING with both UNG and DHX36 disrupted, and IFN-β mRNA level was quantitated. IFN-β mRNA levels were normalized to the veh control for each siRNA (F and I, left) or parental veh, whereas γH2AX MFI and cytosolic DNA levels were normalized to siNT veh. Data are presented as mean ± SD. Statistical significance was determined by one-way ANOVA with Sidak’s multiple comparisons test. \**p* < 0.05, \*\**p* < 0.01, \*\*\**p* < 0.001, \*\*\*\**p* < 0.0001, ns, not significant. D is representative of 2 experimental repeats, E shows data combined from 2 independent experiments, and data points represent individual images. For F and I (left), data from two independent experiments were combined, with 4 biological replicates for F and 3 biological replicates. H and K are representative of 2 experimental repeats with 3 biological replicates.

To determine whether ATRi’s increase dU in cellular DNA when UNG is disrupted, we generated clonal B16F10 UNG knockout and wild-type (WT) control cell lines using CRISPR/Cas9 ^56^. We treated B16F10 WT and UNG knockout cells with ATRi AZD6738, purified and digested DNA into its constituent bases, and quantitated dA and dU using LC-MS/MS ^57^. The number of dU residues in cellular DNA was increased in B16F10 UNG knockout, but not WT, cells after 48 hours of treatment with ATRi (Fig. 5B). Next, we quantitated micronuclei containing dU and AP sites in cells using *E. coli* UNG to excise dU, Endonuclease IV to induce a nick at an AP site, and Bst polymerase to insert a Cy3-labeled dUTP (Fig. 5C). The number of micronuclei was increased in both B16F10 UNG knockout and WT cells after a 24-hour treatment with ATRi (Fig. 5D). However, the number of dU-positive micronuclei was increased in B16F10 UNG knockout, but not WT, cells after a 24-hour treatment with ATRi (Fig. 5E, fig. S18A). The number of AP site-positive micronuclei was increased in both B16F10 WT and UNG knockout cells after a 24-hour treatment with ATRi, but the increases were statistically greater in UNG knockout cells (Fig. 5E). Thus, while the number of micronuclei induced by ATRi is similar in WT and UNG knockout cells, micronuclei in UNG knockout cells contain significantly more dU and AP sites.

To quantitate IFN-β signaling in cells, we knocked down UNG and/or DHX36 in B16F10 and MCF10A cells and treated them with ATRi and/or the selective thymidylate synthase inhibitor raltitrexed (RTX). IFN-β mRNA was induced in control, UNG knockdown, and DHX36 knockdown B16F10 cells after a 48-hour treatment with ATRi (Fig. 5F; fig. S18). However, the induction of IFN-β mRNA when both UNG and DHX36 were knocked down in B16F10 cells after a 48-hour treatment with ATRi was greater than that when either UNG or DHX36 was knocked down alone. Equivalent results were seen with the clinical antimetabolite RTX (fig. S20D). Furthermore, the ATRi-induced IFN-β mRNA in B16F10 cells when UNG and DHX36 are disrupted was STING-dependent (Fig. 5F; fig. S20C). Importantly, knocking down UNG and/or DHX36 in B16F10 cells did not cause cell death or cell cycle arrest (fig. S18D, S19). Furthermore, knocking down UNG and/or DHX36 in B16F10 cells did not impact ATRi-induced γH2AX or increased cytoplasmic DNA (Fig. 5G, H; fig. S20A), consistent with the premise that AP sites in cytoplasmic DNA are the variable that leads to increased IFN-β mRNA in UNG- and DHX36-disrupted B16F10 cells treated with ATRi.

We treated MCF10A cells with RTX and ATRi to induce IFN-β mRNA, because it is necessary to both inhibit ATR-dependent cell cycle checkpoints and block dNTP synthesis via multiple mechanisms to generate cytosolic DNA in this non-transformed human breast cell line. The induction of IFN-β mRNA in MCF10A cells after a 48-hour treatment with RTX and ATRi, when both UNG and DHX36 were knocked down, was greater than that when either UNG or DHX36 was knocked down alone (Fig. 5I; fig. S21A). Furthermore, the RTX- and ATRi-induced IFN-β mRNA in MCF10A cells when UNG and DHX36 are disrupted was STING-dependent (Fig. 5I, fig S23B). Importantly, knocking down UNG and/or DHX36 in MCF10A cells did not cause cell death or cell cycle arrest (fig. S21B, S22). Furthermore, knocking down UNG and/or DHX36 in MCF10A cells did not impact RTX- and ATRi-induced γH2AX or increased cytoplasmic DNA (Fig 5J, K; fig. S23A), consistent with the premise that AP sites in cytoplasmic DNA are the variable that leads to increased IFN-β mRNA in UNG- and DHX36-disrupted MCF10A cells treated with RTX and ATRi. These data are consistent with a model in which dU-containing fragments are processed to generate AP sites that bind DHX36 and antagonize cGAS.

## DISCUSSION

We investigated whether dU and AP sites affect cGAS activation. This work was prompted by prior observations that ATRi’s cause elevated levels of dU incorporation in nascent DNA ^49^. We synthesized DNA fragments containing high densities of these lesions. These were designed to resemble DNA fragments produced by genotoxic agents or radiation therapies, even though such lesion densities may be uncommon *in vivo*. We then synthesized DNA fragments with lower lesion densities to more closely model endogenous damage levels and assessed the physiological relevance of the identified mechanism. As few as 3 even spaced or clustered dU lesions in one strand only of a 120 bp DNA fragment significantly reduced cGAS and STING activation (Fig. 2C, D). Just 1 AP site in a 120 bp DNA fragment was sufficient to affinity purify DHX36 (Fig. 3F). Just 2 AP sites in 23 bases of dsDNA were recognized and unwound by DHX36, and this antagonized cGAS activation *in vitro* (Fig. 3J, 4M). Since clusters of two or more AP sites within <21 bp (one to two DNA helical turns) on opposing strands are a hallmark of ionizing radiation damage, this density of lesions is physiologically relevant ^58,59^.

AP sites are among the most abundant DNA lesions and preferentially form in single-stranded DNA exposed at replication forks, where deamination and depurination occur far more readily than in double-stranded DNA ^16^. Spontaneous depurination and depyrimidination generate approximately 10,000–12,000 and ∼500–600 AP sites per mammalian cell per day, respectively ^16^. In addition, cytosine deamination produces ∼100–500 dU lesions per cell per day, while oxidation generates ∼3,000 8-oxoG lesions per cell per day ^16^. The genomic distribution of dU and 8-oxoG is non-random with 8-oxoG enriched in gene deserts, gene promoters, and untranslated regions, and dU enriched in centromeric and telomeric regions ^60–63^. dU and 8-oxoG are two of 30–50 chemically distinct base lesions that are all funneled through the AP repair intermediate ^17^. The steady-state densities of base lesions may compound at AP hotspots, converting a distributed array of low-level lesions into a density that can overwhelm repair capacity generating dsDNA fragments containing AP sites, particularly in cancer patients receiving chemotherapy and radiation ^17,64^.

In cancer patients, the thymidylate synthase inhibitor RTX raises dU levels ∼150-fold, concentrated in early-replicating regions, sites of transcription-coupled repair, and loci undergoing epigenetic reprogramming ^65,66^. Because these lesions persist unexcised at replication forks, true dU and AP-site density is likely far higher than measured, with AP sites clustering behind forks ^67^. Separately, upregulated cytidine deaminase activity in many cancers generates widespread dU lesions, producing the most common mutational signature in human cancers, reflected in kataegis, localized mutation clusters that escaped faithful repair ^9–11,68,69^. These mechanisms compound with ATR inhibitors, which function as both antimetabolites and checkpoint inhibitors, driving dense dU clusters ^49^. Consistent with this, cytidine deaminase generates AP sites at replication forks, and ATRi selectively trigger replication catastrophe in cells with high cytidine deaminase activity ^70^.

Here we show that DHX36 binds DNA fragments containing AP sites and antagonizes cGAS activity. The exonuclease TREX1 normally degrades cytosolic DNA fragments to limit inappropriate cGAS-dependent IFN-β signaling, but AP sites and 8-oxoG block TREX1 activity, and this may allow cytosolic DNA containing AP sites to accumulate and activate cGAS ^71–74^. DHX36 binding to this DNA may prevent autoimmune disorders and, since IFN-I signaling is critical for the effectiveness of checkpoint inhibitors, shape antitumor responses, and autoimmune side effects of chemo-immunotherapy in cancer patients. Complementing this model, DHX36 was recently shown to limit immune activation by unwinding G4-RNA (restraining RIG-I and PKR) and G4-DNA (limiting double-strand breaks) ^34,75^.

The importance of restraining cGAS-dependent IFN-β signaling is underscored by RNASEH2B and TREX1 that cause Aicardi-Goutières Syndrome ^71,76^. These mutations lead to the accumulation cytosolic DNA and cGAS-dependent IFN-β that drives chronic systemic inflammation. DHX36’s recognition of DNA lesions to antagonize cGAS thus extends a broader paradigm in which lesion-processing enzymes shape IFN-I signaling.

This mechanism has direct clinical relevance. Antimetabolites (5-FU, pemetrexed) and alkylating agents (temozolomide) incorporate dU or generate lesions that drive futile repair cycles, producing cytosolic DNA fragments containing dU and AP sites ^49^. Antimetabolites such as 5-FU and pemetrexed, standard-of-care first line therapies for colorectal and non-squamous non-small cell lung cancer, respectively, and alkylating agents such as temozolomide, standard-of-care first line therapy for glioma, are widely used in the oncology clinic. These fragments may arise within treated cells and, following cell death, be released into the tumor microenvironment and periphery for uptake by immune cells. DHX36 binding to these lesions may therefore be a frequent, clinically relevant modulator of immune responses to standard chemotherapy regimens.

### Limitations of the Study

The initial DNA fragments used to identify DHX36 to AP sites contained lesion densities that may be uncommon *in vivo*, though we subsequently showed 1–3 lesions are sufficient for DHX36 binding and function. We could not directly visualize DHX36–DNA colocalization in cells by conventional immunofluorescence and instead relied on FRET and proximity ligation assays. Our attempts to formally test the requirement for DHX36 helicase activity in cells faced technical constraints. siRNA-resistant plasmid complementation was not feasible because IFN-β mRNA induction by the plasmid DNA itself exceeded responses to the short DNA fragments used throughout this study. Peptide-mediated protein transfection allowed complementation with recombinant DHX36, but this was validated at a single timepoint using a single downstream readout (phospho-TBK1). Experiments were largely restricted to two cell lines, and whether this mechanism generalizes across tumor types remains untested. Finally, all data derive from *in vitro* and cell-based assays, and *in vivo* validation of DHX36 depletion as a strategy to enhance antitumor immunity or checkpoint inhibitor efficacy will require tumor cell-specific DHX36 gene or mRNA targeting, or a selective DHX36 inhibitor.

## Supporting information

Pandya Key Resource Table

Pandya Supplemental Data

## ACKNOWLEDGMENTS

AI-assisted technologies were not used in the preparation of the manuscript.

## AUTHOR CONTRIBUTIONS

Conceptualization: CJB, BDF, JHB, PLO, PP, PSM, YC, ZJC

Methodology: KMM, SMH

Investigation: PP, YZ, EN, YD, SHK, KRM, ZLO, FPV, TT, JJD, RB, MD, AH, SP, KV, GAG, MJC, CMSC, LRM, MZ

Funding acquisition: JHB, KMA, PLO, TPC, YC, ZJC, BDF

Project administration: CJB

Supervision: JHB, KMA, SCW, TPC, YC, PSM, ZJC, BDF

Writing – original draft: CJB and PSM

Writing – review & editing: PP, SHK

## DATA AND MATERIALS AVAILABILITY

The mass spectrometry proteomics data have been deposited to the ProteomeXchange Consortium via the PRIDE partner repository ^30^.

**Project Name:** Uracil Destabilizes DNA to Prevent cGAS-Mediated Immune Detection

**Project accession:** PXD070654

**Reviewer access details:**

Log in to the PRIDE website using the following details:

**Project accession:** PXD070654

**Token:** wuQh81CWgoQB

Alternatively, reviewer can access the dataset by logging in to the PRIDE website using the following account details:

**Password:** o0pLGqjQU2Pt

