## Supplementary material for "DHX36 binds abasic sites and prevents cGAS-mediated immune detection": Pandya Key Resource Table

**KEY RESOURCES TABLE**

| REAGENT or RESOURCE | SOURCE | IDENTIFIER |
| --- | --- | --- |
| Antibodies | | |
| Anti-mouse pSTING (S365) | Cell Signaling | 72971 |
| Anti-human pSTING (S366) | Cell Signaling | 19781 |
| Anti-STING | Cell Signaling | 50494 |
| Anti-DHX36 | Proteintech | 131591-AP |
| Anti-POLR3A | Cell Signaling | 12825 |
| Anti-IFI16 | Cell Signaling | 14970 |
| Alexa Fluor 647 anti-IFI16 | Abcam | Ab310192 |
| Anti-GAPDH | Abcam | Ab9485 |
| PE anti-mouse H-2Ld/H-2Db, clone 28-14-8 | BioLegend | 114507 |
| PE mouse IgG2a, κ isotype control, clone MOPC-173 | BioLegend | 400211 |
| PE-conjugated HLA-A,B,C, clone W6/32 | BioLegend | 311406 |
| Anti-biotin | Sigma-Aldrich | B7653 |
| Streptavidin, Alexa fluor 594 | Invitrogen | S32356 |
| Anti-pH2A.X (Ser139) | Cell Signaling | 9718 |
| Anti-UNG | Proteintech | 67490-1-I |
| Anti-β-actin | Sigma-Aldrich | A5441 |
| Anti-α-tubulin | Cell Signaling | 2144 |
| Anti-SMUG | Abcam | Ab192240 |
| Alexa Fluor 488 anti-G3BP1 | Cell Signaling | 94496 |
| Anti-FLAG M2 | Sigma-Aldrich | F1804 |
| Anti-pTBK1 (S172) | Cell Signaling | 5483 |
| Anti-TBK1 | Cell Signaling | 3504 |
| Alexa Fluor 647 anti-rabbit | Invitrogen | A-21245 |
| Alexa Fluor 488 anti-rabbit | Invitrogen | A-11008 |
| Alexa Fluor 594 anti-rabbit | Invitrogen | A-11012 |
| Chemicals, peptides, and recombinant proteins | | |
| FluoroFix buffer | BioLegend | 422101 |
| Viability dye eFluor780 | Invitrogen | 65-0865-18 |
| Normal mouse serum | Invitrogen | 24-5544-94 |
| Normal human serum | Invitrogen | 31876 |
| Flow cytometry staining (FCS) buffer | Invitrogen | 00-4222-26 |
| OneComp eBeads compensation beads | Invitrogen | 01-1111-42 |
| FxCycle Violet Ready Flow Reagent | Invitrogen | R37172 |
| DAPI | Sigma-Aldrich | F-6057 |
| Cy3 siRNA transfection control | Invitrogen | AM4621 |
| Lyovec | Invivogen | Lyec-1 |
| ProteoCarry (Protein transfection reagent) | Funakoshi | FDV-0015 |
| DharmaFECT1 transfection reagent | Horizon discovery | T2001-02 |
| Lipofectamine CRISPRMAX cas9 transfection reagent | Thermo Fisher Scientific | CMAX00003 |
| Opti-MEM I reduced serum | Thermo Fisher Scientific | 31985062 |
| Gene knockout kit v2 mouse-Tmem173 (sting)-3.0nm (Crispr guide) | Synthego | |
| SpCas9, 1000pmol | Synthego | |
| AZD6738 (ATRi) | Astrazeneca | |
| Raltitrexed (RTX) | AddoQ Bioscience | |
| Uracil Glycosylase inhibitor (UGI) | New England Biolabs | M0281 |
| E.coli Uracil DNA Glycosylase | New England Biolabs | M0280 |
| Thermostable Endonuclease Q | New England Biolabs | M0701 |
| Thermolabile USER II Enzyme | New England Biolabs | M5508 |
| Lunascript RT master mix | New England Biolabs | M3010 |
| Luna Universal qPCR master mix | New England Biolabs | M3003 |
| PIPES | Sigma-Aldrich | P1851 |
| HEPES | Thermo Fisher Scientific | J60712.AK |
| Digitonin (5%) | Epicypher | 21-1004 |
| DMEM | Lonza | 12-604F |

| | | |
|---|---|---|
| Fetal Bovine Serum (FBS) | GEMINI Bioproducts | 900-108 |
| DMEM-F-12 | Corning | 10-092-CV |
| Horse serum sterile filtered | Gibco | 16050-122 |
| Animal-Free recombinant Human EGF | Thermo Fisher Scientific | AF-100 |
| Hydrocortisone | Sigma-Aldrich | H088-1G |
| Cholera toxin from Vibrio Cholerae | Sigma-Aldrich | C8052 |
| Insulin solution human | Sigma-aldrich | I9278-5mL |
| Pen/Strep | Gibco | 15140-122 |
| Phosphate buffered saline (PBS) | Fisher | BP2944-100 |
| Optima LC-MS grade water | Thermo Fisher Scientific | W6-4 |
| Optima LC-MS grade acetonitrile | Thermo Fisher Scientific | A955-4 |
| Optima LC-MS grade methanol | Thermo Fisher Scientific | A456-4 |
| 1,1,1,3,3,3-hexafluoro 2-propanol (HFIP) | Sigma-Aldrich | 105228 |
| Diisopropylethylamine (DIPEA) | Sigma-Aldrich | D125806 |
| AMP standard | Sigma-Aldrich | 1930 |
| dAMP standard | Sigma-Aldrich | D6375 |
| ATP standard | Sigma-Aldrich | A26209 |
| dATP standard | Sigma-Aldrich | D6500 |
| dTMP standard | Sigma-Aldrich | T7004 |
| dTTP standard | Sigma-Aldrich | T0251 |
| CMP standard | Sigma-Aldrich | C1006 |
| dCMP standard | Sigma-Aldrich | D7625 |
| CTP standard | Sigma-Aldrich | C1506 |
| dCTP standard | Sigma-Aldrich | D4635 |
| UMP standard | Sigma-Aldrich | U6375 |
| Propylene glycol | Sigma-Aldrich | P4347 |
| Dimethyl sulfoxide (DMSO) | Fisher | BP231-1 |
| DNase I | Sigma-Aldrich | D4263 |
| N-Lauroylsarcosine sodium salt | Sigma-Aldrich | BCBS4623V |
| Tris-HCl pH8.0 | Invitrogen | 15568-025 |
| Tris-HCl pH 7.5 | Invitrogen | 15567-027 |
| NaOH | Sigma-Aldrich | S8045-500G |
| NaCl | Fisher | S271-10 |
| Ethanol | Decon Labs, Inc. | 2716 |
| Streptavidin beads | Cell Signaling | 3419 |
| NucBlue Live Cell stain Ready Probes | Invitrogen | R37605 |
| Proteinase K | Invitrogen | AM2546 |
| RNase A | Thermo Fisher Scientific | EN0531 |
| RNase H | NEB | M0297 |
| RNase/DNase free water | MP Biomedicals | 8217739 |
| Hind III | Fisher | FD0504 |
| EcoRI | Fisher | FD0274 |
| Bam HI | Fisher | FD0054 |
| DNA Degradase Plus | Zymo Research | E2021 |
| Mouse serum | MP Biomedicals | 152282 |
| Whatman Hybond N+ Blotting Membrane | Millipore Sigma | Z761079 |
| Triton X100 | Fisher | BP151-500 |
| 10 % sodium dodecyl sulfate (SDS) | Fisher | BP2436-1 |
| Laemmli buffer | Bio-Rad | 1610737 |
| 16% (w/v) Paraformaldehyde (PFA) | Fisher | AA433689M |
| Tween-20 | Fisher | BP337-500 |
| Glycerol | EMD | GX0185-5 |
| NaF | Sigma-Aldrich | S7920-100G |
| NP40 | Fluka BioChemika | 56741 |
| cOmplete Mini, EDTA-free (protease inhibitor) | Roche | 11836170001 |
| 2’ Deoxyuridine | Sigma-Aldrich | MFCD00006527 |
| Uridine | Sigma-Aldrich | MFCD00006526 |
| Thymidine | Sigma-Aldrich | MFCD00006537 |

| | | |
|---|---|---|
| 2’-Deoxyguonosine monohydrate | Sigma-Aldrich | MFCD00150760 |
| 2’-Deoxyadenosine monohydrate | Sigma-Aldrich | MFCD00005754 |
| 2’-Deoxycytidine | Sigma-Aldrich | MFCD00006547 |
| Guanosine | Sigma-Aldrich | MFCD00010182 |
| Adenosine | Sigma-Aldrich | MFCD00005752 |
| Cytidine | Sigma-Aldrich | MFCD00006545 |
| Trizol | Ambion by Life Technologies | 15596026 |
| 2-Mercaptoethanol | Sigma-Aldrich | 516732 |
| BIOMOL Green | Enzo | BML-AK111 |
| Critical commercial assays | | |
| Mouse IFN-β DuoSet ELISA | R & D system | DY 8234 |
| NucBuster protein extraction kit | Millipore | 71183 |
| Direct-zol RNA isolation kit | Zymo research | R2052 |
| Duolink proximity ligation assay kit | Sigma-Aldrich | DUO92101 |
| CellTiter-Glo 2.0 cell viability assay | Promega | G9242 |
| PureLink genomic DNA mini kit | Invitrogen | K182001 |
| SYPRO Ruby protein gel stain | Invitrogen | S12001 |
| ExpiFectamine 293 transfection kit | Gibco | A14524 |
| Deposited data | | |
| Mass spectrometry data | ProteomeXchange Consortium via the PRIDE partner repository | Project accession: PXD070654 |
| Experimental models: Cell lines | | |
| B16F10 | ATCC | CRL-6475 |
| B16F10 Cas9 | Dr. Christopher Bakkenist | B16 Cas9 [1] |
| B16F10ΔUNG | Dr. Christopher Bakkenist | B16F10 ΔUNG [1] |
| MCF10A | ATCC | CRL-10317 |
| MCF10AΔcGAS | Dr. Shane Harding | |
| MCF10AΔSTING | Dr. Shane Harding | |
| MCF10AΔMAVS | Dr. Shane Harding | |
| MCF10AΔRIG-I | Dr. Shane Harding | |
| BJ | ATCC | CRL-2522 |
| BJ-TERT | Dr. Saumendra N Sarkar | |
| BJ-TERTΔSTING | Dr. Saumendra N Sarkar | |
| 293T | ATCC | CRL-3216 |
| Expi293F | Thermo Fisher Scientific | A14635 |
| Plasmid | | |
| **pFRT-DHX36iso1 (wild-type DHX36)** | Addgene | 159585 [2] |
| **pFRT-DHX36iso1E335A (helicase-inactive DHX36)** | Addgene | 159587 [2] |
| Oligonucleotides and siRNA sequences | | |
| Mouse IFN-β forward: 5'-AAGAGTTACACTGCCTTTGCCATC-3’ | IDT | N/A |
| Mouse IFN-β reverse: 5'-CACTGTCTGCTGGTGGAGTTCATC-3’ | IDT | N/A |
| Mouse GAPDH forward: 5´-CTCTGGAAAGCTGTGGCGTGATG-3’ | IDT | N/A |
| Mouse GAPDH reverse: 5´-ATGCCAGTGAGCTTCCCGTTCAG-3” | IDT | N/A |
| Mouse DDX58 forward: 5’-GAGACCGAGCGAGAGCTTAC-3’ | IDT | N/A |
| Mouse DDX58 reverse: 5’-CTGTTGCCCGGTTTGTTCTG-3’ | IDT | N/A |
| Mouse Trim30a forward: 5’-CCTGATCGTCCCAGTCGTGT-3’ | IDT | N/A |
| Mouse Trim30a reverse: 5’-AGTGCCAGCTTTCCGATCC-3’ | IDT | N/A |
| Human IFN-β forward: 5’-GCT TGG ATT CCT ACA AAG AAG CA-3’ | IDT | N/A |
| Human IFN-β reverse: 5’-ATA GAT GGT CAA TGC GGC GTC-3’ | IDT | N/A |
| Human DDX58 forward: 5’-TGC GAA TCA GAT CCC AGT GTA-3’ | IDT | N/A |
| Human DDX58 reverse: 5’-TGC CTG TAA CTC TAT ACC CAT GT-3’ | IDT | N/A |
| Human ACTB forward: 5’-GCC GAC AGG ATG CAG AAG GAG ATC A-3’ | IDT | N/A |
| Human ACTB reverse: 5’-AAG CAT TTG CGG TGG ACG ATG GA-3’ | IDT | N/A |
| MCV T Ag forward: 5’-TTACCCAAAGCCCTCTGTTG-3’ | IDT | N/A |
| MCV T Ag reverse: 5’-AGAGGCCAGCTGTAATTGGA-3’ | IDT | N/A |
| Human IFN-β forward: 5’-TGGGAGGATTCTGCATTACC-3’ | IDT | N/A |

| | | |
|---|---|---|
| Human IFN-β reverse: 5’-CAGCATCTGCTGGTTGAAGA-3’ | IDT | N/A |
| Human ISG56 forward: 5’-CCAGAAATAGACTGTGAGGAAGG-3’ | IDT | N/A |
| Human ISG56 reverse: 5’-CCCTATCTGGTGATGCAGTAAG-3’ | IDT | N/A |
| Human GAPDH forward: 5’-GTCATCAATGGAAATCCCATCACC-3’ | IDT | N/A |
| Human GAPDH reverse: 5’-TGAGTCCTTCCACGATACCAAA-3’ | IDT | N/A |
| Human KCNJ10 forward: 5’-GCGCAAAAGCCTCCTCATT-3’ | IDT | N/A |
| Human KCNJ10 Reverse: 5’-CCTTCCTTGGTTTGGTGGG-3’ | IDT | N/A |
| Mouse mTert forward: 5’-CTAGCTCATGTGTCAAGACCCTCTT-3’ | IDT | N/A |
| Mouse mTert Reverse: 5’-GCCAGCACGTTTCTCTCGTT-3’ | IDT | N/A |
| siDHX36.1 sense: GGUGUUCGGAAAAUAGUAATT | IDT | Manuscript [3] |
| siDH36.1 Antisense: UUACUAUUUUCCGAACACCTT | IDT | Manuscript [3] |
| siDHX36.2 sense: GCACUUUACAUGAUCUCUUTT | IDT | Manuscript [3] |
| siDHX36.2 Antisense: AAGAGAUCAUGUAAAGUGCTT | IDT | Manuscript [3] |
| On-TARGETplus Mouse Dhx36 (72162) siRNA – SMART pool | Horizon discovery | L-058718-01-0010 |
| On-TARGETplus Mouse UNG (22256) siRNA – SMART pool | Horizon discovery | L-043755-01-0010 |
| On-TARGETplus Human UNG (7374) siRNA – SMART pool | Horizon discovery | L-011795-00-0020 |
| On-TARGETplus Human DHX36 (170506) siRNA – SMART pool | Horizon discovery | L-013167-01-0050 |
| On-TARGETplus Human SMUG1 (23583) siRNA – SMART pool | Horizon discovery | L-012838-01-0020 |
| On-TARGETplus Human POLR3A (11128) siRNA – SMART pool | Horizon discovery | L-019741-01-0005 |
| On-TARGETplus Human MAVS (57506) siRNA – SMART pool | Horizon discovery | L-024237-00-0005 |
| On-TARGETplus Non-targeting pool (siNT) | Horizon discovery | D-001810-10-20 |
| Software and algorithms | | |
| GraphPad Prism 10.1.1 | GraphPad | https://www.graphpad.com/scientific-software/prism/ |
| FlowJo v10 | BD Biosciences | https://www.flowjo.com/solutions/flowjo |
| QuantStudio software | Thermo Fisher Scientific | N/A |
| Other | | |
| Ni-NTA columns | Cytiva | |
| HiTrap Heparin HP column | Cytiva | |

#### RESOURCE AVAILABILTY

##### Lead contact

Further information and requests for resources and reagents should be directed to and will be fulfilled by the lead contact, Christopher J. Bakkenist (cjb38@pitt.edu).

##### Data and code availability

• The mass spectrometry proteomics data have been deposited to the ProteomeXchange Consortium via the PRIDE partner repository [4], Project accession: PXD070654.

• Any additional information required to reanalyze the data reported in this paper is available from the lead contact upon request.

### EXPERIMENTAL MODEL AND SUBJECT DETAILS

#### Cell culture

B16F10, B16F10ΔSTING, and B16F10ΔUNG were cultured in D-MEM, 10% fetal bovine serum, and 1% Penicillin-Streptomycin. MCF10A, MCF10AΔcGAS, MCF10AΔMAVS, MCF10AΔSTING, and MCF10AΔRIG-I were cultured in D-MEM/F-12, 5% horse serum, 1% Penicillin-Streptomycin, EGF (20 ng/mL), hydrocortisone (0.5 µg/mL), cholera toxin (100 ng/ml), and insulin (10 ng/mL). Expi293F were grown in suspension in Expi293 expression medium at 37°C in 8% CO2 to a cell density of $2.5 \times 10^6$ cells/mL.

#### Cell treatment

B16F10 were treated with 5 µM AZD6738 (ATRi) or 10 nM raltitrexed (RTX) in complete culture media. MCF10A were treated with 1 µM ATRi + 10 nM RTX in complete culture media.

### METHODS DETAILS

#### Transfection of DNA fragments into cells

Double-stranded DNA fragments were synthesized by Integrated DNA Technologies (IDT). Lyophilized DNA fragments were reconstituted in nuclease-free water to a final concentration of 1 mg/mL. Cells were seeded in 35 mm culture dishes in 2 mL media at a density of $7 \times 10^4$ cells per dish and allowed to adhere overnight. The following day, cells were transfected with DNA–Lyovec complexes. Briefly, DNA was added to 100 µL of Lyovec reagent and the mixture was incubated at room temperature for 15 min to allow complex formation. This mixture was added to the cells in complete media.

#### Transfection of siRNAs into cells

Si-RNA targeting human DHX36, human SMUG1, human UNG, human MAVS, human POLR3A mouse DHX36, mouse UNG, and non-targeting pool were synthesized by Horizon discovery; published sequences for siDHX36.1 and siDHX36.2 were synthesized by IDT. Lyophilized siRNAs from Horizon discovery were reconstituted to 20 µM using 1 x siRNA buffer, and siRNAs from IDT were reconstituted to 2.5 µM using nuclease-free water. B16F10 and MCF10A were transfected with siRNA using Dharmafect1 transfection reagent (Dharmacon) according to the manufacturer’s protocol. Briefly, B16F10 ($30 \times 10^3$ cells per well in 12-well plate) and MCF10A ($85 \times 10^3$ cells per well in 6-well plate) were seeded. The following day, the transfection mixture was prepared by diluting 10 µL siRNA in 190 µL of Opti-MEM reduced-serum medium (Solution A) and 1.25 µL of Dharmafect1 in 198.75 µL of Opti-MEM reduced-serum medium (Solution B). Solutions A and B were incubated separately for 5 min at room temperature, followed by mixing and incubation for an additional 30 min at room temperature. The resulting transfection mixture was further diluted with antibiotic free media for B16F10 or used without further dilution for MCF10A. Before transfection, the cell culture media was replaced with 500 µL of antibiotic-free cell culture media per well, and the transfection mixture was added dropwise to the cells.

#### Transfection of Expi293F

300 mL cultures of Expi293F were then transfected with 1 µg/mL of DHX36 plasmid DNA using the ExpiFectamine 293 Transfection Kit, according to the manufacturer’s protocol. ExpiFectamine enhancers were added 20 hours post transfection and cells were harvested 48 h post transfection, then pelleted, flash frozen, and stored in the -80°C.

#### Enzymatic treatment of DNA fragments

To generate single-strand DNA, 10 µM DNA fragments were incubated at 95°C for 5 min and then immediately placed on ice. To generate AP sites, DNA fragments containing dU were incubated with *E.coli* Uracil-DNA Glycosylase (UDG; 1unit/ 5 µg DNA; New England Biolabs #M0280) for 15 min at 37°C. The reaction was stopped by incubation with Uracil Glycosylase Inhibitor (UGI; New England Biolabs # M0281) for 1 hour (h) at 37°C. To generate nicks and gaps, DNA fragments containing dU were incubated with Thermostable Endonuclease Q (5 unit/ 5 µg DNA; New England Biolabs #M0701) or Thermolabile USERII Enzyme (5 unit / 5 µg DNA; New England Biolabs #M5508) at 75°C for 90 min or 37°C for 15 min, respectively. USERII was heat inactivated (65°C for 15 min) to stop the reaction.

#### RNA isolation and qPCR analysis

Cells were collected in Trizol, and total RNA was extracted using the Direct-zol RNA kit (Zymo Research) according to the manufacturer’s protocol. cDNA was synthesized in a 10 µL reaction containing 500 ng total RNA and 2 µL Lunascript RT supermix (New England Biolabs) by incubating at 25°C for 2 min, 55°C for 10 min, and 95°C for 1 min. cDNA was either used immediately or stored at -20°C.

qPCR analysis was performed using the QuantStudio 3 Real-time PCR system (Thermo Fisher Scientific). Each qPCR was run in technical triplicates using 5 µL Luna Universal qPCR Master Mix (New England Biolabs), 1 µL of each primer at 2.5 µM, and 3 µL of diluted cDNA (30 ng/well). The cycling conditions included an initial denaturation at 95°C for 1 min, followed by 40 cycles of 95°C for 15 s and 60°C for 30 sec. Following amplification, melt curve analysis was performed by increasing the temperature from 60°C to 95°C in 0.1°C increments with continuous fluorescence acquisition to confirm PCR product specificity. Relative quantification was determined by the

ΔΔCt method, standardized against GAPDH (for B16F10) or β-actin (for MCF10A), and represented as a relative expression level to the control samples.

#### Immunoblotting

Cells were lysed in 50 mM Tris-HCl, pH 7.5, 150 mM NaCl, 50 mM NaF, 1% Tween-20, 0.5% NP40, and protease inhibitors with EDTA for 20 min on ice. Lysates were cleared by centrifugation and denatured in Laemmli sample buffer by heating to 95°C for 5 min. Proteins were resolved using 3-8% Tris-Acetate gels (NuPAGE) or 4-12% Bis-Tris gels (NuPAGE), and transferred to 0.45 μm nitrocellulose membranes (Bio-Rad). Membranes were blocked in Tris-buffered saline containing 0.05% Tween-20 (TBST) and 5% (w/v) nonfat dry milk, and incubated with primary antibodies overnight at 4°C. Membranes were then incubated with the appropriate secondary antibodies, and immunoreactive bands were visualized by chemiluminescence. Blots were stripped and re-probed with β-actin or α-tubulin antibodies for protein normalization.

#### IFN-β ELISA

Mouse IFN-β secretion in culture supernatants was quantitated using the Mouse IFN-β DuoSet ELISA kit (R&D Systems, DY8234), according to the manufacturer’s protocol. B16F10 ($7 \times 10^4$ cells per 35-mm dish) were transfected with the indicated DNA fragments (1 μg/mL) in 1 mL of complete growth medium. At 16 h post-transfection, 300 μL of culture supernatant was removed and replaced with an equal volume of fresh complete medium. Supernatants were collected at 40 h, centrifuged at 3,000 rpm for 5 min at 4°C to remove debris, and either analyzed immediately or stored at −20°C until use. Samples were assayed in technical duplicates at dilutions falling within the linear range of the IFN-β standard curve. Optical density was measured at 450 nm using a GloMax Explorer microplate reader (Promega), with wavelength correction performed by subtracting the absorbance at 560 nm. IFN-β concentrations were calculated from the standard curve generated according to the manufacturer’s protocol.

#### Affinity purification with biotin-DNA fragments

Cells were lysed in 50 mM Tris-HCl, pH 7.5, 150 mM NaCl, 50 mM NaF, 1% Tween-20, 0.5% NP40, and protease inhibitors with EDTA for 20 min on ice. Lysates were cleared by centrifugation. Lysates were pre-cleared by incubating with streptavidin beads for 45 min. Pre-cleared lysates were incubated with DNA fragments (10 µL of 10 µM) for 45 min at 4°C, and streptavidin beads (10 µL) were added for an additional 45 min. Beads were washed 5 times in lysis buffer. Affinity purified proteins were denatured in Laemmli buffer (Bio-Rad) at 95°C for 5 min. Affinity purified proteins were resolved in 3-8% Tris-Acetate gels (NuPAGE™), transferred to 0.45 µm nitrocellulose membranes (Bio-Rad) and immunoblotted. For experiments using recombinant DHX36, DNA fragments were incubated with 10 ng recombinant DHX36.

#### Mass Spectrometry

Protein complexes recovered by affinity purification were solubilized in 1× NuPAGE™ LDS sample buffer (Thermo Fisher Scientific) and resolved through 4–12% NuPAGE™ Bis-Tris gels. Briefly, each lane was stained, sectioned into eight equal slices, destained, and subjected to in-gel digestion with trypsin/LysC (Promega; 20 µg/mL, 37°C, 16 h). Peptides were extracted, desalted, and reconstituted in 0.1% trifluoroacetic acid (16 µL). Digests were analyzed by nanoflow liquid chromatography (Easy-nLC 1000; Thermo Fisher Scientific) coupled online to an Orbitrap Fusion Lumos Tribrid mass spectrometer (Thermo Fisher Scientific). MS data were searched against the human or mouse Swiss-Prot database (http://www.uniprot.org/uniprot/) using Proteome

Discoverer (v3.0; Thermo Fisher Scientific) with Mascot (v2.8.1; Matrix Science) and a decoy-based false discovery rate (FDR) assessment via Percolator. Peptide spectral matches were filtered to ≤1% FDR (Percolator $q \leq 0.01$).

#### Cell surface MHC-I analysis

Cell pellets were resuspended in flow cytometry staining (FCS) buffer (Invitrogen) and incubated with 100 µL 5% normal mouse serum (for B16F10) or 100 µL 5% normal human serum (for MCF10A) in PBS for 10 min on ice. Cells were stained with species specific primary antibodies or isotype control antibodies (all 1:100 in 100 µL FCS buffer) for 1 h on ice in the dark, and stained with eFluor780 fixable viability dye (1:3,000 in 100 µL PBS) for 10 min on ice in the dark, with FCS buffer washes between staining steps. Cells were analyzed live or after fixation in 175 µL FluoroFix (BioLegend) at room temperature for 2h in the dark. Acquisition was performed using a 4-laser CytoFLEX (Beckman Coulter), and analyses were performed using FlowJo V10. Single-stained OneComp eBeads (Invitrogen) were used as compensation controls for MHC-I or HLA-A, B, C. A single-stained mix of live and heat-killed (30 sec at 95°C) cells was used as the compensation control for eFluor780.

#### Quantification of nucleosides incorporated into the genome

Genomic DNA was prepared using the PureLink Genomic DNA Mini Kit (Invitrogen, K182002) protocol. 5 µg DNA was digested with RNase A (Thermo Fisher Scientific, EN0531), RNase H (New England Biolabs, M0297), HindIII, EcoRI, BamHI. Digested DNA was purified using the GeneJET PCR Purification Kit (Thermo Fisher Scientific, K0702). DNA was eluted with RNase/DNase free water. Technical replicates consisting of 500 ng samples of DNA were digested into single nucleosides using DNA Degradase Plus (Zymo Research, E2021). Samples were heated to 95°C. A second DNA Degradase Plus digestion was performed. To quantitate DNA constituent base composition, a fit for-purpose LC-MS/MS assay was implemented on a 1290 Infinity II Autosampler and Binary Pump (Agilent) and a SCIEX 6500+ triple quadrupole mass spectrometer (SCIEX). Chromatographic separation was conducted on an Inertsil ODS-3 (150 x 2.1 mm, 3 µm) reverse phase column (GL Sciences) at ambient temperature with a gradient mobile phase of methanol and water with 0.1% formic acid. MRM transitions of all analytes and isotopic internal standards were monitored to construct calibration curves. We were able to quantitate 1 rN per 20,000 bases from 1 mg DNA.

#### DHX36 purification

Purification from BL21 *RIPL E.coli:* Recombinant His-GFP-TEV-hDHX36 (full length) was expressed in BL21 RIPL *E. coli*. Cells were lysed on ice using sonication. Cell lysates were treated with 0.1% polyethyleneimine for 15 min at room temperature prior to chromatography to precipitate nucleic acid. His-GFP-hDHX36 was captured on 2 × 5 mL Ni-NTA columns (Cytiva) and protein was eluted with a linear gradient of Imidazole. Eluted protein was treated with 2 mg of TEV protease for 1 h at room temp. Cleaved protein was passed through 2 × 5 mL Ni-NTA columns to capture His-GFP. DHX36 that flowed through was further purified on a 5 mL HiTrap Heparin HP column (Cytiva) and eluted with a linear NaCl gradient. This was followed by HiTrap Q HP anion exchange (Cytiva), with the protein eluted with a linear NaCl gradient. Protein concentration and nucleic acid concentration were measured using nanodrop and stored in the following: 25 mM Tris-HCl pH 7.5, 150 mM NaCl, 1 mM DTT, 30% Glycerol. DHX36 free of nucleic acid contamination was used in our experiments.

Purification from Expi293F: Expi293F were transfected with pFRT-DHX36iso1 (WT: Addgene, 159585) or pFRT-DHX36iso1E335A (HI, Addgene, 159587) using ExpiFectamine 293 transfection kit (Gibco), and cultured for 48 h. Cells were harvested and homogenized on ice in lysis buffer containing 40 mM Tris pH 8, 500 mM NaCl, 0.5 mM TCEP, 10% glycerol, 0.1% Tween-20, 1 mM PMSF, and protease inhibitors, followed by sonication. Lysates were centrifuged at 18,000 × g for 30 min and the supernatants were incubated with FLAG-resin pre-equilibrated in buffer A (40 mM Tris pH 8, 100 mM NaCl, 0.5 mM TCEP and 10% glycerol) for 1 h. After extensive washing with buffer A, bound proteins were eluted with buffer A containing 0.2 mg/mL FLAG peptide.

#### DHX36-dependent ATP hydrolysis assay

ATP-dependent phosphate release was measured using BIOMOL Green (Enzo #BML-AK111-0250). For the experiments shown in Figure 3D, DNA fragments (60 nM) were pretreated with *E. coli* UNG for 15 min at 37°C, followed by UGI treatment for 1 h at 37°C to terminate the UNG reaction. The treated DNA fragments were then incubated with recombinant DHX36 protein (300 nM, purified from *E. coli*) in the presence of ATP for 15 or 30 min. For the experiments shown in Figure S11A, recombinant wild-type or helicase-inactive DHX36 (20 nM each, purified from Expi293F) was incubated with the indicated DNA fragments (30 nM), pretreated as described above, in the presence of ATP for 30 min or 1 h. Following the reactions, BIOMOL Green reagent was added and incubated for 30 min, and absorbance was measured at 620 nm using a microplate reader.

#### Confocal microscopy and FRET analysis

MCF10A were seeded in 35 mm glass bottom confocal dishes (70,000 cells/dish). Cells were transfected with Cy3-conjugated DNA fragments (1 µg/mL). 16 h later, cells were fixed using 2%

paraformaldehyde (PFA) and stained with primary antibodies followed by Cy5 conjugated secondary antibodies. Images were taken using confocal microscopy. Cy3 (donor) was excited at 560 nm and emissions collected in 6 nm bins from 570 nm to 750 nm.

#### Proximity Ligation Assay (PLA)

The PLA assay was carried out using the Duolink Proximity Ligation Assay (Sigma, DUO92101), according to the manufacturer’s protocol. Briefly, cells were plated on coverslips in 24-well plates and transfected with biotin-labeled DNA fragments for 6 or 16 h. Cells were fixed with 4% PFA for 15 min, washed with PBS, and blocked with Duolink Blocking Solution for 60 min at 37°C in a pre-warmed humidified chamber. Cells were then incubated overnight with primary antibodies against biotin (Sigma, B7653) and/or DHX36 (Proteintech, 13159-1-AP) diluted in Duolink Antibody Diluent at 4°C. Cells were washed three times for 5 min each with Wash Buffer A and then incubated with oligonucleotide-conjugated secondary antibodies (PLA Probe anti-Rabbit PLUS and anti-Mouse MINUS), diluted 1:5 in Antibody Diluent, for 1 h at 37°C. After washing three times for 5 min with Wash Buffer A, cells were incubated with 1× ligation solution containing ligase (1:40) for 30 min at 37°C. Cells were washed three times for 5 min each with Wash Buffer A and incubated with the polymerase mixture (1:80 in 1× amplification buffer) for 100 min at 37°C. After washing three times for 10 min each with Wash Buffer B, cells were counterstained with DAPI and mounted. Images were acquired at 60× magnification. Twenty-five images per group were randomly acquired under the same imaging conditions, and PLA signals were quantitated as the number of PLA dots per cell.

#### Immunofluorescence (IF)

MCF10A were transfected with siRNA. At the indicated times, cells were washed with PBS, fixed with 4% PFA for 15 min, and permeabilized with 0.5% Triton X-100 in PBS for 5 min. After blocking with PBS containing 0.5% bovine serum albumin (BSA), cells were incubated overnight at 4°C with anti-DHX36 antibody, followed by incubation with Alexa Fluor 488-conjugated goat anti-rabbit antibody for 1 h. Cells were then counterstained with DAPI.

For detection of the Cy3 signal, MCF10A were transfected with Cy3-labeled DNA fragments. After 16 h, cells were either fixed directly with 4% PFA for 15 min or pre-extracted with CSK buffer (10 mM PIPES, pH 6.8, 10 mM NaCl, 300 mM sucrose, 3 mM $MgCl_2$, and 0.5% Triton X-100) for 5 min on ice prior to fixation. Cells without CSK treatment were permeabilized with 0.5% Triton X-100 in PBS for 5 min after fixation, whereas CSK-treated cells were not further permeabilized. Cells were then washed with PBS and counterstained with DAPI.

For G3BP1 foci analysis, siNT or siDHX36 cells were treated with sodium arsenite (0.5 mM or 2 mM) for 1 h at 37 °C in complete cell culture media. Cells were washed with PBS, fixed with 4% PFA for 15 min, and permeabilized with 0.5% Triton X-100 in PBS for 5 min.

At least 20 non-overlapping fields were imaged using an Olympus FLUOVIEW FV3000 microscope at 60× magnification.

#### Quantitation of dU+ and AP+ micronuclei

Cells were treated and then processed for an *in vitro* BER assay. Briefly, cells were incubated with cytoskeletal buffer (100 mM NaCl, 300 mM sucrose, 10 mM PIPES pH 6.8, 3 mM MgCl2, and 0.5% Triton X-100) on ice for 5 min and fixed with 2% PFA for 10 min. Cells were permeabilized in 0.25% Triton X-100. Cells were labeled with Cy3-dUTP using uracil DNA-glycosylase (to identify dU+) or the absence of uracil DNA-glycosylase (to identify AP+), Endonuclease IV, Bst polymerase, Taq ligase, NAD+, 200 nM dATP, 200 nM dCTP, 200 nM dGTP, and 200 nM Cy3-dUTP. After the *in vitro* BER step, cells were blocked using 3% blocking agent for 30 min, followed by nuclei being stained with DAPI for 1 h in the dark. Images were captured with Nikon ECLIPSE Ti2 microscope.

#### dU+ or AP+ micronuclei counting and data representation

For Cy3-dUTP staining, foci that colocalized with micronuclei were regarded as positive. Nuclei that appeared apoptotic were excluded from analysis. The total number of micronuclei and Cy3+ positive micronuclei were quantitated using ImageJ software. Total, dU+ or AP+ micronuclei were counted in 5 or 4 microscopic fields (in each field ≥ 100 cells).

Frequency of micronuclei was calculated as:

$$Micronuclei\ frequency\ (\%) = \frac{total\ no.\ of\ micronuclei}{total\ no.\ of\ cells} * 100$$

Frequency of dU-positive or AP site-positive was calculated as:

$$dU+\ micronuclei\ frequency\ (\%) = \frac{total\ no.\ of\ dU{+}micronuclei}{total\ no.\ of\ cells} * 100$$

$$AP{-}site{+}micronuclei\ frequency\ (\%) = \frac{total\ no.\ of\ AP{-}site{+}micronuclei}{total\ no.\ of\ cells} * 100$$

#### Electrophoretic Mobility Shift Assay (EMSA)

Oligonucleotides with AP sites were generated by incubating oligos (40 nM) containing 2 sites of dU with 1 nM UDG for 60 min at room temp. UDG reaction buffer: 20 mM Tris-HCl pH 7.5, 50 mM NaCl, 1 mM DTT, 0.5 mM EDTA. As a negative control, a reaction was run using UDG buffer instead of UDG. After UDG reaction, 10 nM DNA was incubated with titrated concentration of DHX36 (purified from *E. Coli,* Figure 3I) or wild-type DHX36 and/or helicase-inactive DHX36 (purified from Expi293F, Figure S11D) at room temperature for 30 min to allow DHX36 time to bind. Final buffer conditions of the DHX36 binding reaction are as follows: 45 mM Tris-HCl pH 7.5, 75 mM NaCl, 2.3 mM MgCl2, 20 µg/mL BSA, 1 mM DTT, 7.5% Glycerol. To separate bound and unbound DNA, reactions were electrophoresed using a 10% native gel running at 120 V for 90 min on ice using 0.2 × TBE as running buffer. DNA was visualized using an Amersham Typhoon (Cytiva) scanning for Cy5. To quantify percent of DNA bound, band intensities were quantitated using ImageJ.

$$(\%)Bound = \frac{Intensity\ of\ Bound\ DNA}{Total\ Intensity}$$

#### DHX36-dependent helicase activity by FRET

Oligonucleotides with AP sites were generated by incubating oligos (200 nM) containing 2 sites of dU with 1 nM UDG for 60 min at room temperature. To measure DHX36 DNA unwinding activity, the gain of Cy3 signal upon loss of FRET was measured. Helicase activity was measured using a Duetta fluorometer (Horiba), an excitation wavelength 540 nm (direct excitation of Cy3), and an emission wavelength 560 nm. Fluorescence was measured in real time before and after the addition of DHX36. Cy3 signal was made relative to the signal of Cy3 after the addition of 0 nM DHX36 to account for dilution. The reaction buffer contained 20 mM Tris-HCl pH 7.5, 1 mM DTT, 0.5 mM EDTA, 4 mM $MgCl_2$, 20 µg/mL BSA, and 2 mM ATP. The final concentration of DHX36 was 600 nM, DNA was 50 nM, and UDG was 2.5 nM (when present, Figure 3J). For Figure S11D, helicase reactions contained 500 nM wild-type or helicase-inactive DHX36.

#### *In vitro* cGAS activity assay and cGAMP measurement

The ability of different types of DNA to activate cGAS was assessed in an *in vitro* cGAS activity assay as previously described [1,2]. Briefly, 60 nM DNA, with or without 100 nM DHX36 protein (purified from *E. coli*), was added to a reaction mixture containing 20 mM Tris-HCl (pH 7.5), 5 mM MgCl2, 0.2 mg/mL BSA, 5 mM ATP, 300 µM GTP and 30 nM recombinant human cGAS protein. Reactions were incubated at 37°C for 90 min and terminated by boiling at 95°C for 5 min, followed by centrifugation at 20,000 × g for 5 min. The supernatant, which contained cGAMP, was applied to $2.5 \times 10^5$ THP1-lucia ISG reporter cells permeabilized with 50 ng/mL perfringolysin O (PFO) and incubated at 37°C for 16 h. Secreted luciferase activity in the culture medium was measured by mixing this culture with detection buffer containing 1 µM coelenterazine (Gold Biotechnology), 50 mM HEPES, pH 7.5, 50 mM NaCl, 10 mM EDTA and 0.02% CHAPS. Luminescence was measured using a CLARIOstar plate reader (BMG LABTECH). A standard curve generated using serial dilutions of pure cGAMP was used for quantification.

#### Cell Viability

Cell viability was measured using the CellTiter-Glo 2.0 Cell Viability Assay (Promega, G9242) with minor modifications to the manufacturer’s protocol. Cells were transfected with siNT or siDHX36 as described above in (transfection of siRNA into cells) section. At each indicated time point, 30 µL of CellTiter-Glo reagent was added directly to the culture medium. The plates were incubated at room temperature for 10 min, followed by measurement of luminescence.

#### Cytosolic DNA extraction and quantitative PCR

Cells were treated and processed for cytosolic DNA extraction. Twenty percent of the cells were reserved for whole-cell DNA extraction, and the remaining cells were used for cytosolic fractionation. For cytosolic fraction, B16F10 ($3 \times 10^6$) or MCF10A ($2 \times 10^6$) cells were resuspended in 400 µL of cytosolic extraction buffer containing 150 mM NaCl, 50 mM HEPES (pH 7.5), 25 µg/mL digitonin, and protease inhibitor. The cells were gently resuspended by pipetting and incubated with end-over-end rotation for 10 min at 4°C. Samples were then centrifuged at 900 × g for 5 min at 4°C, and the supernatant was carefully transferred to a new tube without disturbing the pellet. The supernatant was subsequently centrifuged at 20,000 × g for 10 min at 4°C to remove residual cellular debris. Each centrifugation step was repeated once to further minimize contamination of the cytosolic fraction. DNA was purified from the cytosolic fractions using a silica membrane-based DNA purification kit. Cytosolic nuclear DNA was quantitated by quantitative PCR (qPCR) using mTert primers for B16F10 or KCNJ10 primers for MCF10A. qPCR was performed for 40 cycles of 95°C for 15 s and 60°C for 30 sec using 2× SYBR Green qPCR Kit (ABclonal).

#### γH2AX expression and cell cycle profile using flow cytometry

UNG and/or DHX36 were disrupted in B16F10 and/or MCF10A using siRNA for 48 h, as described above (in transfection of siRNA into cells) section. Following treatment, cells were collected, washed in PBS, resuspended in 100 µL PBS, and fixed by addition of 100 µL pre-warmed (37°C) Phosflow Fix Buffer I (BD Biosciences) and incubation at 37°C for 10 min. Following fixation, cells were washed in PBS, permeabilized for 30 min on ice in 200 µL pre-chilled (-20°C) Phosflow Perm Buffer III (BD Biosciences), and stored at -20°C for 1-3 days.

For staining following storage, cells were pelleted to remove Perm Buffer III, washed twice with flow cytometry staining (FCS) buffer (eBioscience), and blocked for 10 min on ice with 5% normal mouse serum (Invitrogen) in 100-150 µL FCS buffer. Cells were stained for 75-90 min on ice with Phospho-H2AX (Ser139) rabbit monoclonal antibody (clone 20E3, 1:500, Cell Signaling Technology) in 100 µL FCS buffer and then stained for 60 min at room temperature with Alexa Fluor 647-conjugated goat anti-rabbit IgG (H+L) secondary antibody (1:3,000, Invitrogen) in 100 μL FCS buffer. Washes between staining steps were performed in FCS buffer. For each knockdown/treatment condition in each experiment, samples stained with secondary antibody only were included to determine background/non-specific fluorescence. Immediately prior to flow cytometry, cells were stained for 30 min at room temperature with 40 μL FxCycle Violet Ready Flow Reagent (Invitrogen) in 200 μL FCS buffer.

Data were acquired using a 4-laser CytoFLEX cytometer and CytExpert software (both Beckman Coulter) with >30,000 cells acquired per sample. Data analyses were performed using FlowJo V10 software. Cell cycle gating was determined using the Watson Pragmatic algorithm univariate model in FlowJo V10. Median fluorescence intensities (MFI) were corrected for background/non-specific fluorescent signal by subtracting the MFI of the secondary antibody-only controls for each given knockdown/treatment condition within a given experiment prior to normalization to the mean of siNT Vehicle controls within that experiment. The gating strategy is shown in Supplemental Figure S24.

#### Wild-type or helicase-inactive DHX36 protein transfection into cells

DHX36 was disrupted in MCF10A using siDHX36. After 48 h, wild-type or helicase-inactive DHX36 (50 μg) were transfected using ProteoCarry protein transfection reagent (Funakoshi), according to manufacturer’s protocol. Briefly, lyophilized ProteoCarry reagent was reconstituted to a 50X stock solution using ultrapure water. For each well of a 6-well plate, the protein transfection mixture was prepared by combining 20 μL of 50X ProteoCarry reagent with 50 μg recombinant wild-type or helicase-inactive DHX36 protein in a final volume of 1 mL PBS. MCF10A transfected with siDHX36 were washed twice in PBS. The protein transfection mixture was then added dropwise to each well and cells were incubated with the mixture at 37°C for 1 h. The transfection mixture was removed, and the cells were washed twice with PBS. Cells were immediately transfected with DNA–Lyovec complexes containing DNA at a final concentration of 1 µg/mL in complete culture media and incubated for additional 6 h at 37°C.
