## Supplementary material for "DHX36 binds abasic sites and prevents cGAS-mediated immune detection": Pandya Supplemental Data

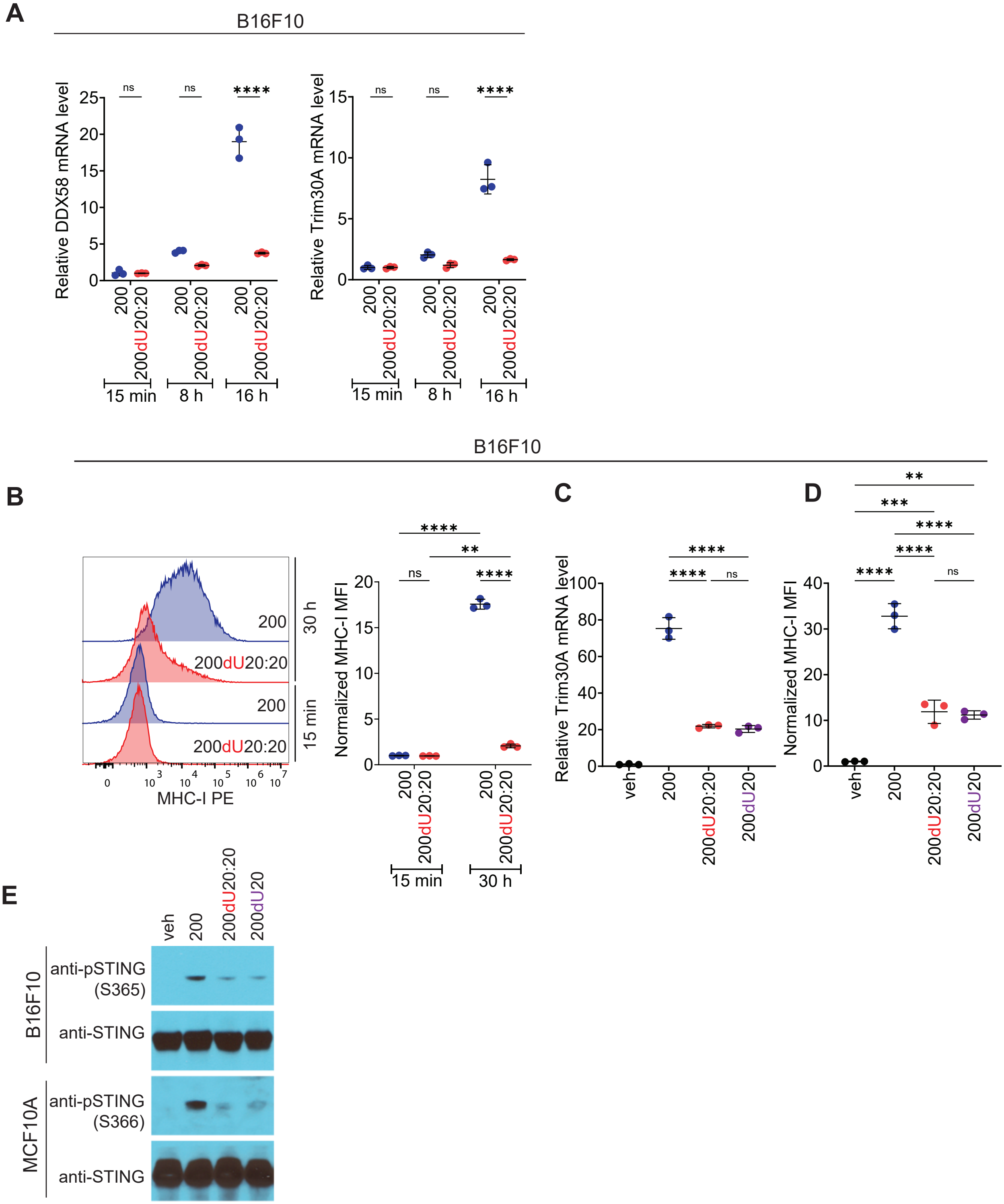


Pandya et al Figure S1

### Figure S1. Deoxyuridine in 200 bp DNA fragment reduces innate immune responses.

(**A-B**) B16F10 were transfected with DNA fragments (0.2 µg/mL) for the indicated times. DDX58 and Trim30A mRNA levels were quantitated by RT-qPCR (A), and cell-surface MHC-I was quantitated by flow cytometry (B). Data were normalized to the mean of each condition at 15 min. Representative histograms of MHC-I mean fluorescence intensity (MFI) are shown. **(C-D)** B16F10 were transfected with DNA fragments (1 µg/mL) for 16 hours (h). Trim30A mRNA level (C) and cell surface MHC-I expression (D) were quantitated. Data were normalized to the mean of vehicle (veh, transfection reagent only). (**E**) B16F10 and MCF10A were transfected with DNA fragments (1 µg/mL) for 6 h. Whole cell extracts were immunoblotted. Data are presented as mean ± S.D. $**p < 0.01$, $****p < 0.0001$, ns = not significant, determined by two-way ANOVA with Sidak's multiple comparisons test. Data are biological triplicates.

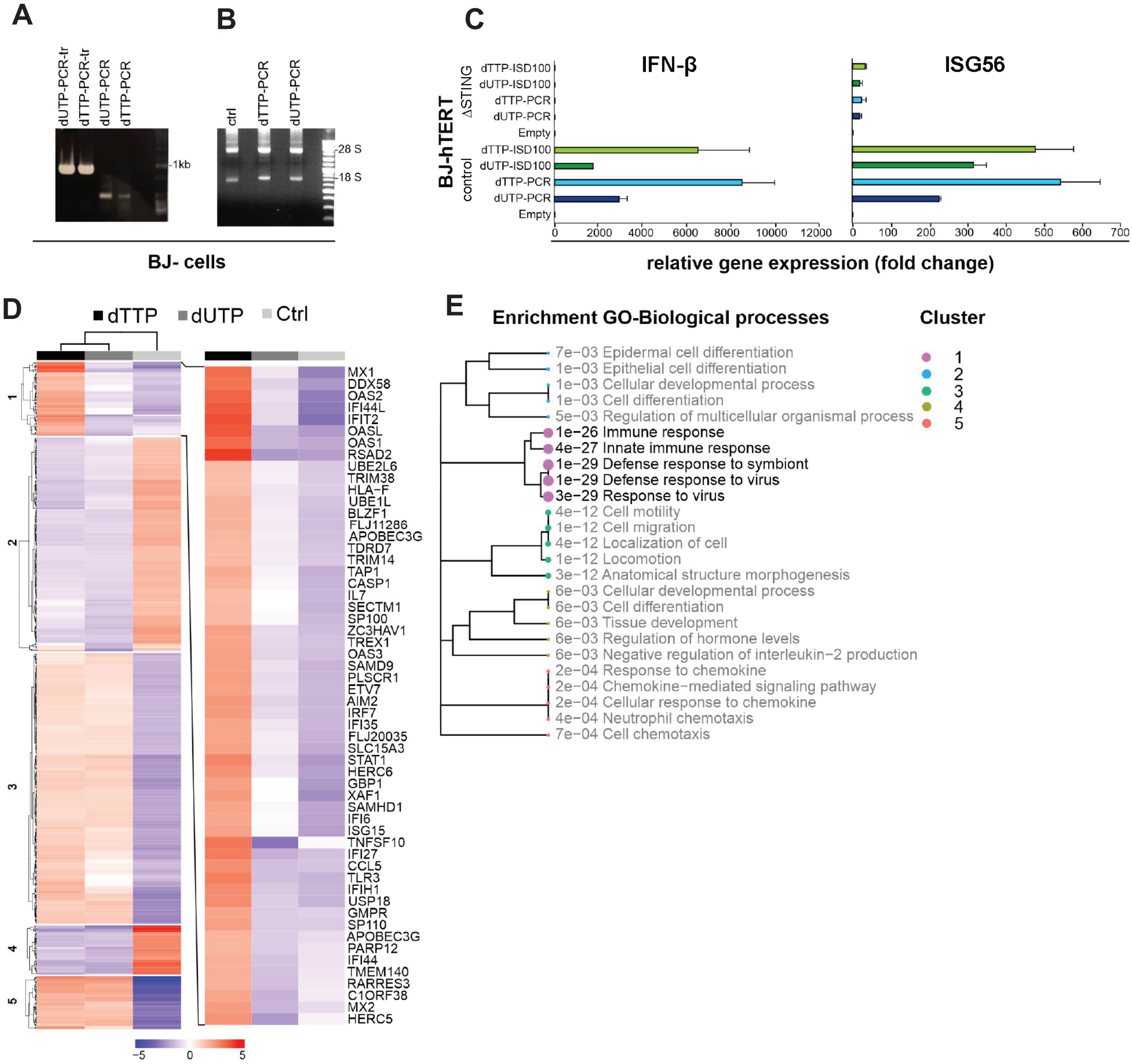


Pandya et al Figure S2

### Figure S2. Deoxyuridine in 1 kbp DNA fragment reduces innate immune responses.

(**A**) To generate an uracilated PCR product, an MCV TAg sequence (~63% AT-rich ~1 kB) was used as a template for PCR amplification with a dNTP mix containing either dTTP or dUTP. BJ cells were transfected with PCR amplified DNA fragments, referred to as dTTP-PCR-tr or dUTP-PCR-tr (shown in lanes 1 and 2). At 24 h after transfection, the presence and integrity of DNA fragments dTTP-PCR-tr or dUTP-PCR-tr was determined in total DNA harvested from cells using low cycle PCR amplification with internal primers (lanes 3 and 4). (**B**) BJ cells were transfected with control (no lipofectamine), or DNA fragments dTTP-PCR-tr or dUTP-PCR-tr and total RNA was extracted at 6 h. RNA integrity was assessed by gel electrophoresis prior to microarray analysis (D-E). (**C**) To generate a second uracilated PCR product, ISD100 was used as a template for PCR amplification with a dNTP mix containing either dTTP or dUTP. The PCR amplified DNA fragments are referred to as DNA fragments dTTP-ISD100 and dUTP-ISD100. DNA fragments dTTP-PCR-tr, dUTP-PCR-tr, dTTP-ISD100, and dUTP-ISD100 were transfected into parental and STING knockout (DSTING) BJ-hTERT. At 6 h after transfection, IFN-β and ISG56 mRNA levels were quantitated. (**D**) Total RNA (from B) was applied to a HG-U133A 2 Gene Array chip at the University of Pittsburgh Genomics and Proteomics Core facility. Data analysis was completed using iDEP 2.0 (https://doi.org/10.1186/s12859-018-2486-6). Data was transformed using EdgeR and the heatmap was generated using k-Means clustering for 5 clusters for to 500 genes. (**E**) Cluster 1 shows groups of genes that are differentially expressed after transfection with DNA fragments dUTP-PCR-tr and dTTP-PCR-tr.

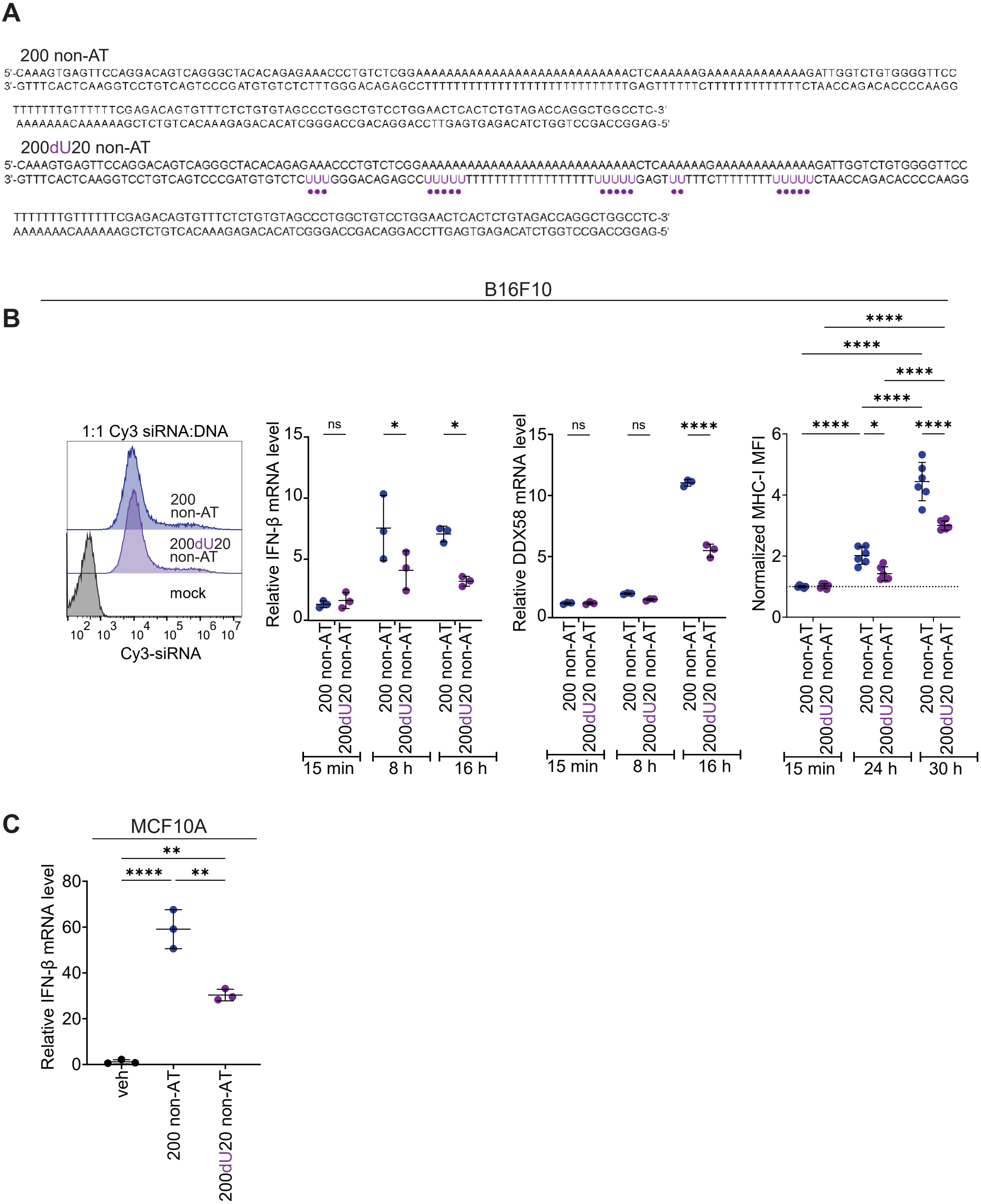


Pandya et al Figure S3

**Figure S3. Deoxyuridine in 200 bp non-AT DNA fragment reduces innate immune responses.**

(**A**) Sequences of 200 bp DNA fragments: 200 non-AT (unmodified), 200dU20 non-AT (dU incorporated in one strand only). **(B)** Representative histograms of Cy3 MFI for B16F10 co-transfected with DNA fragments and Cy3-labeled siRNA at a 1:1 ratio for 16 h (the first panel). B16F10 were transfected with DNA fragments (0.2 μg/mL) and IFN-β and DDX58 mRNA levels were quantitated by RT-qPCR analysis. Cell-surface MHC-I was quantitated by flow cytometry (the fourth panel). Data were normalized to the mean of each condition at 15 min. (**C**) MCF10A were transfected with DNA fragments (1 μg/mL) for 16 h. IFN-β mRNA level was quantitated and normalized to veh. Data are presented as mean ± S.D. $*p < 0.05$, $**p < 0.01$, $***p < 0.001$, $***p < 0.0001$, ns = not significant, determined by two-way ANOVA (B) or one-way ANOVA (C) with Sidak's multiple comparisons test. Data in B and C are biological triplicates. For MHC-I, data is combined from 2 experimental repeats.

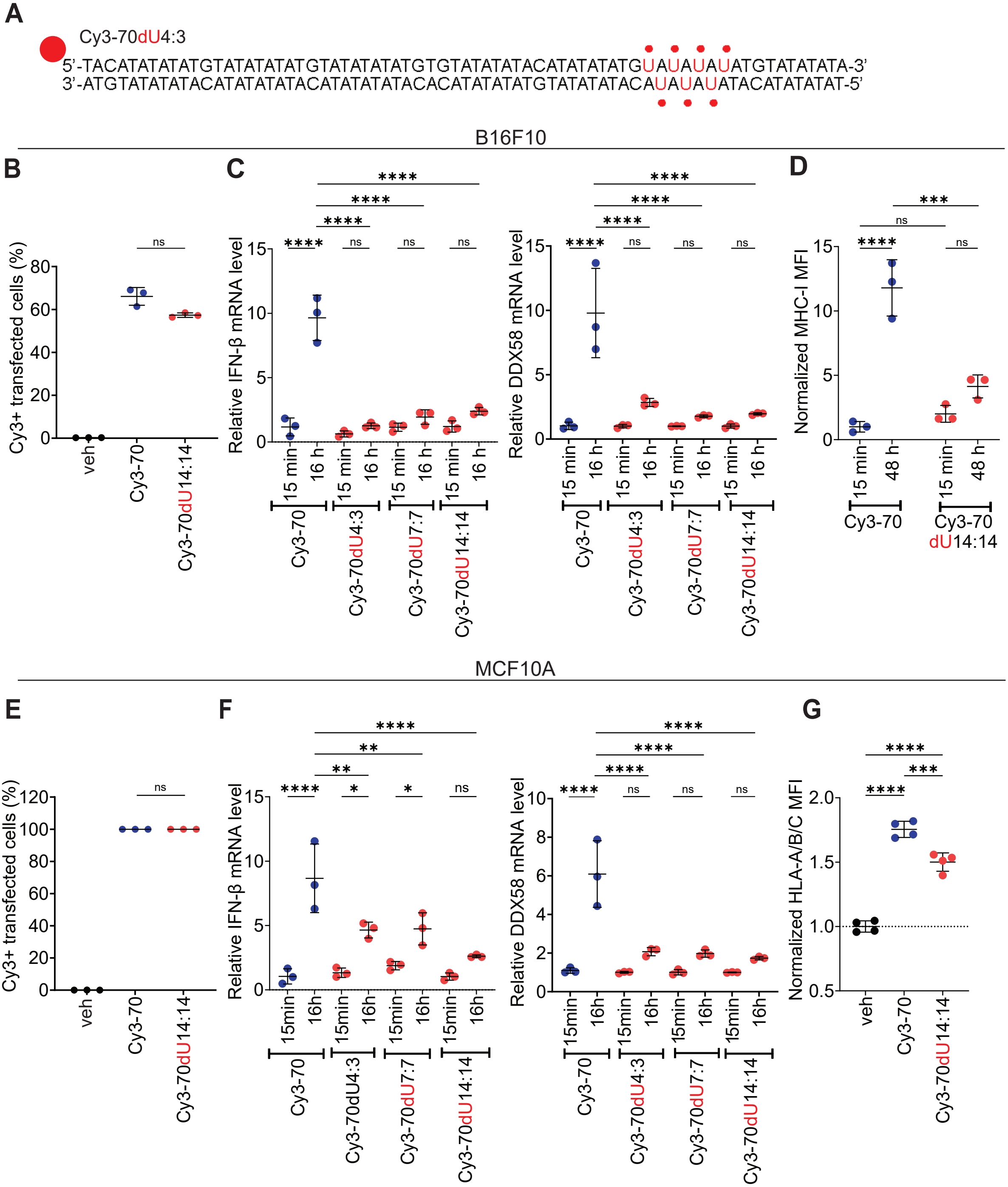


Pandya et al Figure S4

**Figure S4**. **Deoxyuridine in both strands of Cy3-70 bp DNA fragment reduces innate immune responses.**

**(A)** Sequence of 70 bp Cy3-labeled DNA fragment. **(B-G)** B16F10 (B-D) and MCF10A (E-G) were transfected with Cy3-labeled DNA fragments (0.2 µg/mL for B16F10; 1 µg/ml for MCF10A). Cy3+ transfected cells were quantitated at 16 h by flow cytometry (B, E). IFN-β and DDX58 mRNA levels were quantitated at 16 h and normalized to the mean of each DNA fragment at 15 min (C, F). Cell-surface MHC-I (D) or HLA-A/B/C (G) were quantitated by flow cytometry at 48 h (D) or 24 h (G), respectively. Cell surface MHC-I was normalized to the mean of each DNA fragment at 15 min; HLA-A/B/C MFI was normalized to veh. Data are presented as mean ± S.D. * $p < 0.05$, **$p < 0.01$, ***$p < 0.001$, **** $p < 0.0001$, ns = not significant, determined by one-way ANOVA. Data are biological triplicates, except G which is biological quadruplets.

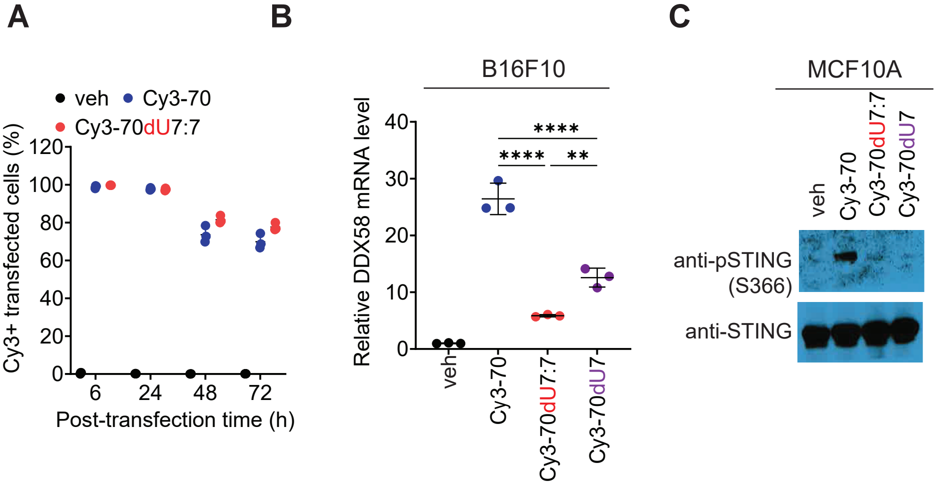


Pandya et al Figure S5

**Figure S5**. **Deoxyuridine in one strand only of Cy3-70 bp DNA fragment reduces innate immune responses.**

**(A)** MCF10A were transfected with Cy3-labeled DNA fragments (1 µg/mL), and Cy3+ transfected cells were quantitated by flow cytometry. **(B)** B16F10 were transfected with DNA fragments (1 µg/mL) for 16 h. DDX58 mRNA level was quantitated and normalized to veh. **(C)** MCF10A were transfected with DNA fragments (1 µg/mL) for 6 h, and whole cell extracts were immunoblotted. Data are presented as mean ± S.D. $**p < 0.01$, $****p < 0.0001$, determined by one-way ANOVA with Sidak's multiple comparisons test. Data are biological triplicates.

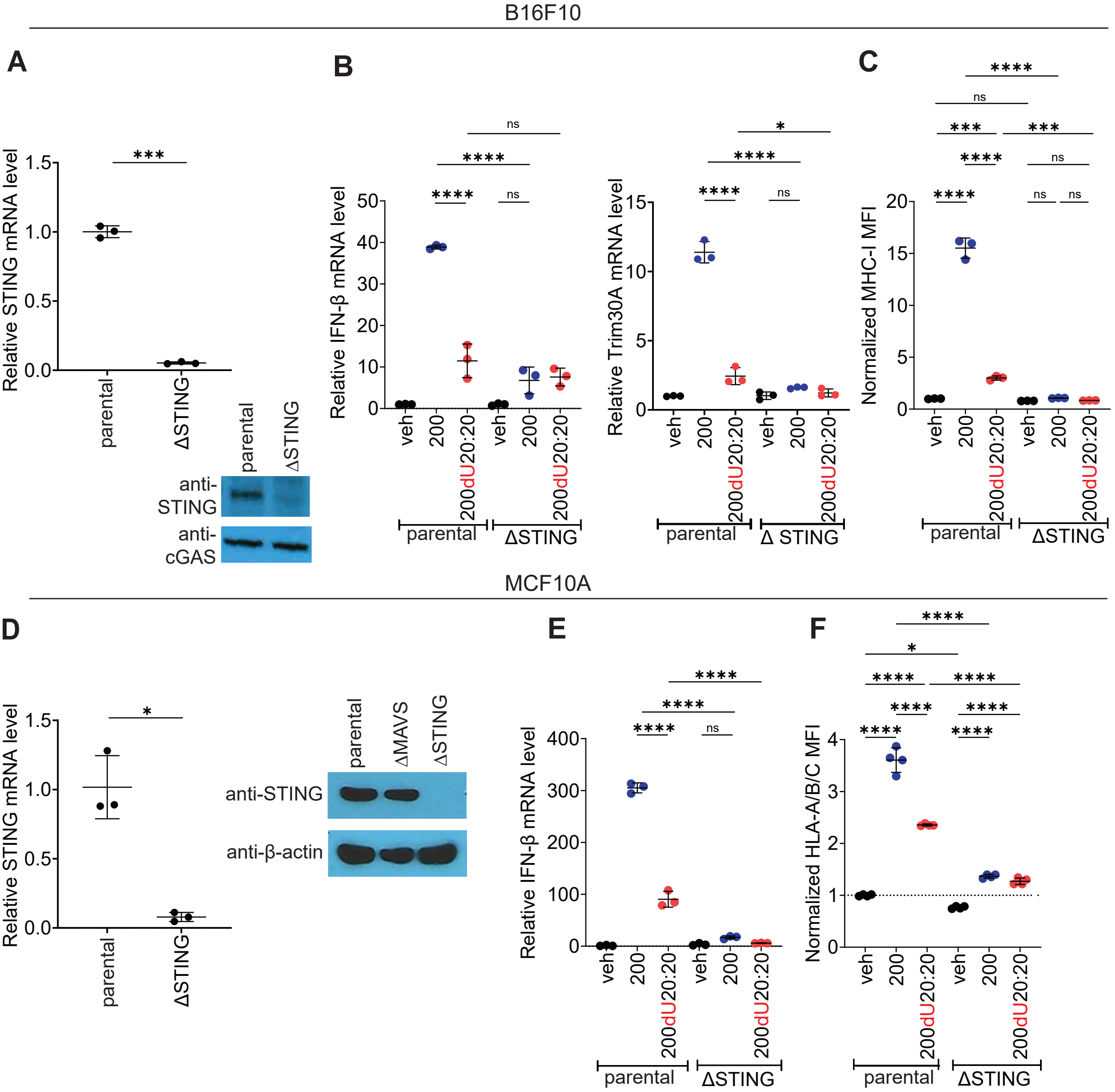


Pandya et al Figure S6

**Figure S6. Deoxyuridine in 200 bp DNA fragment reduces STING-dependent innate immune responses.**

**(A)** STING knockout in B16F10 (ΔSTING) was validated by RT-qPCR and immunoblot. **(B, C)** B16F10 parental and ΔSTING were transfected with DNA fragments (0.2 µg/mL). IFN-β and Trim30A mRNA levels were quantitated at 16 h, and cell surface MHC-I was quantitated at 30 h. Data was normalized to parental veh. **(D)** STING knockout in MCF10A (ΔSTING) was validated by RT-qPCR and immunoblot. **(E, F)** MCF10A parental and ΔSTING were transfected with DNA fragments (1 µg/mL). IFN-β mRNA level was quantitated at 16 h, and cell surface HLA-A/B/C was quantitated at 28 h. Data were normalized to parental veh. Data are presented as mean ± S.D. $*p < 0.05$, $**p < 0.01$, $***p < 0.001$, $****p < 0.0001$, ns = not significant, determined by Welch’s t test (A, D); one-way ANOVA with Sidak's multiple comparisons test (B, C, E, F). Data points represent biological triplicates.

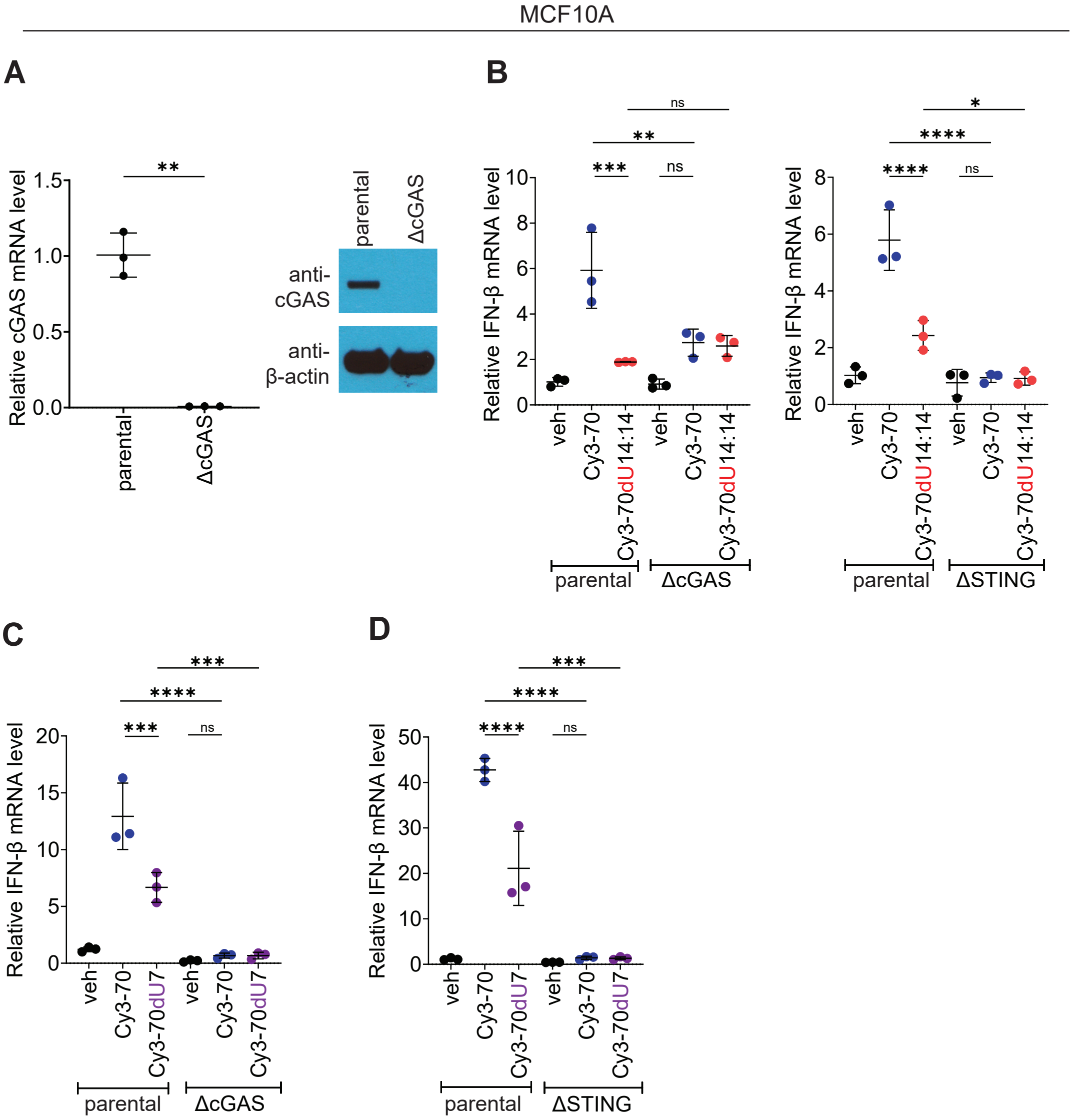


Pandya et al Figure S7

**Figure S7. Deoxyuridine in Cy3-70 bp DNA fragment reduces cGAS- and STING-dependent innate immune responses.**

**(A)** cGAS knockout in MCF10A (ΔcGAS) was validated by RT-qPCR and immunoblot. (**B-D**) MCF10A parental, ΔcGAS, and ΔSTING were transfected with DNA fragments (1 µg/mL). IFN-β mRNA level was quantitated at 16 h and normalized to parental veh. Data are presented as mean ± S.D. $*p < 0.05$, $**p < 0.01$, $***p < 0.001$, $****p < 0.0001$, ns = not significant, determined by Welch’s t test (A); one-way ANOVA with Sidak's multiple comparisons test (B-D). Data points represent biological triplicates.

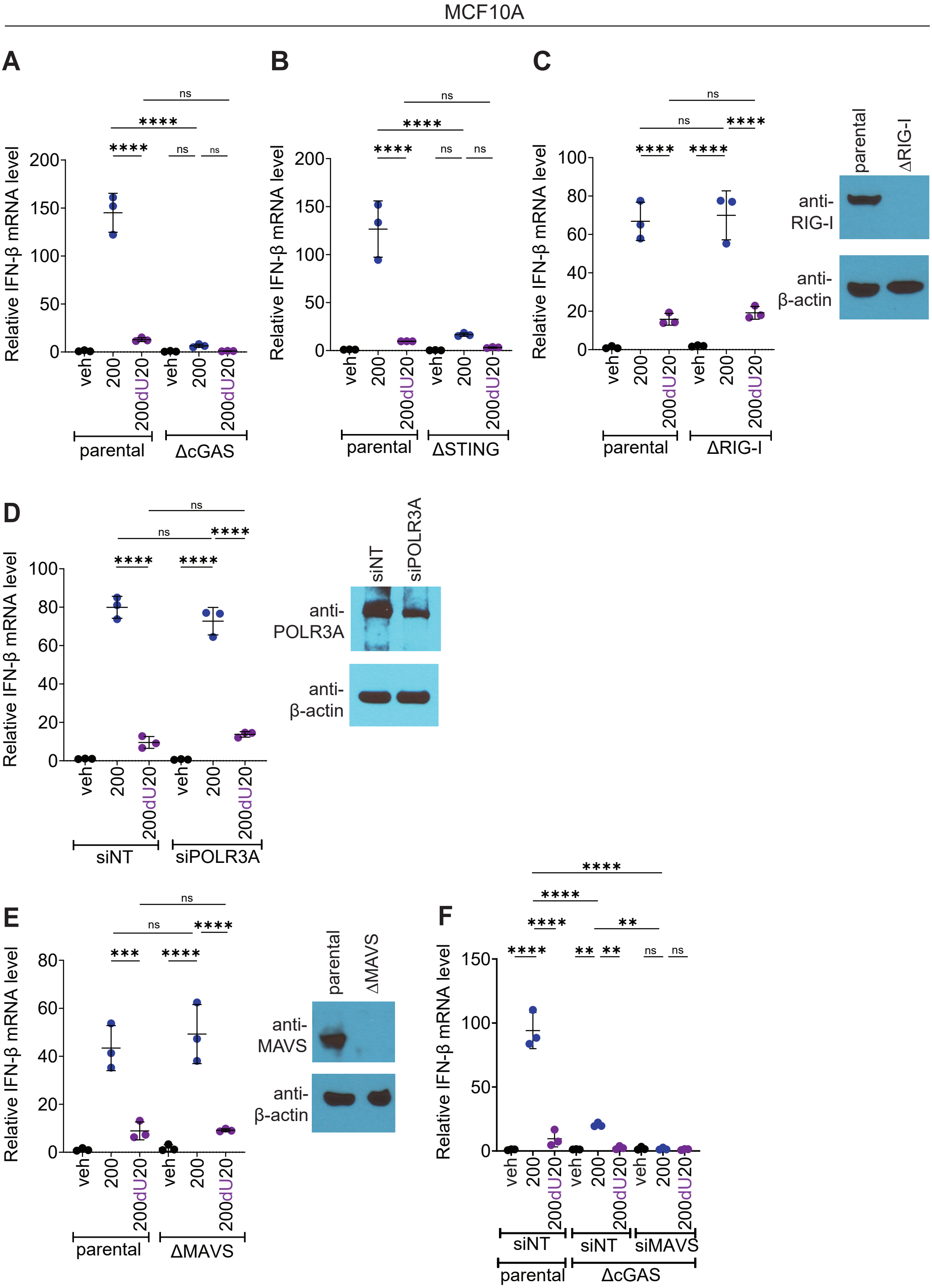


Pandya et al Figure S8

**Figure S8. Deoxyuridine in 200 bp DNA fragment reduces cGAS- and STING-dependent, but not RIG-I, POLR3A-, or MAVS-dependent innate immune responses.**

**(A-E)** MCF10A (parental), ΔcGAS, ΔSTING, RIG-I knockout in MCF10A (ΔRIG-I), MCF10A in which POLR3A was disrupted using siRNA for 48 h, and MAVS knockout in MCF10A (ΔMAVS) were transfected with DNA fragments (1 µg/mL). IFN-β mRNA level was quantitated at 16 h and normalized to parental veh (A- C, E) or to siNT veh (D). RIG-I knockout, disruption of POLR3A using siRNA, and MAVS knockout in MCF10A were validated by immunoblot. **(F)** MAVS protein was disrupted in MCF10A ΔcGAS using siRNA for 48 h before transfection with DNA fragments (1 µg/mL). IFN-β mRNA level was quantitated at 16 h and normalized to parental siNT veh. Data are presented as mean ± S.D. $**p < 0.01$, $***p < 0.001$, $****p < 0.0001$, ns = not significant, determined by one-way ANOVA with Sidak's multiple comparisons test. Data points represent biological triplicates.

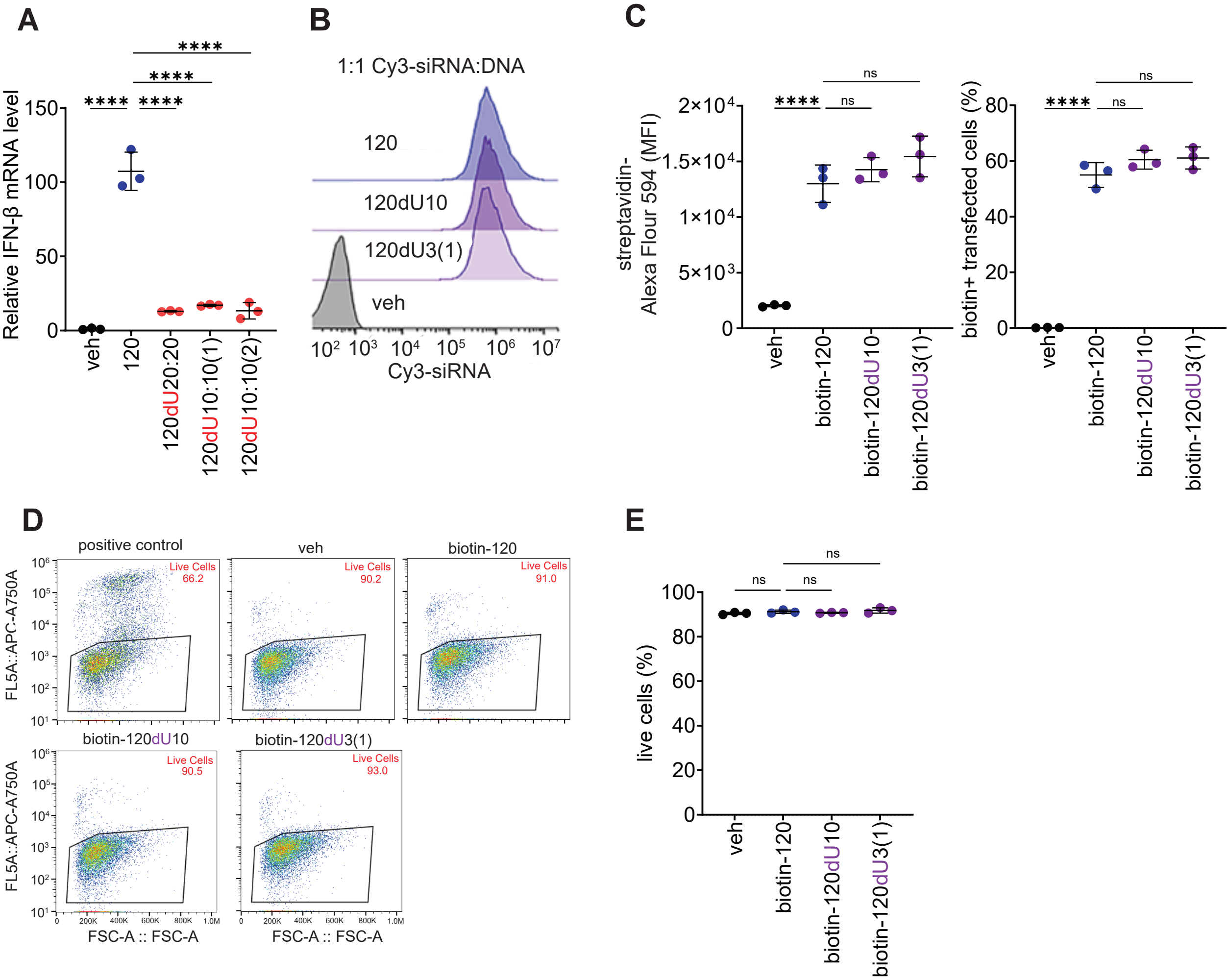


Pandya et al Figure S9

**Figure S9. Deoxyuridine in 120 bp DNA fragment does not affect transfection efficiency.**

**(A)** MCF10A were transfected with DNA fragments (1 μg/mL), and IFN-β mRNA level was quantitated at 16 h and normalized to veh. **(B)** Representative histograms of Cy3 MFI are shown for MCF10A co-transfected with the DNA fragments and Cy3-labeled siRNA at a 1:1 ratio for 16 h. **(C-E)** MCF10A were transfected with biotin-labeled DNA fragments (1 μg/mL) for 16 h. Biotin in cells (C) and cell viability (D, E) was quantitated by flow cytometry using streptavidin-Alexa Flour 594 or using eFluor780 cell viability dye, respectively. Raw MFI values (left panel) and the percentage (%) of biotin+ transfected cells (right panel), both relative to veh, are shown (C). Representative scatter plot shows the live cell population (D) and % of live cells (E) for each condition are shown. Data are presented as mean ± S.D. $****p < 0.0001$, ns = non-significant, determined by one-way ANOVA with Sidak's multiple comparisons test. Data points represent biological triplicates.

**A**

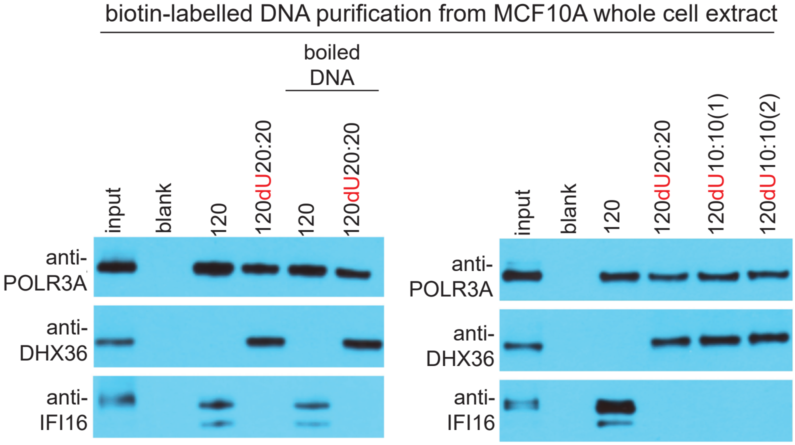


**B**

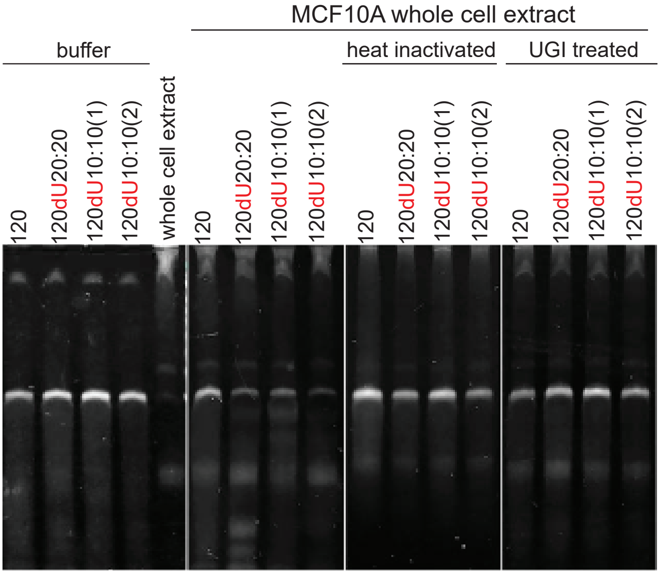


Pandya et al Figure S10

**Figure S10. UNG generates AP sies in biotin-120 DNA fragments in whole cell extracts.**

**(A)** 120 bp biotin-labeled DNA fragments were incubated with whole cell extract from MCF10A. DNA-protein complexes were affinity purified using streptavidin beads and immunoblotted. To generate single-stranded biotin-labeled DNA, DNA fragments were incubated at 95 °C for 5 min and immediately placed on ice. **(B)** Uncropped gel shown in Figure 2F.

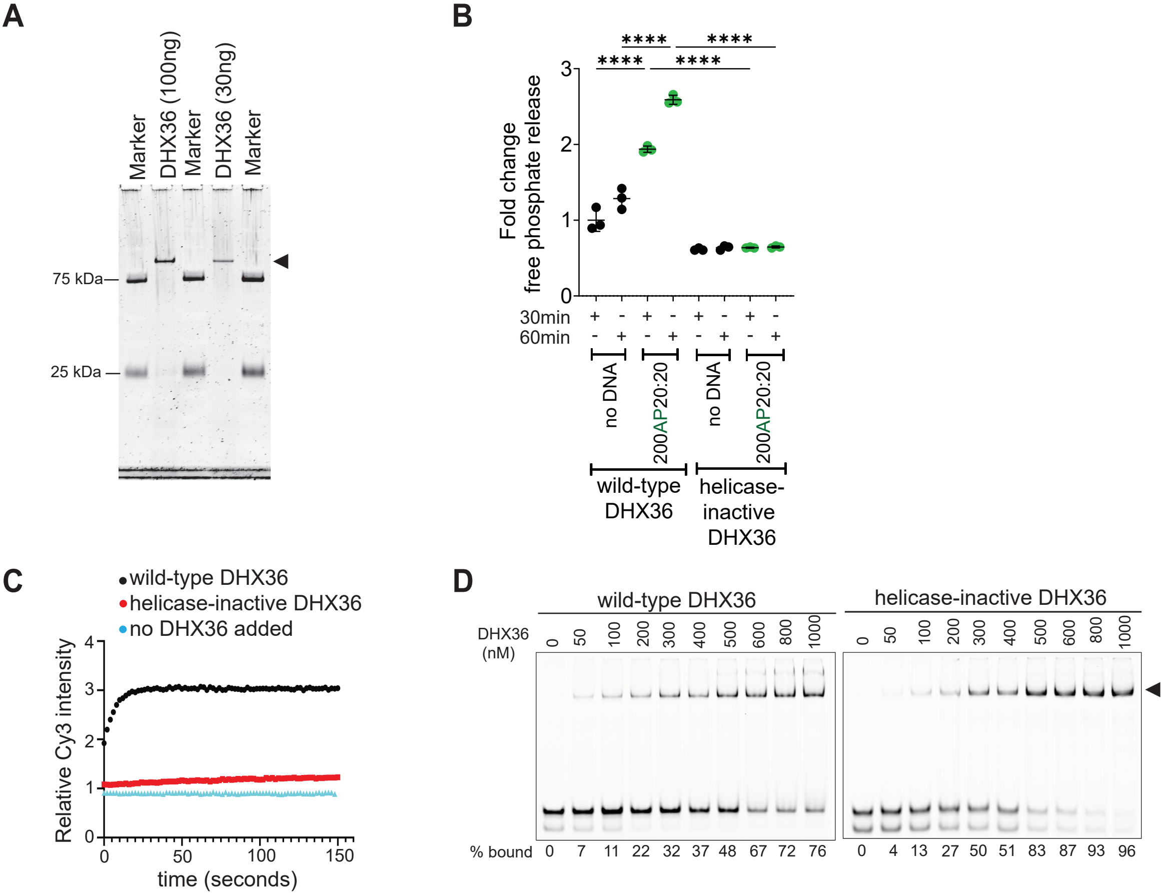


Pandya et al Figure S11

**Figure S11. Helicase-inactive DHX36 does not unwind 23AP2.**

**(A)** Recombinant DHX36 purified from *E. coli* was resolved through 4-12% SDS-PAGE and visualized using SYPRO Ruby (arrow). **(B)** DNA fragments were incubated with *E. coli* UNG to generate abasic (AP) site and then incubated with 20 nM recombinant wild-type or helicase-inactive DHX36 at 37 °C. Free phosphate release was quantitated and normalized to the mean of no-DNA 30 min condition. **(C)** DNA unwinding activity by wild-type and helicase-inactive DHX36 was assessed by measuring the increase of Cy3 fluorescence resulting from loss of FRET. **(D)** Cy-labeled DNA fragments (10 nM, Figure 3H) were incubated with wild-type or helicase-inactive DHX36 at room temperature for 30 min. Bound and unbound DNA was resolved through 10% native gels, and Cy5 was visualized. Band intensities were quantitated using ImageJ. Recombinant DHX36, purified from Expi293 cells, was used for panels B-D. Data are presented as mean ± S.D. $****p < 0.0001$, determined by one-way ANOVA with Sidak's multiple comparisons test. B is representative of 4 experimental repeats; D is representative of 3 experimental repeats.

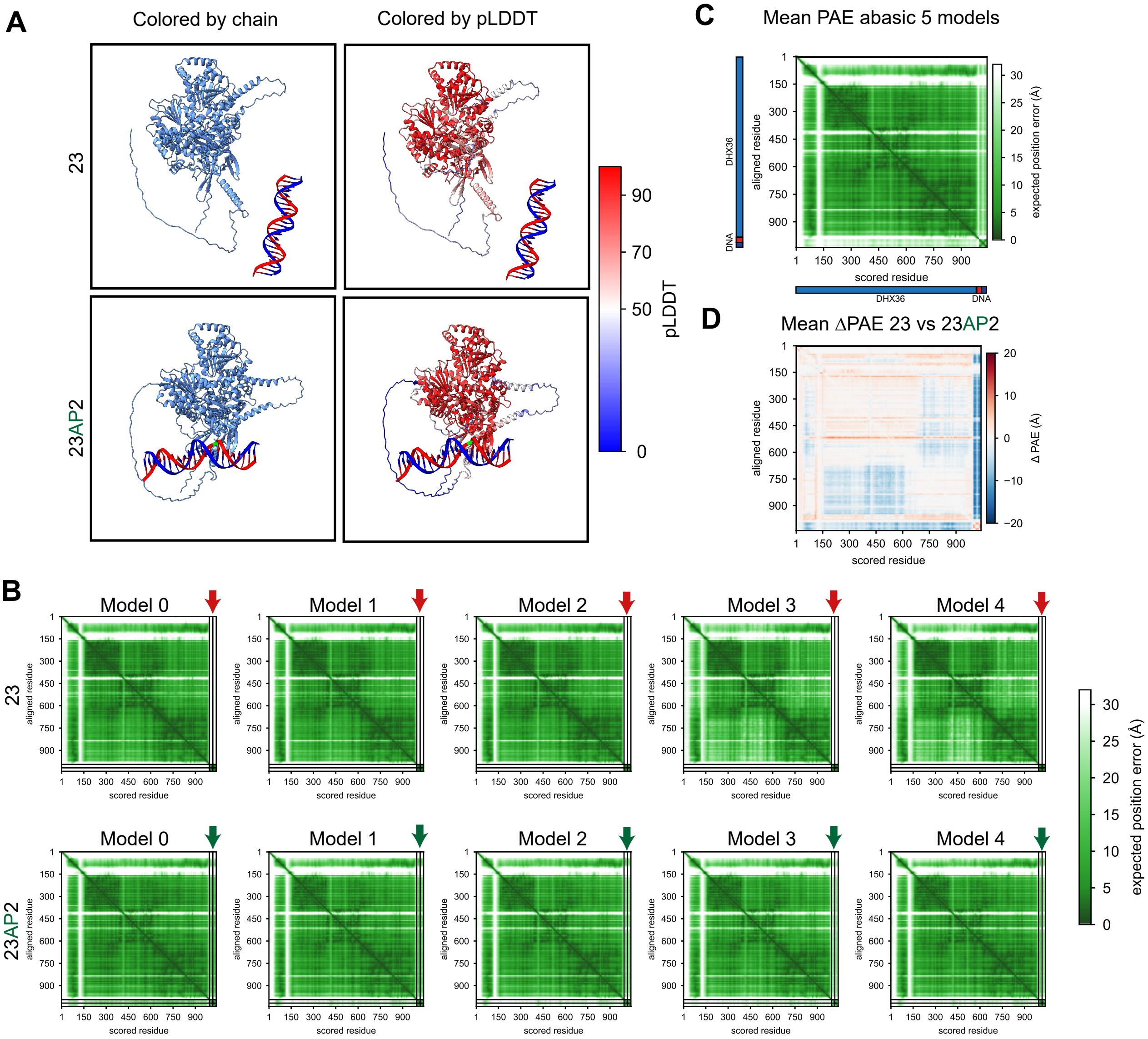


Pandya et al Figure S12

### Figure S12. Alphafold model of DHX36 bound to 23AP2.

**(A)** AlphaFold3 models of DHX36 with 23 bp homoduplex DNA (top) or DNA containing an abasic (23AP2) site (bottom) with the protein colored in light blue (left) or by pLDDT (right). The AP site containing strand is red, the complementary strand is blue, and the AP site is green. **(B)** Predicted Aligned Error (PAE) charts for 5 models of the homoduplex DNA (top) or 23AP2 (bottom). The arrow shows lack of predicted interaction (red arrow) or predicted interaction (green arrow) between DHX36 and the DNA substrate. **(C)** Mean of the PAE charts for the DHX36 with AP site DNA predictions. **(D)** Change in mean PAE between the homoduplex DNA predictions and the AP site containing predictions. Blue indicates a negative ΔPAE value suggesting an increased interaction for the AP site containing DNA.

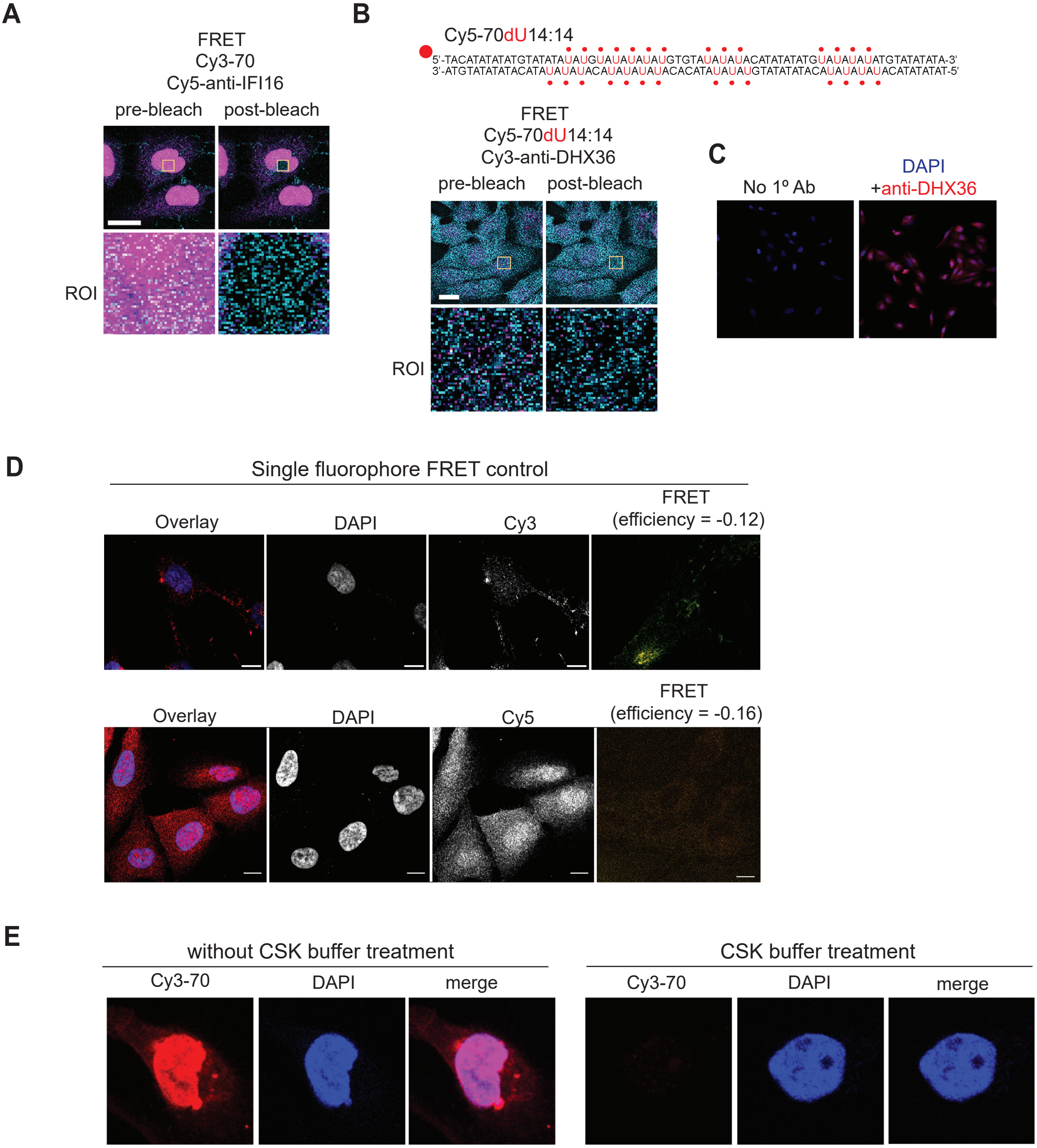


Pandya et al Figure S13

**Figure S13. DHX36 binds Cy3-70dU14:14 in cells.**

**(A, B)** Representative pre- and post-bleach images of the selected ROI for Figure 4A and 4B. **(C)** Representative immunofluorescence images without (No. 1° Ab) or with anti-DHX36 antibody show the specificity of the immunofluorescence signal. **(D)** Single fluorophore controls show no FRET. **(E)** MCF10A were transfected with Cy3-70. After 16 h, cells were fixed with or without prior cytoskeleton (CSK) buffer treatment. CSK buffer extracts Cy3-70 from cells.

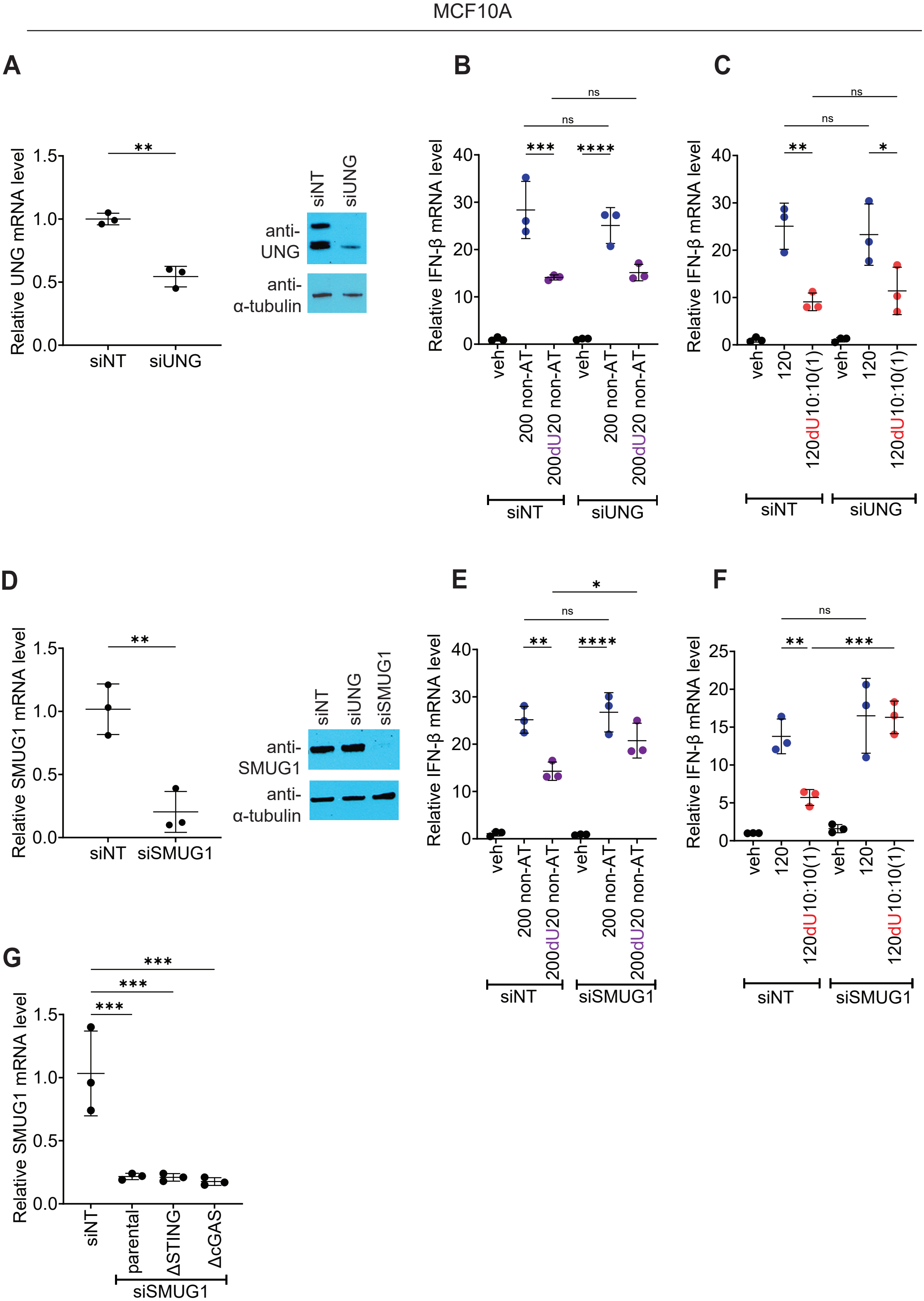


Pandya et al Figure S14

**Figure S14. IFN-β mRNA induction was increased by DNA fragments containing dU when SMUG1, but not UNG, was disrupted before transfection.**

**(A, D)** UNG or SMUG1 knockdown in MCF10A using siRNAs for 48 h was validated by RT-qPCR and immunoblotting. **(B, C, E, F)** UNG or SMUG1 were disrupted for 48 h before transfection with DNA fragments (1 µg/mL). IFN-β mRNA was quantitated at 16 h and normalized to siNT veh (**G**) SMUG1 knockdown in MCF10A (parental), MCF10A ΔSTING, and MCF10A ΔcGAS using siRNA for 48 h was validated by RT-qPCR. Data are presented as mean ± S.D. $*p < 0.05$, $**p < 0.01$, $***p < 0.001$, $****p < 0.0001$, ns = not significant, determined by Welch’s T-test (A, D); one-way ANOVA with Sidak's multiple comparisons test (B, C, E-G). Data points represent biological triplicates.

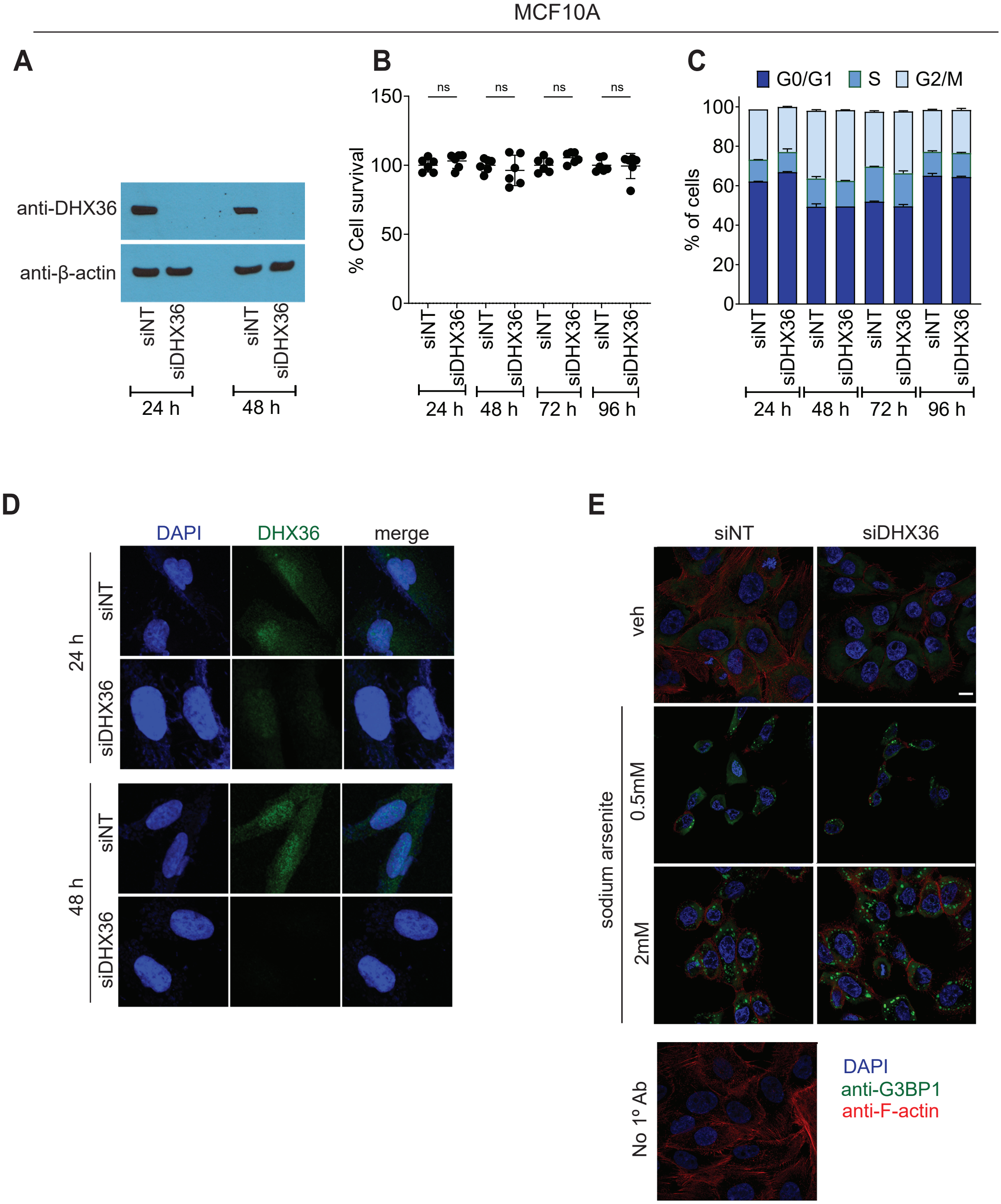


Pandya et al Figure S15

**Figure S15. DHX36 disruption in MCF10A cells does not induce cell death or cell cycle arrest.**

**(A-D)** DHX36 was disrupted in MCF10A using siRNA and validated by immunoblotting (A): cell viability was measured using the Cell-Titer Glo 2.0 reagent (B); cell cycle profile was measured by flow cytometry (percentage of cells in G0/G1, S and G2/M is shown) (C); and representative immunofluorescence images using anti-DHX36 antibody (D). Values were normalized to corresponding siNT at each time point (B, C). **(E)** To visualize stress granules, DHX36 was disrupted in MCF10A using siRNA for 48 h, and G3BP1 was detected by immunofluorescence. Cells were treated with sodium arsenite for 1 h at 37 °C as a positive control. Data are presented as mean ± S.D. ns = not significant, determined by two-sided *t*-test. B is six biological repeats, and 2 experimental repeats. C is biological duplicates.

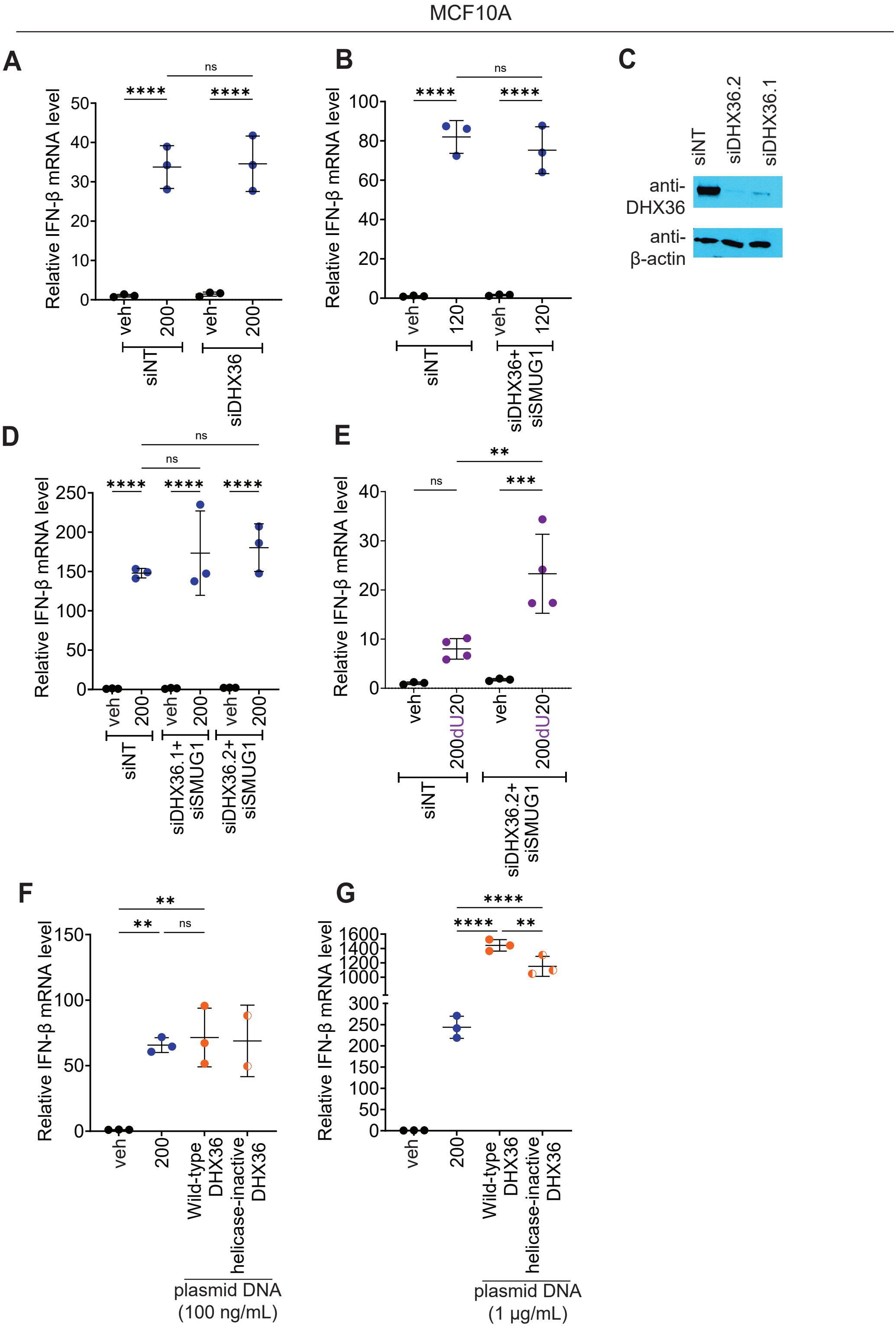


Pandya et al Figure S16

**Figure S16. Transfection of plasmids expressing DHX36 induces IFN-β mRNA level.**

**(A-E)** DHX36 (A, C) or DHX36 and SMUG1 (B, D, E) were disrupted using siRNAs in MCF10A for 48 h before transfection with DNA fragments (1 μg/mL). IFN-β mRNA level was quantitated at 16 h and normalized to siNT veh (A, B, D, E). Disruption of DHX36 was validated by immunoblot (C). **(F)** MCF10A were transfected with DNA fragment (1 μg/mL) or wild-type and helicase-inactive DHX36 plasmid DNA at 100 ng/mL, and IFN-β mRNA level was quantitated at 16 h and normalized to veh. **(G)** MCF10A were transfected with DNA fragment (1 μg/mL) or wild-type and helicase-inactive DHX36 plasmid expressing DHX36 at 1 μg/mL, and IFN-β mRNA level was quantitated at 16 h and normalized to veh (y-axis is broken). Plasmid DNA increases IFN-β mRNA level. Data are presented as mean ± S.D. $**p < 0.01$, $****p < 0.0001$, ns = not significant, determined by one-way ANOVA with Sidak's multiple comparisons test. Data points represent biological duplicates, triplicates or quadruplets. E is representative of 2 experimental repeats.

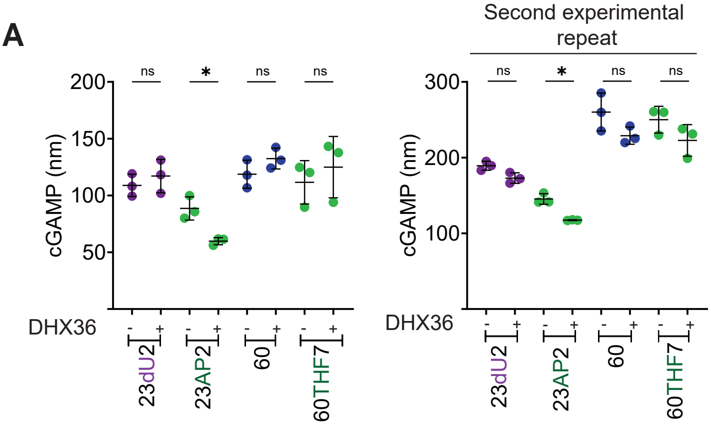


Pandya et al Figure S17

### Figure S17. *In vitro* cGAS activity assay.

**(A)** 60 nM DNA fragments were incubated with 30 nM recombinant human cGAS protein in the presence or in the absence of DHX36 (100 nM). cGAMP was quantitated using THP1-Lucia ISG reporter cells. Absolute cGAMP expression is represented in the graph. Data points represent biological triplicates. Two independent experimental repeats are shown. Data are presented as mean ± S.D. $*p < 0.05$ , ns = not significant, determined by one-way ANOVA with uncorrected Fisher’s LSD test.

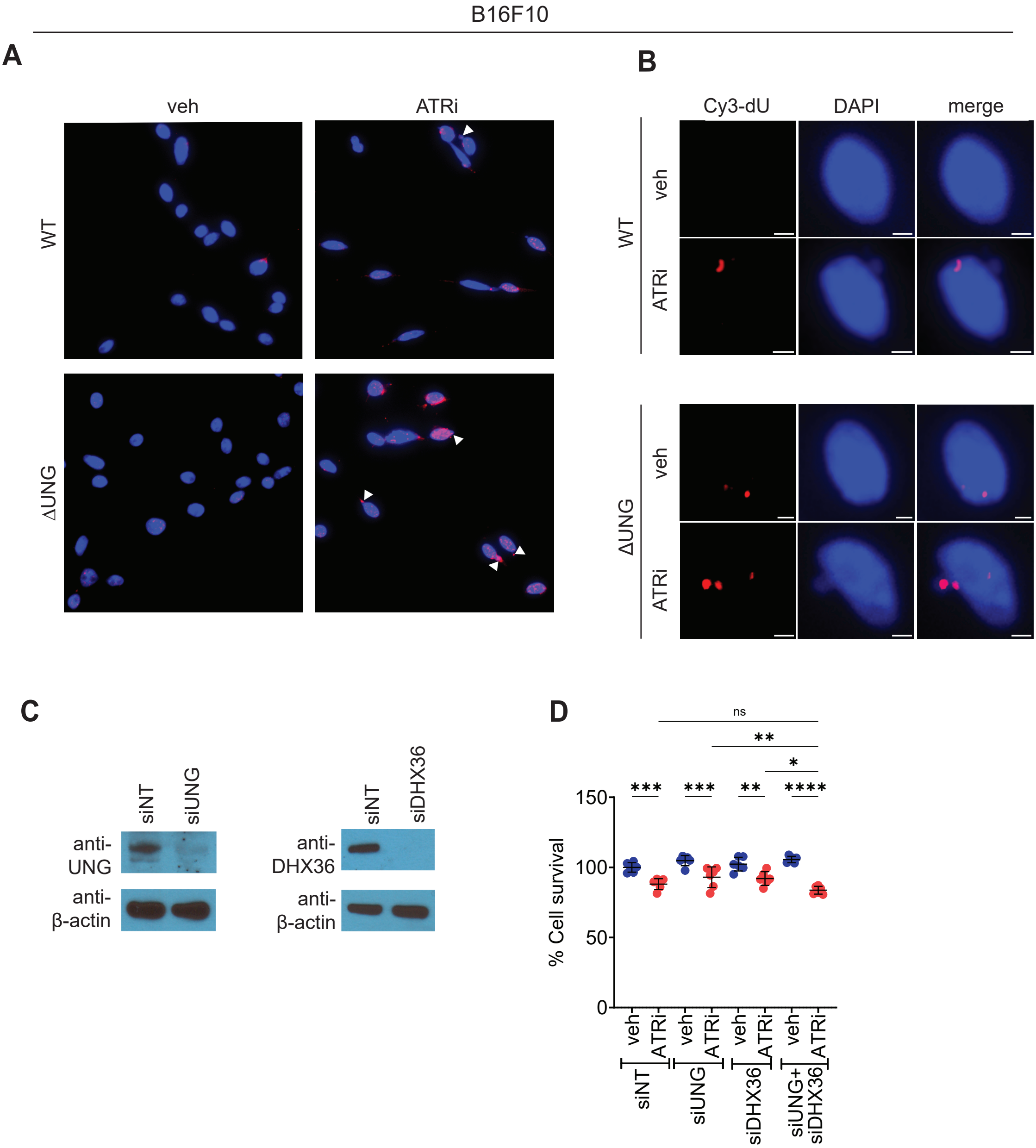


Pandya et al Figure S18

**Figure S18. DHX36 and/or UNG disruption does not affect ATRi-induced cell death in B16F10.**

(**A, B**) B16F10 wild-type (WT) and B16F10 UNG knockout (ΔUNG) were treated with ATR inhibitor AZD6738 (ATRi) for 24 h, followed by an *in vitro* base excision repair (BER) reaction with Cy3-dU. Representative fluorescence images, large field (A) and single cell (B), are shown. Cy3 positive dU+ micronuclei are marked with white arrows (A). (**C, D**) UNG and/or DHX36 were disrupted in B16F10 cells for 48 h using siRNAs, followed by 5 µM ATRi for an additional 48 h. UNG and DHX36 disruption with siRNA were validated by immunoblotting (C); cell viability was measured using the Cell-titer glo 2.0 reagent (D). Values were normalized to siNT veh (D). Data are presented as mean ± S.D. $*p < 0.05$, $**p < 0.01$, $***p < 0.001$, $****p < 0.0001$, ns = not significant, determined by one-way ANOVA with Sidak's multiple comparisons test. D is 6 biological repeats, and two experimental repeats.

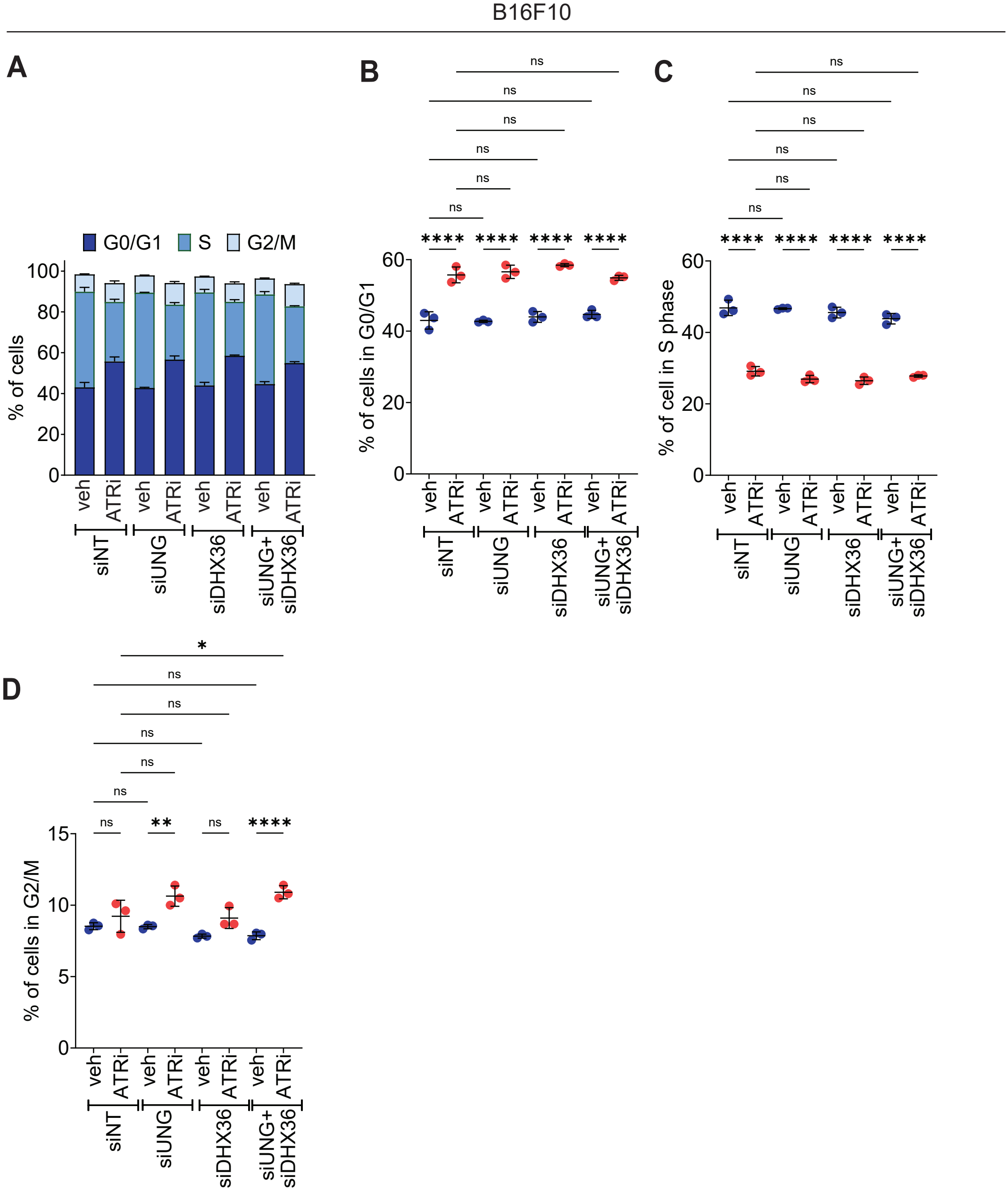


Pandya et al Figure S19

**Figure S19. DHX36 and/or UNG disruption does not cause ATRi-induced cell cycle arrest in B16F10.**

(**A-D**) UNG and/or DHX36 were disrupted in B16F10 for 48 h using siRNAs, followed by 5 µM ATRi for an additional 48 h. The cell cycle profile was determined by flow cytometry. Percentage (%) of cells in each cell cycle phase (A) or individual quantification of % of cells in G0/G1, S and G2/M phases (B-D) is shown. Data are presented as mean ± S.D. *$p < 0.05$, **$p < 0.01$, ***$p < 0.001$, ****$p < 0.0001$, ns = not significant, determined by one-way ANOVA with Sidak's multiple comparisons test. Data points represent biological triplicates.

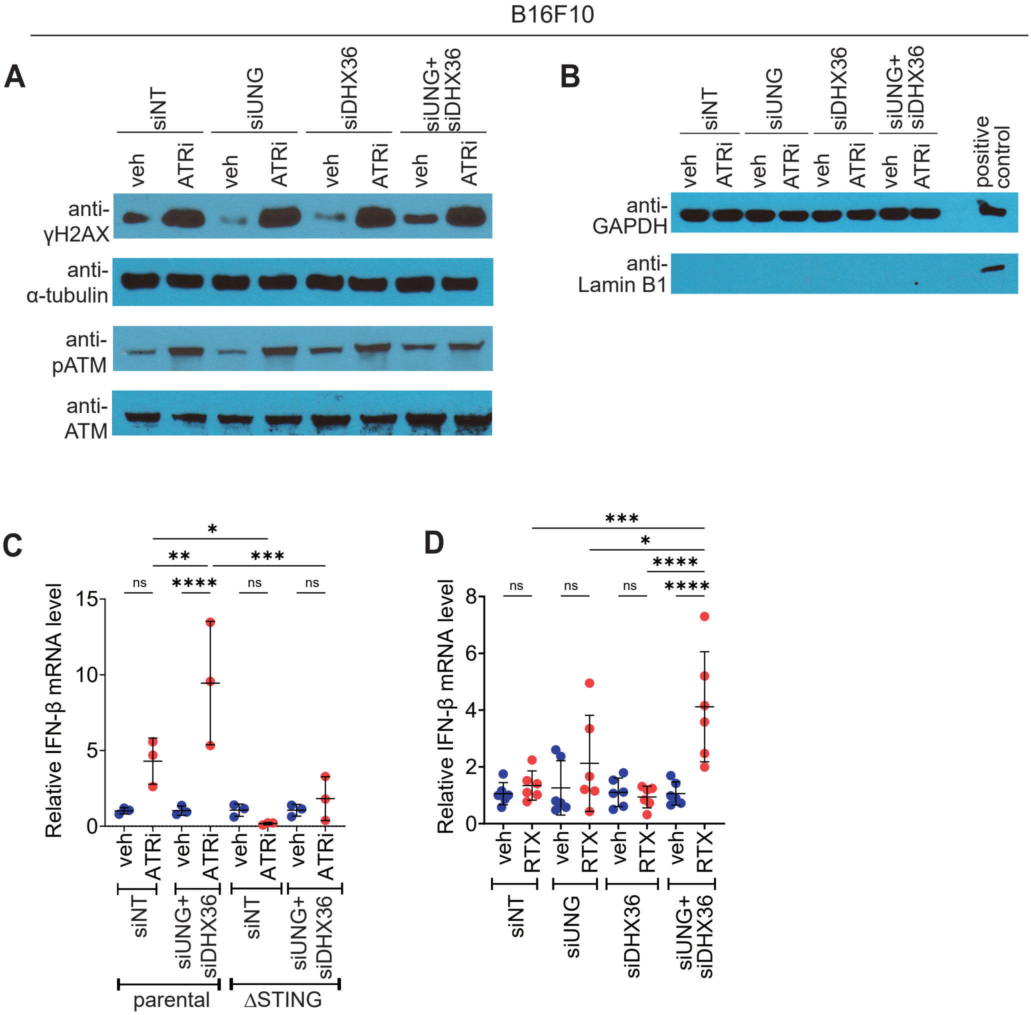


Pandya et al Figure S20

**Figure S20. IFN-β mRNA induced by ATRi in B16F10 cells in which UNG and DHX36 were disrupted is STING-dependent.**

**(A)** UNG and/or DHX36 were disrupted in B16F10 for 48 h using siRNAs, followed by 5 μM ATRi for an additional 48 h. Whole cell extracts were immunoblotted (A). **(B)** The purity of the cytosolic fraction used in Figure 5H was validated by immunoblotting. **(C)** UNG and DHX36 were disrupted in B16F10 (parental) or B16F10 STING knockout (ΔSTING) for 48 h, followed by 5 μM ATRi treatment for an additional 48 h. The supplement is the complete dataset of Figure 5F (right). **(D)** UNG and/or DHX36 were disrupted in B16F10 for 48 h using siRNAs, followed by 10 nM raltitrexed (RTX) for an additional 48 h. IFN-β mRNA level was quantitated and normalized to the veh of each siRNA (C, D). Data are presented as mean ± S.D. *$p < 0.05$, **$p < 0.01$, ***$p < 0.001$, ****$p < 0.0001$, ns = not significant, determined by one-way ANOVA with Sidak's multiple comparisons test. Data points represent biological triplicates. D, 3 experimental repeats, each with 3 biological replicates.

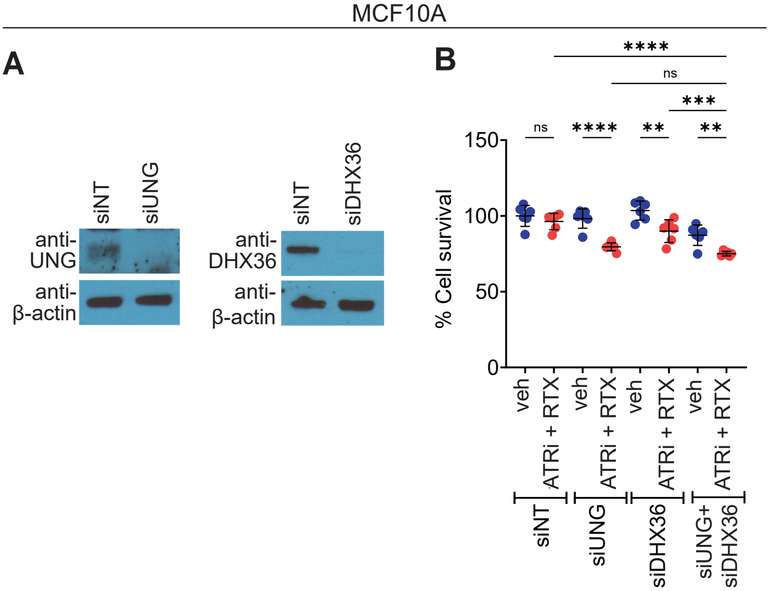


Pandya et al Figure S21

**Figure S21. DHX36 and/or UNG disruption does not affect ATRi and RTX-induced cell death in MCF10A compared to ATRi or RTX alone.**

**(A, B)** UNG and DHX36 were disrupted in MCF10A for 48 h using siRNAs, followed by 1 μM ATRi + 10 nM RTX for an additional 48 h. UNG and DHX36 disruption with siRNA in MCF10A were validated by immunoblotting (A). Cell viability was measured using the Cell-titer glo 2.0 reagent (B). Values were normalized to siNT veh. Data are presented as mean ± S.D. *$p < 0.05$, **$p < 0.01$, ***$p < 0.001$, ****$p < 0.0001$, ns = not significant, determined by one-way ANOVA with Sidak's multiple comparisons test. B is 6 biological repeats, and 2 experimental repeats.

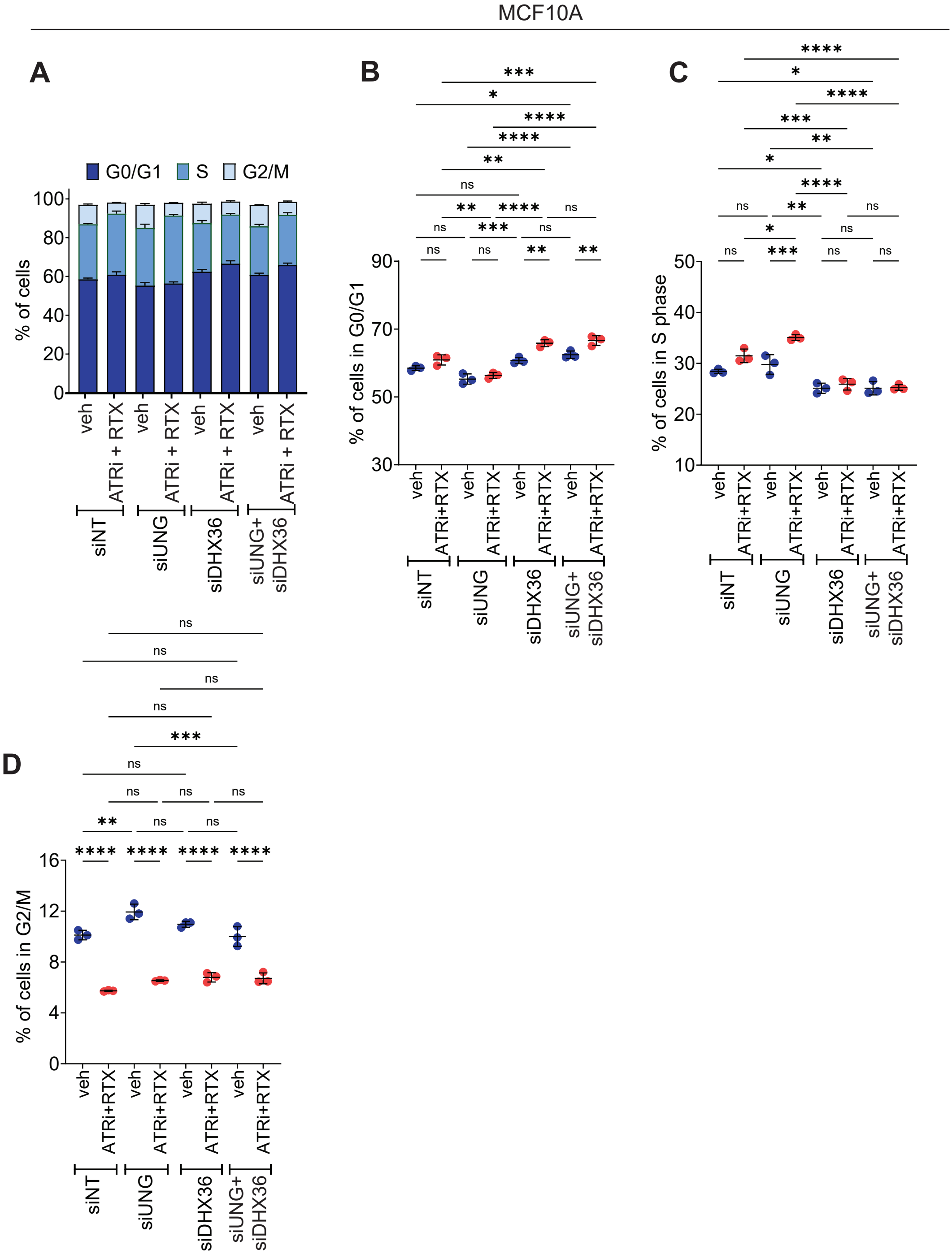


Pandya et al Figure S22

**Figure S22. DHX36 and/or UNG disruption does not cause ATRi and RTX-induced cell cycle arrest in MCF10A.**

(**A-D**) UNG and/or DHX36 were disrupted in MCF10A for 48 h using siRNAs, followed by 1 µM ATRi + 10 nM RTX for an additional 48 h. The cell cycle profile was determined by flow cytometry. Percentage (%) of cells in each cell cycle phase (A) or individual quantification of % of cells in G0/G1, S and G2/M phases (B-D) is shown. Data are presented as mean ± S.D. $*p < 0.05$, $**p < 0.01$, $***p < 0.001$, $***p < 0.0001$, ns = not significant, determined by one-way ANOVA with Sidak's multiple comparisons test. Data points represent biological triplicates.

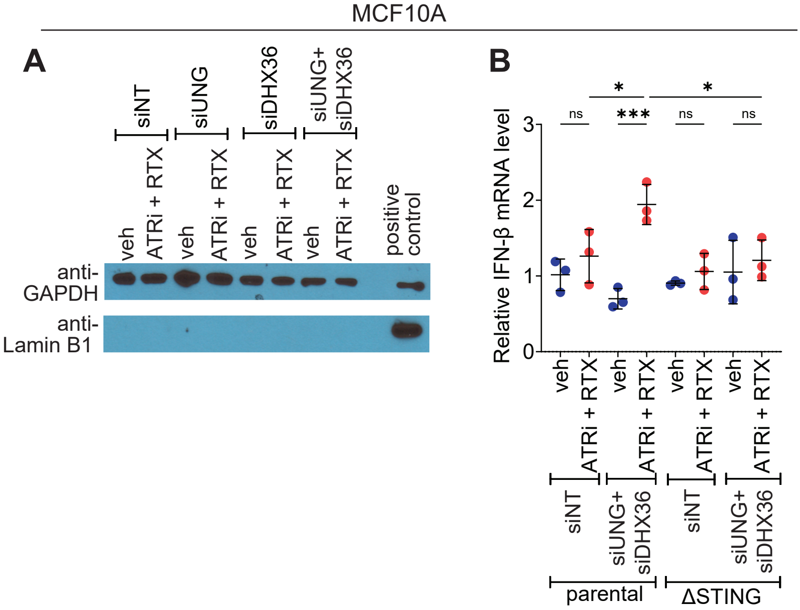


Pandya et al Figure S23

**Figure S23. IFN-β mRNA induced by ATRi and RTX in MCF10A cells in which UNG and DHX36 were disrupted is STING-dependent.**

**(A)** UNG and/or DHX36 were disrupted in MCF10A for 48 h using siRNAs, followed by 1 μM ATRi + 10 nM RTX for an additional 48 h. Purity of the cytosolic fraction used in Figure 5K was validated by immunoblotting. **(B)** UNG and DHX36 were disrupted in MCF10A (parental) and ΔSTING for 48 h using siRNAs, followed by 1 μM ATRi + 10 nM raltitrexed (RTX) for an additional 48 h. IFN-β m-RNA level was quantitated and normalized relative to each group veh. The supplement is the complete dataset of Figure 5I (right). Data are presented as mean ± S.D. $*p < 0.05$, $***p < 0.001$, ns = not significant, determined by one-way ANOVA with Sidak's multiple comparisons test. Data points represent biological triplicates.

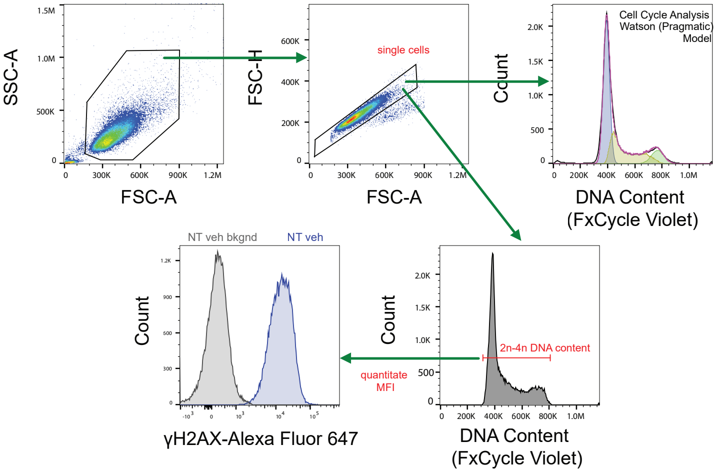


Pandya et al Figure S24

**Figure S24. Flow cytometry gating strategy for cell cycle and γH2AX analysis.**

Following scatter gating (FSC-A vs. SSC-A) and doublet exclusions (FSC-A vs. FSC-H), cell cycle analysis was performed using the Watson (Pragmatic) model to determine the percentages of cells in G1, S, and G2/M phases. Single cells with 2n to 4n DNA content were gated (cells with >2n or >4n DNA content excluded) and the γH2AX MFI for experimental samples, as well as the MFI of background (bkgnd) controls (secondary antibody only) for each siRNA and treatment condition, were quantitated. Background-corrected MFI (sample MFI – bkgnd MFI) were reported.
